# Human X-inactivation mosaicism reveals the cell-autonomous effects of X-linked mutations

**DOI:** 10.64898/2026.12.11.773066

**Authors:** Steven C. Burger, Giulio Genovese, Melissa Goldman, James Nemesh, Nolan Kamitaki, Sabina Berretta, Steven A. McCarroll

## Abstract

In human females, every cell inactivates one of its X chromosomes (X1 or X2). We developed a way to recognize each cell’s X-inactivation choice from snRNA-seq data, then analyzed the neocortex of 75 brain donors. X-inactivation proportions varied widely across females and by cell type, in patterns that reflected developmental lineages. Gene-expression differences between X1-active and X2-active cells – which were negligible in most females – were profound in Rett syndrome (caused by X-linked *MECP2* mutations) and *CDKL5* Deficiency Disorder (CDD, caused by X-linked *CDKL5* mutations). Though CDD and Rett have similar clinical symptoms, the cell-autonomous effects of *MECP2* and *CDKL5* mutations were uncorrelated, suggesting their pathological effects converge downstream. We also used this approach to discover females with unusually high levels of X-inactivation-associated gene-expression mosaicism, finding two among 38 females with schizophrenia. Such analyses could reveal cell-autonomous effects of X-linked mutations in any tissue, eutherian mammal, or clinical sample.

## Introduction

Organs and tissues in chromosomal (XX) females are mosaics in which each cell has inactivated one or the other X chromosome (X1 or X2) ^1–3^, a process evolved by therian mammals to express X-linked gene products at similar levels in XX and XY (genetically male) members of a species.

As a result of X-inactivation, females have tissues that are epigenetically mosaic and express different sets of alleles (haplotypes) of the X-chromosome genes ^4–6^. In species with functionally significant genetic variation on the X chromosome, this epigenetic mosaicism can also generate functional mosaicism ^6–8^, perhaps sufficient to affect (in a cell-autonomous manner) expression of genes on other chromosomes.

In laboratory mice, genes encoding fluorescent proteins have been integrated into the murine X chromosome to reveal animals’ X-inactivation choices at single-cell resolution (Wu et al., 2014). However, science has lacked equivalently powerful ways to analyze X-inactivation mosaicism and its biological effects in humans and other mammals.

Active-X proportions vary among tissues from the same individual, suggesting that active-X proportions may also vary among cell types in the same person ^2,6,7,9–11^, though this has been challenging to characterize in a systematic way. Active-X proportions also vary among individuals. X-inactivation “skewing” – having a larger number of cells expressing one X-chromosome than the other – can modulate the clinical severity of X-linked mutations in females, though skewing has been challenging to measure directly in most human tissues or in a cell-type-specific manner ^12–16^.

X-linked mutations cause many Mendelian brain disorders that differentially affect males and females ^17,18^. Though the genetic causes of X-linked disorders are known, their biological mechanisms – including which cell types exhibit cell-autonomous effects, how these mutations alter the biology of those cells, and the factors influencing their expressivity and penetrance – are not yet fully understood.

In the brain, Rett syndrome and *CDKL5* deficiency disorder exemplify these kinds of challenges. Pathogenic mutations in the X-linked *MECP2* gene cause Rett syndrome, a severe neurodevelopmental disorder that affects 1 in 10,000 females by age 12 (in hemizygous males, severe Rett-associated *MECP2* mutations can cause neonatal encephalopathy and early mortality) ^17,19,20^. In Rett, affected female newborns appear to develop normally for 6 - 12 months before developing characteristic symptoms which can include loss of acquired language and motor skills (regression), cognitive impairment, autistic features, seizures, sleep disturbances, and repetitive hand movements ^21^. The severity of the resulting symptoms varies widely across affected females for reasons that have been challenging to disentangle – including diverse *MECP2* mutations and the possibility that they affect MECP2 function in different ways; variation in affected females’ X-inactivation proportions; and genetic background. This complexity has made it challenging to compare the impact of different *MECP2* alleles across patients ^13,20,22–27^.

*CDKL5* deficiency disorder (CDD) – caused by pathogenic mutations in the X-linked *CDKL5* gene – shares a clinical and historical association with Rett syndrome ^21,28^. Like Rett syndrome, CDD (affecting 1 in 40,000 - 60,000 live births) is diagnosed more frequently in females (approximately 80% of cases) ^28,29^. *MECP2* and *CDKL5* mutations cause many of the same symptoms, including: seizures; cognitive, language and motor impairments; sleep disturbances; autistic features; abnormal muscle tone; and repetitive hand movements. Rett and CDD also share neuropathological features including microcephaly and decreased dendritic arborization and spine density ^21,28,30–32^. Because of these shared features, CDD was long described as a variant form of Rett syndrome distinguished mainly by earlier seizure onset ^21,33,34^. The discovery that *CDKL5* mutations underlie this “atypical” Rett syndrome has made it possible to distinguish CDD and Rett syndrome genetically ^18,35–39^, but their biological relationship is unclear. Many studies have explored potential functional convergences between MECP2 and CDKL5 within cells, including proposed physical and regulatory interactions between MECP2 and CDKL5.

More generally, in human brain disorders and other human diseases, while genome sequencing has made it straightforward to identify mutations, it has been far more challenging to recognize the cell-autonomous effects of disease-causing mutations and to identify where distinct genetic effects converge biologically. Comparison of gene expression between affected and unaffected individuals does not distinguish the cell-autonomous biological effects of a mutation – those closest to its cellular mechanism – from the far-larger number of effects that ensue downstream via perturbations of development, neuronal circuit physiology, seizures, altered health and activity, and changed life circumstances.

Here we describe a general approach for addressing these and many other questions related to X-linked disorders, X-linked genetic effects, and X-inactivation mosaicism more generally, by using single-cell/single-nucleus RNA-seq data and the natural DNA sequence variation that exists between a female’s two X chromosomes to recognize the X-inactivation choices of each cell.

## Results

### Inferring X-inactivation outcomes at single-cell resolution

We first developed a computational approach for using single-cell or single-nucleus RNA-seq (sc/snRNA-seq) data to simultaneously infer (i) the arrangement of X-linked alleles as chromosomal haplotypes (X1 and X2), and (ii) the X-inactivation choices of the individual cells (X1 or X2). Our approach – which we call X Inference by Phased Haplotype Expression in sc/snRNA-seq (XIPHER) – enables analysis of any tissue from any female of any genetically diverse eutherian mammalian species, including humans. XIPHER is publicly available as open-source software (see Data and Code Availability).

The first step is to identify heterozygous single nucleotide polymorphisms (SNPs) along the donor’s X chromosome (**Figure 1A**). Whole-genome sequencing (WGS) data (when available) reveals almost all such sites, but sc/snRNA-seq data itself is sufficient for XIPHER analysis since it contains the informative transcribed heterozygous SNPs (**Figure S1 and S2**).

**Figure 1.**
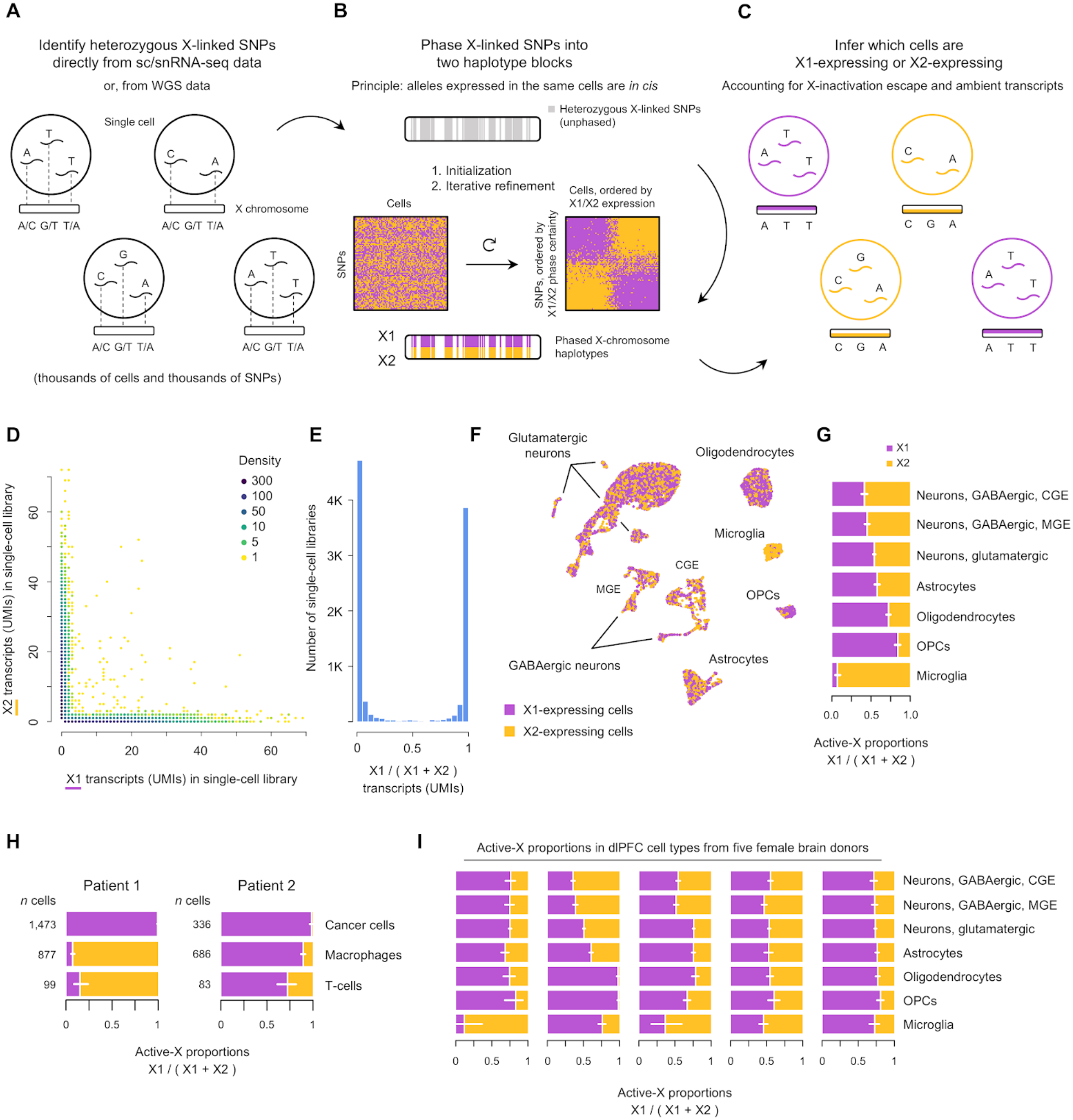
Development and evaluation of a method for inferring the active X chromosome in single-cell RNA-seq data from female donors. **(A to C)** Approach for single-cell resolution inference of the active-X chromosome using sc/snRNA-seq data from XX (genetically female) individuals (X inference by phased haplotype expression in sc/snRNA-seq; XIPHER). **(D to G)** Inference of the active-X chromosome in individual nuclei extracted from the dorsolateral prefrontal cortex (dlPFC; BA46) of one (76-year-old) female brain donor (snRNA-seq + XIPHER). The same data is used in panels **D** to **G**. **(D)** The number of transcripts (UMIs) assigned to the X1- or X2-haplotype in individual single-cell libraries (generated from 13,168 nuclei) shown as a 2D density plot. Color represents the number (density) of single-cell libraries represented by each point. **(E)** The same data as in **D**, represented as a frequency histogram of X1 / (X1 + X2) assigned transcripts (UMIs) in individual single-cell libraries. **(F and G)** Single-cell and cell-type resolution X1/X2 assignments. **(F)** Uniform manifold approximation and projection (UMAP) representation of individual cells (points) in two dimensions based on their global gene-expression similarities. Cells are colored by X1/X2 assignment (92% of cells; absolute log_10_ likelihood ratio ≥2) and clusters are labeled by their cell-type annotations. **(G)** Barplots summarizing the estimated active-X proportions by cell type. Error bars report the binomial 95% confidence interval of the X1/X2 proportion estimates based on the number of nuclei sampled for each cell type (error bars in **H** and **I** were generated in the same way). **(H)** Evaluation of XIPHER-based active-X inference using glioblastoma-derived scRNA-seq datasets from two female patients. Based on the active-X inference among cancer cells in these two datasets (expected, in each donor, to all express the same X chromosome) we estimate XIPHER’s X1/X2 assignment error rates to be 0.5% and 1% in the two patients, respectively. For consistency in these two bar plots, X1 is defined as the X chromosome expressed in cancer cells in both patients. **(I)** Estimated active-X proportions by cell type in dlPFC (BA46) from five additional female donors (as described in **G**). *Abbreviations*: single nucleotide polymorphism (SNP); single-cell or single-nucleus RNA-seq (sc/snRNA-seq); whole-genome sequencing (WGS); unique molecular identifier (UMI); caudal ganglionic eminence (CGE); medial ganglionic eminence (MGE); oligodendrocyte progenitor cell (OPC); dorsolateral prefrontal cortex (dlPFC)

The next step is to assemble the alleles of these SNPs into two X-chromosome haplotypes (X1 and X2) (**Figure 1B**). Here we use a simple but powerful principle: due to X-inactivation, alleles from the same X-chromosome will be detected in the same individual cells more frequently than alleles from different X-chromosomes ^1,4,10^. Because individual alleles are sparsely observed in sc/snRNA-seq data, XIPHER integrates information across many X-linked SNPs and cells at once by jointly estimating variant phase and each cell’s X-inactivation state. XIPHER first identifies the dominant global partition of variants and cells by singular value decomposition ^40,41^ and then refines this solution by deterministic annealing ^42,43^, ultimately phasing hundreds to thousands of transcribed heterozygous SNPs into two X-chromosome haplotypes (see Methods).

We compared the chromosomal phase inferred by XIPHER to two gold-standard approaches. The first was a genomic-DNA-sequencing-based method for chromosomal phasing. The second was the easy-to-recognize chromosomal phase produced in F1 mice from crossing mice of two divergent inbred strains. In both settings, analysis revealed high concordance (>99.5%) with the haplotypes assembled by XIPHER (**Figure S1**).

Having assembled two chromosome-scale haplotypes, which we designate X1 and X2 (because parent of origin of the two X chromosomes is often unknown), it is then straightforward to determine which cells are expressing transcripts with X1 alleles, and which are expressing transcripts with X2 alleles, as individual cells tend to express just one or the other set (**Figure 1, C to E**). XIPHER first excludes variants whose allele counts are poorly concordant with the inferred haplotype structure, addressing multiple sources of imprecision, including biological sources (genes that partially escape X-inactivation) ^10^ and technical sources (ambient RNA transcripts that can contaminate single-cell expression profiles) ^44^. For each cell, XIPHER sums informative transcripts with X1 alleles or X2 alleles and uses a beta-binomial model to compare the X1/X2 haplotype assignments. Cells with an absolute log_10_ likelihood ratio ≥2 are assigned to the better-supported haplotype.

We first illustrate XIPHER with an analysis of X-inactivation mosaicism in the dorsolateral prefrontal cortex (dlPFC, Brodmann area 46) of a female human brain donor (**Figure 1, D to G**). We used snRNA-seq data from 13,168 nuclei to identify and phase 11,033 heterozygous SNPs into haplotypes (X1 and X2). Individual nuclei generally contained RNA transcripts from either her X1 or X2 haplotypes but not both (**Figure 1, D and E**), allowing 92% of cells to be assigned an X-inactivation outcome with high confidence (absolute log_10_ likelihood ratio ≥2). In a 50 mg subdissection of dlPFC containing all neocortical layers (from the pial surface through layer VI), we observed both X-inactivation outcomes (X1 and X2) for each of seven major cell types. The various dlPFC cell types exhibited diverse X-inactivation proportions in this tissue, with microglia a clear outlier (**Figure 1, F and G**).

To further evaluate XIPHER, we also analyzed scRNA-seq data from two female glioblastoma patients ^45^ (**Figure 1H** and **Figure S3**). Single-cell cancer datasets enable a strong test of XIPHER: because cancer arises clonally from a single cell, and X-inactivation choices are maintained through cell divisions, the numerous cancerous cells should be found to be expressing the same X-chromosome haplotype, while non-cancerous cells should include cells with either X-inactivation outcome. We found that this was indeed the case for both patients’ glioblastomas (**Figure 1H** and **Figure S3**).

In general, X-inactivation proportions varied greatly across individuals, and also across cell types within each individual (**Figure 1I**). We next sought to understand – by analyzing tissue from many more brain donors – how X-inactivation skew relates to the developmental histories of the various neocortical cell types.

### X-inactivation relationships among neocortical cell types reflect developmental histories

X-inactivation commitment occurs early in development and, once made, is maintained in all subsequent daughter cells ^4,7,46^. Commitment occurs well before embryonic cells differentiate into tissues; bottlenecks in the development of any particular lineage, organ or cell type might affect the initial fractions of X1-active and X2-active cells; less commonly, such fractions could in principle be further affected by differential responses to migration, proliferation or survival cues.

We hypothesized that cell types with shared developmental histories would tend to have more-similar active-X proportions (to each other) when measured in many individuals. Quantifying X-inactivation outcomes in dlPFC (BA46) cell types in 68 females ^47^ made it possible to begin delineating these relationships. Substantial variation in X-inactivation proportions within and among individual donors was apparent, providing ample information to inform analyses (**Figure 2A** and **Figure S4**).

**Figure 2.**
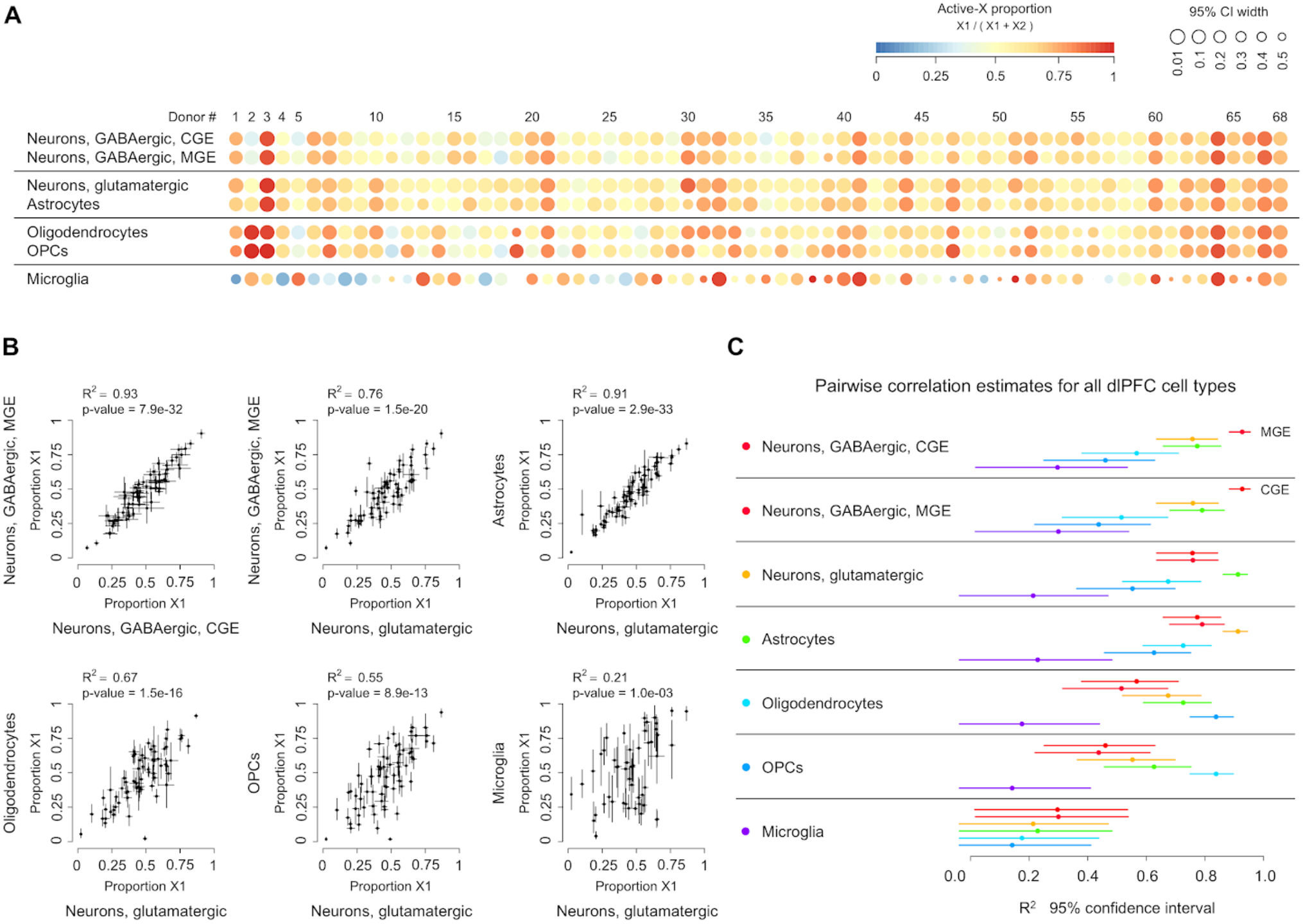
Active-X proportion distributions and correlations for seven major dlPFC cell types in 68 donors. **(A)** Active-X proportions for each dlPFC (BA46) cell type from 68 female brain donors. Each row corresponds to a specific dlPFC cell type; each column corresponds to a single donor. Colors represent the estimated active-X proportion – X1 / (X1 + X2) – for each donor/cell-type combination. X1 is defined, in this panel, as the more frequently expressed X chromosome in each donor; thus, blue points indicate X-inactivation skewing of a cell type away from the predominantly expressed X chromosome in that donor’s dlPFC. The first three donors are described in more detail later in the study; the remaining donors are sorted by decreasing variance of their dlPFC cell-type active-X proportions. The size of each point reflects the width of the 95% confidence interval for the estimated active-X proportion, with larger points indicating narrower intervals (generally reflecting more nuclei sampled). The underlying active-X proportions and confidence intervals for each donor/cell-type combination are expanded in **Figure S4**. **(B)** Relationships between the active-X proportions of different dlPFC cell types across 68 donors. Each point in each scatter plot represents a single donor. The x- and y-axes represent the proportions of cells, from two selected cell types, expressing X1. Error bars indicate the 95% confidence intervals of the active-X proportion estimates based on sampling depth. Note that, unlike in **A**, X1/X2 labeling across donors is arbitrary but still consistent across cell types within a given donor. The reported R^2^ value has been mathematically adjusted for each comparison to account for the expected noise/bias associated with variable sampling depths (see **Figure S6** and Methods). **Figure S7** contains a complete set of pairwise cell-type comparisons (of which just six illustrative examples are shown here). **(C)** Active-X proportion correlation estimates and 95% confidence intervals for all pairwise dlPFC cell-type comparisons. Using the same approach described in **B**, corrected R^2^ estimates for all pairwise dlPFC cell-type comparisons are shown as points. To estimate uncertainty in the population-level correlations (from a sample of 68 individuals), we used bootstrap resampling of donors, recalculating the cell-sampling-corrected R^2^ in each iteration to generate 95% confidence intervals (error bars; see Methods). The cell-type ordering (and colors) within each horizontal section of **C** match the large labels (and colors) to the left of **C**. *Abbreviations*: confidence interval (CI)

High levels of X-inactivation skew were common in each dlPFC cell type. For example, among glutamatergic (excitatory) neurons, just 30 of 68 donors (44%; 95 percent confidence interval 34-54%) had active-X proportions between 50:50 and 60:40. Some 20 of 68 donors (29%; 95 percent CI: 21 - 38%) exhibited X-inactivation skew greater than 70:30, and 6 donors (9%; 95 percent CI 3 - 15%) exhibited skew greater than 80:20 (**Figure S5**).

Microglia were a frequent outlier (relative to other neocortical cell types) in their X-inactivation proportions (**Figure 2, A to C**), likely reflecting that microglia arise from a different developmental lineage than neurons and other glial cells (**Figure S9**). Microglia also tended to exhibit the most pronounced X-inactivation skew (even after accounting for sampling effects due to the numbers of cells sampled) (**Figure S8**). These observations suggest that X-inactivation skew in blood (whose cells, like microglia, are mesoderm-derived) may have relatively little information about X-inactivation skew in a person’s brain cells, except in uncommon cases of unusually large skew (see lower-right panel of **Figure 2B**).

Some pairs of neocortical cell types were far more correlated in their X-inactivation proportions than others were, in ways that reflected developmental relationships (**Figure 2, B and C** and **Figure S9**). Astrocytes and glutamatergic neurons tended to exhibit very similar X1:X2 proportions (R^2^ = 0.91), but glutamatergic neurons were less correlated with GABAergic (inhibitory) neurons (R^2^ = 0.76; bootstrap p-value = 0.01; **Figure 2, B and C** and **Figure S7**). This likely reflects the developmental histories of these cell populations: glutamatergic neurons and astrocytes are generated from the same ventricular-zone radial glial progenitors in the developing neocortex ^48–50^, whereas GABAergic interneurons arise in the medial and caudal ganglionic eminences (CGE and MGE) and migrate into the neocortex ^49,51,52^ (**Figure S9**).

The independent proliferation, differentiation, and long-distance tangential migratory events distinguishing GABAergic neurons from two different ganglionic eminences – CGE-derived GABAergic neurons (*LAMP5*, *VIP*, and *SNCG* types) and MGE-derived GABAergic neurons (*PVALB* and *SST* types) – did not substantially diminish the correlation in their active-X proportions (R^2^ = 0.93), which was among the strongest in our analysis (**Figure 2, B and C** and **Figure S7**). This strong correlation is consistent with shared early developmental origins in the ventral telencephalon, and suggests that subsequent developmental processes introduced relatively little additional variation in active-X proportions.

Active-X proportions for oligodendrocytes and their progenitors (OPCs) had their strongest correlations with each other (R^2^ = 0.84), though substantially less than the correlation between glutamatergic neurons and astrocytes. The correlation of oligodendrocytes with glutamatergic neurons, and astrocytes, was modest (R^2^ = 0.67 and 0.73, respectively), similar in magnitude to the correlation between glutamatergic neurons and GABAergic neurons (R^2^ = 0.76) (**Figure 2, B and C** and **Figure S7**). This suggests that some feature of the developing or mature oligodendrocyte lineage – such as persistent migration of OPCs from the subventricular zones – contributed to divergence in active-X proportions relative to nearby oligodendrocytes, glutamatergic neurons and astrocytes.

Two donors had dlPFC with extreme X-inactivation skew in specific cell lineages. In one donor, extreme X-inactivation skew affected all NPC-derived dlPFC cell types including GABAergic neurons (93:7), glutamatergic neurons (98:2), astrocytes (96:4), oligodendrocytes (95:5), and OPCs (98:2), but did not affect microglia (66:34) (Donor 3; **Figure 2A** and **Figure S4**). Another donor exhibited extreme skew in the oligodendrocyte lineage (oligodendrocytes and OPCs, 98:2), but not other dlPFC cell types (e.g., 51:49 among glutamatergic neurons) (Donor 2; **Figure 2A** and **Figure S4**). These extreme divergences may have resulted from lineage-specific selection for either X1-active or X2-active cells, based on (unknown) genetic variants and cellular phenotypes that distinguished these cells during embryonic development.

### Modest gene expression mosaicism due to X-inactivation outcomes

The distinct X-inactivation choices of individual cells could in principle give rise to functional mosaicism. Our approach makes it possible to detect functional mosaicism as systematic gene-expression differences between X1-active and X2-active cells of the same type. Because X1-active and X2-active cells in a patch of tissue share the same tissue context and come from the same donor, they serve as robust biological and technical controls for one another – potentially highlighting, when compared, any cell-autonomous effects that result from X-inactivation choice and affect a cell’s gene expression.

To evaluate the extent of such functional mosaicism in human females, we first compared gene expression between X1-active and X2-active cells of each cell type for 30 donors who had no known X-linked or brain-related disorders (hereafter referred to as “unaffected donors”). In each of these 30 donors, X1- and X2-expressing cells of the same type exhibited highly similar gene-expression patterns: evidence of differential expression was exhibited by just a few genes, was subtle in magnitude (absolute expression changes < 25%), and generally involved genes on the X chromosome itself (20-fold enrichment and p-value < 1e-5; accounting for the number of input autosomal and X-linked genes) (**Figure 3A** and **Figure S10**), likely reflecting the effects of X-linked *cis*-acting regulatory variants upon nearby X-chromosomal genes.

**Figure 3.**
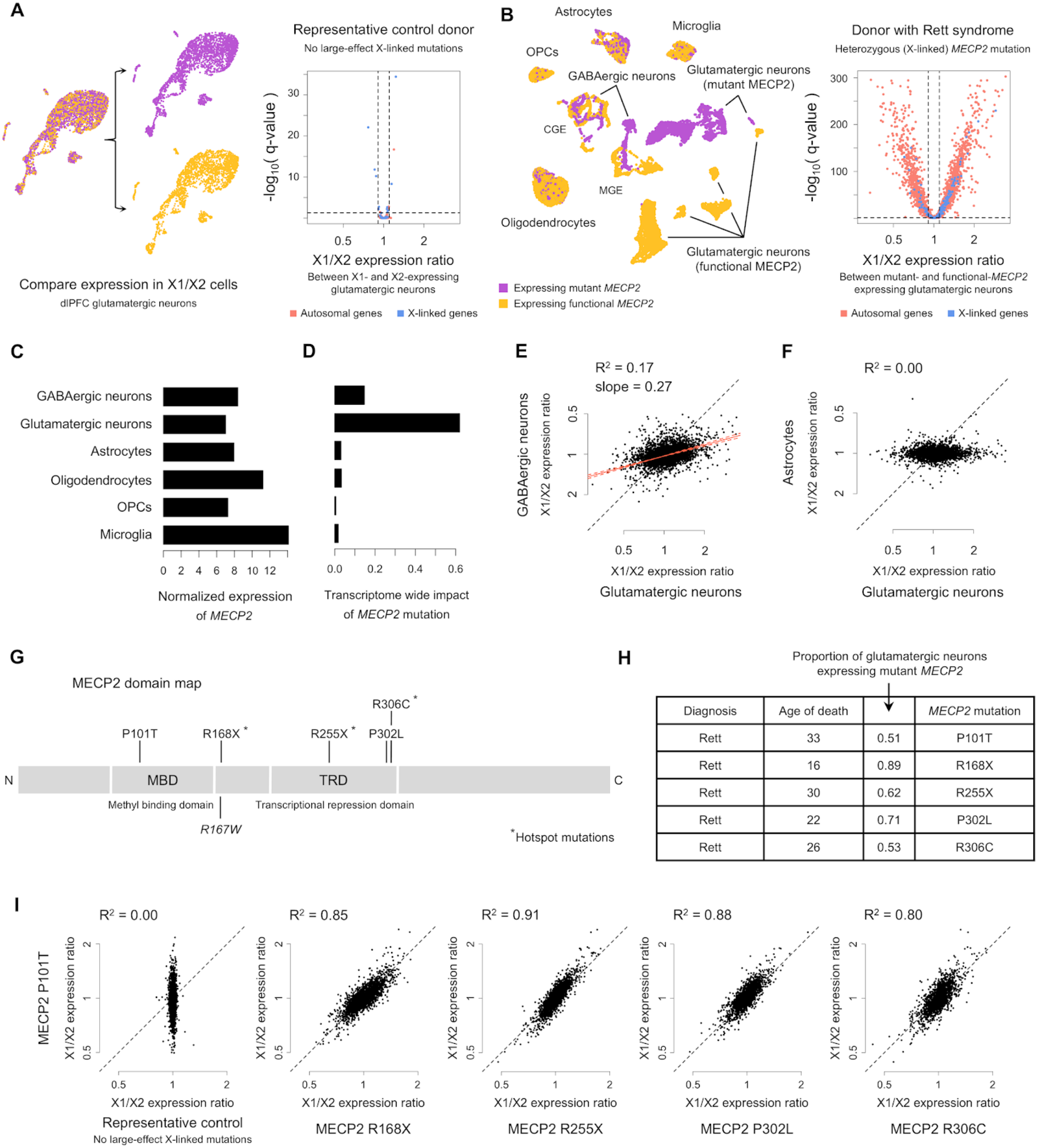
Cell-autonomous transcriptional changes associated with *MECP2* mutations. **(A)** Comparison of gene expression in X1- and X2-expressing dlPFC glutamatergic neurons in a representative control donor. Applying XIPHER, along with standard single-cell analyses, allows for cell-type resolution comparisons of X1/X2 cells in tissue from female donors. In the absence of large-effect X-linked mutations, differentially expressed genes are rare and exhibit subtle expression ratios – as shown in the volcano plot (X1/X2 expression ratios on the x-axis, false discovery rate (FDR) q-values on the y-axis). The vertical dashed lines represent 10% fold change values, up or down. Among control donors there is a significant enrichment of differentially expressed X-linked genes (blue points) (see also **Figure S10**), potentially driven by X-linked *cis*-regulatory variation differing between the X-chromosomes. **(B)** Comparison of X1- and X2-expressing dlPFC glutamatergic neurons in a female donor with a (heterozygous) pathogenic mutation in the X-linked *MECP2* gene (cause of Rett syndrome). In contrast to the donor in **A**, X1- and X2-expressing (i.e., mutant- or functional-*MECP2* expressing) glutamatergic neurons exhibit thousands of differentially expressed genes across all chromosomes. This transformation can be observed in both the UMAP representation for this donor (X1/X2 glutamatergic neurons, and, to a lesser degree, GABAergic neurons, segregated spatially) and in the “volcano plot” (where thousands of genes are differentially expressed). **(C and D)** Quantifying *MECP2* expression levels and mutation effects by cell type. **(C)** Normalized expression level (transcripts per 100,000) of *MECP2* in six major human neocortical cell types; values represent median normalized expression from donors lacking large-effect X-linked mutations. **(D)** Estimated transcriptome-wide impact of *MECP2* mutation (P101T) in the same six neocortical cell types (TRADE; see Methods) ^60^. **(E and F)** Comparison of gene X1/X2 expression ratios (i.e., fold change values) relative to signal in glutamatergic neurons (from the same female brain donors with Rett syndrome). In **E**, comparison of gene X1/X2 expression ratios between glutamatergic neurons (x-axis) and GABAergic neurons (y-axis) revealed a correlation (R^2^ = 0.17; p-value < 1e-5) in the genes up or down in cells expressing mutant-*MECP2*, but with the magnitude of these changes tending to be larger (3 - 4 fold; see slope) in glutamatergic neurons. A slope (red solid line) was calculated for this comparison (Deming regression) along with a corresponding 95% confidence interval (red dashed lines). In comparisons between gene X1/X2 expression ratios in glutamatergic neurons and astrocytes (**F**) no correlation was observed and effect sizes tended to be smaller (more clearly shown in **D**). **(G to I)** Analyses of motor cortex (BA4) from five Rett syndrome patients with distinct X-linked *MECP2* mutations. **(G)** Locations of mutations relative to MECP2 protein domains. The methyl-binding domain (MBD) mediates binding of MECP2 to DNA, while the transcriptional repression domain (TRD) recruits chromatin remodeling complexes. The five *MECP2* mutations (in the five Rett donors analyzed) are shown above the domain map. Asterisks indicate frequently recurring (“hotspot”) mutations, a set of eight mutations identified in > 60% of all known Rett cases. **(H)** Summary of donor metadata. **(I)** Comparisons of the cell-autonomous transcriptional differences (i.e., X1/X2 expression ratios) in motor cortex glutamatergic neurons between the five donors with an allelic series of *MECP2* mutations. In each scatter plot (1- 5), fold change values from differential expression analysis of X1- and X2-expressing glutamatergic neurons from two donors (x- and y-axis) are compared. By first making comparisons between X1/X2 cells within a donor, and then comparing X1/X2 expression ratios (differential expression results) across donors, it is possible to identify shared X-linked functional mosaicism signals across donors, despite potentially confounding biological and technical variables. In the absence of a true shared signal, for example, when comparing a representative control donor and a donor with Rett-syndrome (first scatter plot), no correlation is observed (R^2^ = 0). In contrast, all comparisons between donors with pathogenic *MECP2* mutations (scatter plots 2 - 5) were highly correlated, despite different *MECP2* mutations, different donor ages, and different proportions of mutant- and functional-*MECP2* expressing cells (**H**). All pairwise comparisons between these five donors with Rett syndrome are shown in **Figure S13.**

### Large cell-autonomous effects of *MECP2* mutations (Rett syndrome)

Females with functionally significant heterozygous mutations in X-linked genes could in principle have more-profound gene-expression mosaicism, in which the effects of a mutation ricochet through a cell’s regulatory networks to affect expression of genes on other chromosomes.

To test this idea, we next analyzed dlPFC from a donor with Rett syndrome (MECP2 mutation P101T), a severe neurodevelopmental disorder caused by heterozygous mutations in the X-linked *MECP2* gene. In contrast to the results from unaffected donors (**Figure 3A**), X1- and X2-expressing neurons exhibited thousands of gene-expression differences, involving genes on all chromosomes, in a way that suggested a broad, genome-wide, cell-autonomous perturbation of these cells’ biology (**Figure 3B**). The breadth of these effects may reflect that *MECP2* (methyl-CpG binding protein 2) encodes a DNA-binding protein responsible – through recruitment of chromatin-repressive complexes – for the regulation of thousands of genes.

Although *MECP2* transcripts were detected at similar levels in all neocortical cell types (**Figure 3C** and **Figure S11**), neurons exhibited far more X1/X2 expression differences than glial cells did (**Figure 3D** and **Figure S12**). Excitatory (glutamatergic) and inhibitory (GABAergic) neurons exhibited changes that were qualitatively similar but approximately four times stronger in glutamatergic neurons (**Figure 3E**), suggesting that a similar mechanism generates these differences but to different degrees. X1/X2 expression ratios in astrocytes and oligodendrocytes were far more modest, and also uncorrelated with X1/X2 expression ratios in neurons (**Figure 3F** and **Figure S12**). Consistent with the hypothesized primary role of *MECP2* as a transcriptional repressor, almost twice as many differentially expressed genes (absolute expression changes > 10%; false discovery rate (FDR) q-value < 0.01) were up-regulated (2,783) as were down-regulated (1,513) in mutant-*MECP2*-expressing neurons (p-value < 1e-5; binomial). All these results align with observations ^53^ that gene-body methylation (with which MECP2 interacts) is much more extensive in neurons than in glia.

A longstanding challenge in human genetics has been to determine the degree to which allelic series – different mutations in the same gene – have cell autonomous biological effects that are qualitatively or quantitatively distinct. We reasoned that XIPHER analysis might make it possible to compare the cell-autonomous effects of different types of *MECP2* mutations in a highly controlled manner, since gene-expression patterns could first be compared between individual cells (X1- vs. X2-expressing) in the same tissue – controlling for each brain donor’s genetic background, disease stage, health history, perimortem circumstances, and X-inactivation proportions – and these clean signatures of cell-autonomous effects (recognized from within-individual comparisons, using mosaicism) could then be compared across individuals with different *MECP2* mutations.

To this end, we analyzed motor cortex (BA4) of five females with Rett syndrome carrying distinct *MECP2* mutations (P101T, R168X, R255X, P302L, and R306C) affecting different MECP2 protein domains (**Figure 3, G and H**). Glutamatergic neurons from these donors exhibited almost-identical genome-wide patterns of X1/X2 expression ratios, with the same genes exhibiting X1/X2 differential expression and with fold-changes that were both highly correlated and similar in magnitude (**Figure 3I**; all ten pairwise comparisons of the five donors are shown in **Figure S13**). The functional-mosaicism signature we identified also correlated with a previous study that had, in donors with a truncating mutation in *MECP2* (R255X), utilized fluorescence activated cell sorting (FACS), and an antibody to a C-terminal MECP2 epitope, to separate and compare functional- to mutant-*MECP2* expressing nuclei (**Figure S14**) ^54^. This strong concordance of the cell-autonomous effect signature – across a range of *MECP2* mutations and genetic backgrounds – demonstrates that the cell-autonomous transcriptional effects of *MECP2* mutation in motor cortex glutamatergic neurons are shared across mutations that affect different MECP2 domains.

To better appreciate the cell-autonomous effects of *MECP2* mutations, we performed gene set enrichment analysis (GSEA) ^55^ on this shared signature of cell-autonomous effects. Within each donor, neurons expressing mutant *MECP2* alleles exhibited reduced expression of genes in Gene Ontology categories related to synapses and synaptic functions (**Figure S15**), suggesting reduced transcriptional investment in synapses. Reduced investment in synapses could in principle generate many downstream, non-cell-autonomous effects (e.g. via neural circuits), an idea to which we return below.

Neurons expressing mutant *MECP2* also exhibited increased expression of nuclear-encoded genes in functional categories related to mitochondrial ATP synthesis (**Figure S16**). Mitochondrial abnormalities have been previously observed in Rett syndrome ^56–59^ suggests this is at least in part a cell-autonomous consequence of *MECP2* dysfunction.

### Cell-autonomous effects of *CDKL5* mutations (CDD)

*CDKL5* deficiency disorder (CDD) is another severe X-linked neurodevelopmental disorder, with a historical and clinical connection to Rett syndrome. Rett and CDD have similar sets of symptoms, including: seizures; cognitive, language and motor impairments; sleep disturbances; autistic features; abnormal muscle tone; microcephaly; and repetitive hand movements. As a result, patients with CDD were long diagnosed with “atypical Rett syndrome” or “early-onset seizures variant Rett syndrome”. Once the cause of this disorder was discovered to be *CDKL5* (cyclin-dependent kinase-like 5), rather than *MECP2*, the disorder became known as *CDKL5* deficiency disorder (CDD). Since then, more than 150 studies have explored potential cell-autonomous biological connections between *CDKL5* and *MECP2*, with *in vitro* and animal model studies exploring the possibilities that MECP2 and CDKL5 physically interact; that CDKL5 phosphorylates MECP2 ^61,62^; and that *MECP2* represses *CDKL5* transcription ^63^.

To recognize the cell-autonomous biological effects of *CDKL5* mutation, and to evaluate whether *CDKL5* and *MECP2* mutations indeed cause similar cell-autonomous biological effects, we analyzed the dlPFC (BA9) of two female brain donors with CDD (**Figure 4, A and B**). As in the five donors with Rett syndrome (**Figure 3G to I**), and in contrast to the 30 donors without any brain-disorder diagnosis (**Figure 3A**), hundreds of genes across all chromosomes were differentially expressed when comparing X1-active to X2-active glutamatergic neurons within tissues from females affected by CDD (**Figure 4, C to F**).

**Figure 4.**
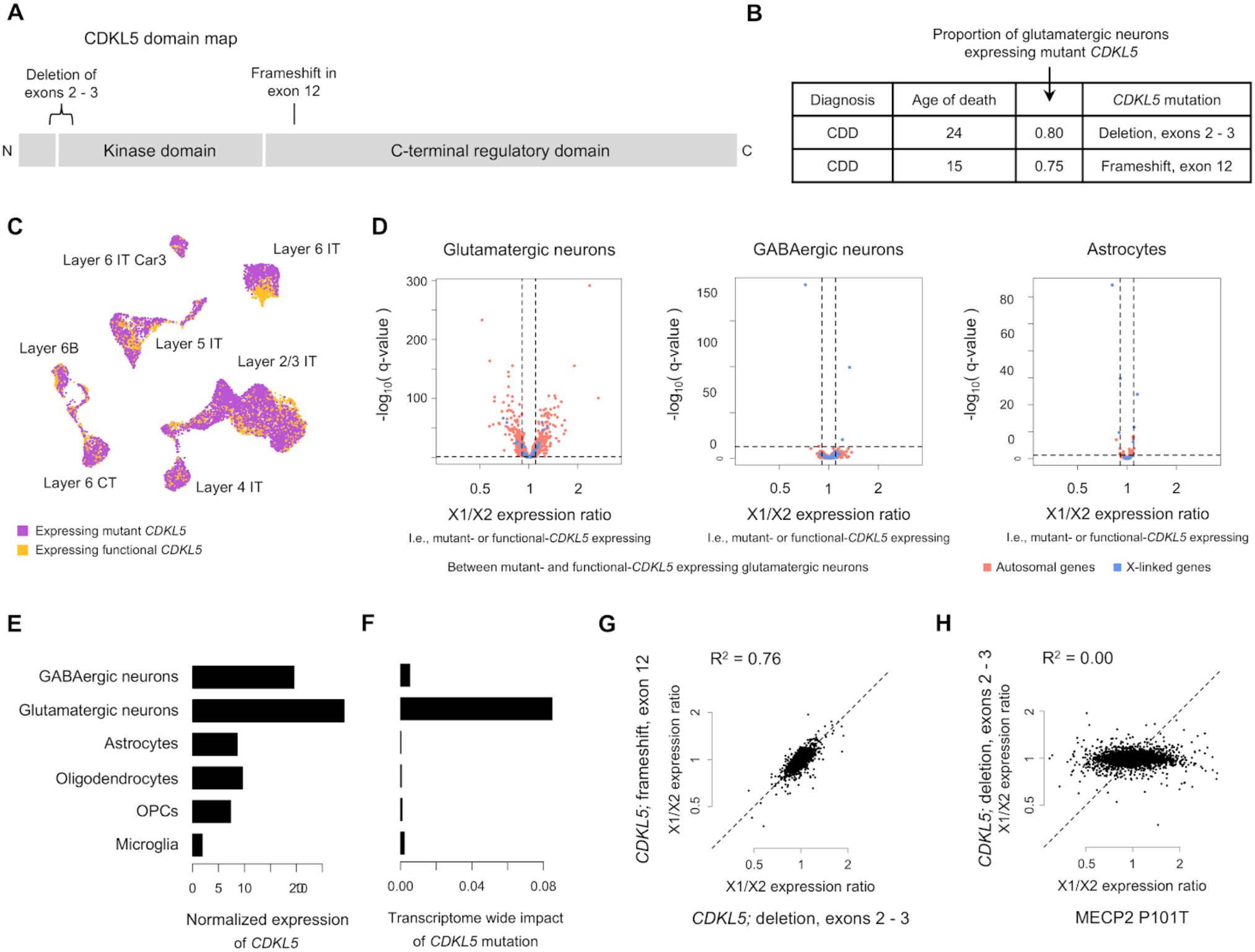
Cell-autonomous transcriptional changes associated with *CDKL5* mutations. **(A and B)** Domain map and donor metadata for CDKL5 and two analyzed donors with CDD. The kinase domain of CDKL5 is the primary functional domain of the protein and was directly impacted by a 100 kb deletion in one of the CDD donors analyzed. The first CDD donor had a large-scale deletion overlapping exons 2 and 3 of *CDKL5*; the second CDD donor had a frameshift mutation in exon 12, impacting the C-terminal regulatory domain of the CDKL5 protein. **(C)** UMAP representation of dlPFC (BA9) glutamatergic neuronal subtypes in a donor with CDD, colored by expression of mutant or functional *CDKL5*. **(D)** Representation of gene X1/X2 expression ratios (i.e., fold change values) and FDR q-values from differential expression analyses of three selected dlPFC cell types from a female brain donor with CDD (CDKL5 mutation). Autosomal genes are colored in red and X-linked genes are colored in blue. The vertical dashed lines represent 10% fold change values, up or down. The horizontal dashed line represents an FDR q-value of 0.01. See also **Figure S11** for *CDKL5* expression levels among dlPFC subtypes. **(E and F)** Quantifying *CDKL5* expression levels and mutation effects by cell type. **(E)** Normalized expression level (transcripts per 100,000) of *CDKL5* in six major human neocortical cell types; values represent median normalized expression from donors lacking large-effect X-linked mutations. **(F)** Estimated transcriptome-wide impact of *CDKL5* mutation (frameshift, exon 12) in the same six neocortical cell types (TRADE; see Methods) ^60^. **(G and H)** The differential expression fold changes observed in the two analyzed CDD donors were highly correlated **(G)**, as observed in comparisons between Rett donors. **(H)** When comparing the cell-autonomous transcriptional changes observed in donors with CDD (*CDKL5*) and Rett syndrome (*MECP2*) there was no observed correlation in global gene expression changes. These comparisons were made using dlPFC (BA9) datasets. *Abbreviations*: *CDKL5* deficiency disorder (CDD); intratelencephalic (IT); corticothalamic (CT)

The X1/X2 expression differences in the two donors affected by CDD (with distinct *CDKL5* mutations) were strongly correlated and similar in magnitude (**Figure 4G**), providing additional evidence for the ability of such analysis to recognize core cell-autonomous effects of mutations, despite the many other factors (age, genetic background, health history, and perimortem circumstances) that distinguish brain donors from one another.

In CDD, as in Rett Syndrome, neurons exhibited many more X1/X2 expression differences than any glial cell types did, and glutamatergic neurons exhibited stronger X1/X2 expression differences than GABAergic neurons did (**Figure 4, D to F** and **Figure S17**). In CDD though (and in contrast to Rett syndrome), this appeared to potentially reflect cell-type-specific expression levels of *CDKL5*, which was highest in glutamatergic neurons, next highest in GABAergic neurons, and minimally expressed in non-neuronal cell types (**Figure 4E** and **Figure S11**). Notably, the number of differentially expressed genes was lower in donors with CDD relative to donors with Rett syndrome (despite greater statistical power, due to deeper sampling of nuclei), and a “transcriptome-wide impact” (TWI) score that corrects for power also suggested more-modest impact (**Figure 3D** and **Figure 4F**). Also, in contrast to analyses in donors with Rett syndrome, expressing the mutant copy of *CDKL5* was associated with a slight bias towards downregulation (rather than upregulation) among the affected genes (227 and 322 up- and down-regulated genes; ≥ 10% fold change; FDR q-value < 0.01; p-value = 5.8e-5, binomial). CDD also appeared to more profoundly affect deep-layer relative to upper-layer glutamatergic neurons: gene-expression changes in layer 6 intratelencephalic-projecting (L6IT) glutamatergic neurons were much greater in magnitude (though qualitatively similar) to those in layer 2/3 intratelencephalic-projecting (L23IT) glutamatergic neurons (**Figure S18**).

Though Rett and CDD share many clinical features in common, and though they each had robust sets of cell-autonomous effects that replicated across their respective allelic series (**Figure 3I** and **Figure 4G**), we detected no correlation between their cell-autonomous effects on neurons’ gene expression (dlPFC datasets; **Figure 4H**). Thus, though *CDKL5* and *MECP2* mutations each cause profound, reproducible constellations of cell-autonomous transcriptional changes in neurons, they elicit very different constellations of changes.

Cell-autonomous effects of *CDKL5* mutations appeared to involve distinct functional themes in comparison to the effects of *MECP2* mutations. These themes included lipid phosphorylation (down-regulated), regulation of the TGF-beta pathway (down-regulated), translation and peptide biosynthesis (down-regulated), and cell adhesion (upregulated) (**Figure S15 and S16**). None of these had been salient cell-autonomous effects of *MECP2* mutations. Nor did *CDKL5* mutations appear to cell-autonomously increase expression of ATP synthesis genes in the way that *MECP2* mutations did.

Intriguingly, though, *CDKL5* mutations, like *MECP2* mutations, resulted in reduced transcriptional investment in genes with synaptic functions (chemical synaptic transmission; GO0007268) (**Figure S15**). However, the specific synapse-associated genes affected by *MECP2* and *CDKL5* mutations overlapped no more than expected by chance (GSEA leading-edge genes for *MECP2* and *CDKL5* DE analyses: Jaccard index = 0.3; p-value of 0.4, hypergeometric test) (**Figure S19**). It seems possible that both mutations result in reduced synaptic connectivity for the affected neurons – consistent with earlier observations of dendritic spine loss in both disorders – but if so, they appear to do so via different cellular regulatory pathways.

### Screening for strong functional mosaicism linked to X-inactivation choice

Many people are thought to harbor heterozygous mutations of significant biological effect that cause subclinical conditions, elicit clinical conditions whose nature is not recognized by conventional genetic diagnosis, or contribute to complex disease. A subset of such mutations could be on X chromosomes. We hypothesized that XIPHER could screen snRNA-seq data from many females to identify people with unusual levels of gene-expression mosaicism that suggested an impactful X-linked effect, even if that effect was not previously known.

To pursue such analysis, we first developed a metric for measuring X-inactivation-linked gene-expression mosaicism in a manner robust to differences in statistical power. Since power considerations affect autosomal and X-linked genes similarly, we measure the ratio of the fraction of autosomal genes to the fraction of X-linked genes with evidence of X1:X2 differential expression (a value we call ratio^AX^) for a given donor and cell type; this metric assesses the extent to which an X-linked effect has caused a genome-wide perturbation of gene expression. As expected based on our earlier analyses (**Figure 3A** and **Figure S10**), we found that ratio^AX^ was close to zero (0.00 - 0.02) in analyses of brain tissue from all (30 of 30) unaffected donors, and close to one (0.9 - 1.3) in all (7 of 7) donors affected by Rett syndrome or CDD.

We then analyzed snRNA-seq data from 68 female donors (30 controls and 38 affected with schizophrenia, the same samples characterized in **Figure 2**) ^47^ for X-inactivation-associated distortions in neuronal gene expression (**Figure 5A**). Of these donors, most (66 of 68, including all 30 unaffected donors) exhibited ratio^AX^ close to zero (0.00 - 0.03), suggesting that they did not have any X-linked variants that strongly perturbed their biology. However, two brain donors (Donor 1 and Donor 2) – both diagnosed with schizophrenia – exhibited ratio^AX^ values close to 1.0, suggesting that autosomal genes were differentially expressed as much as X-linked genes were. This appeared to have arisen from broad gene-expression differences between X1-active and X2-active neurons in both donors (**Figure 5B**). This finding suggests that differences between these donors’ X chromosomes had profound effects on genome-wide gene expression in their neurons.

**Figure 5.**
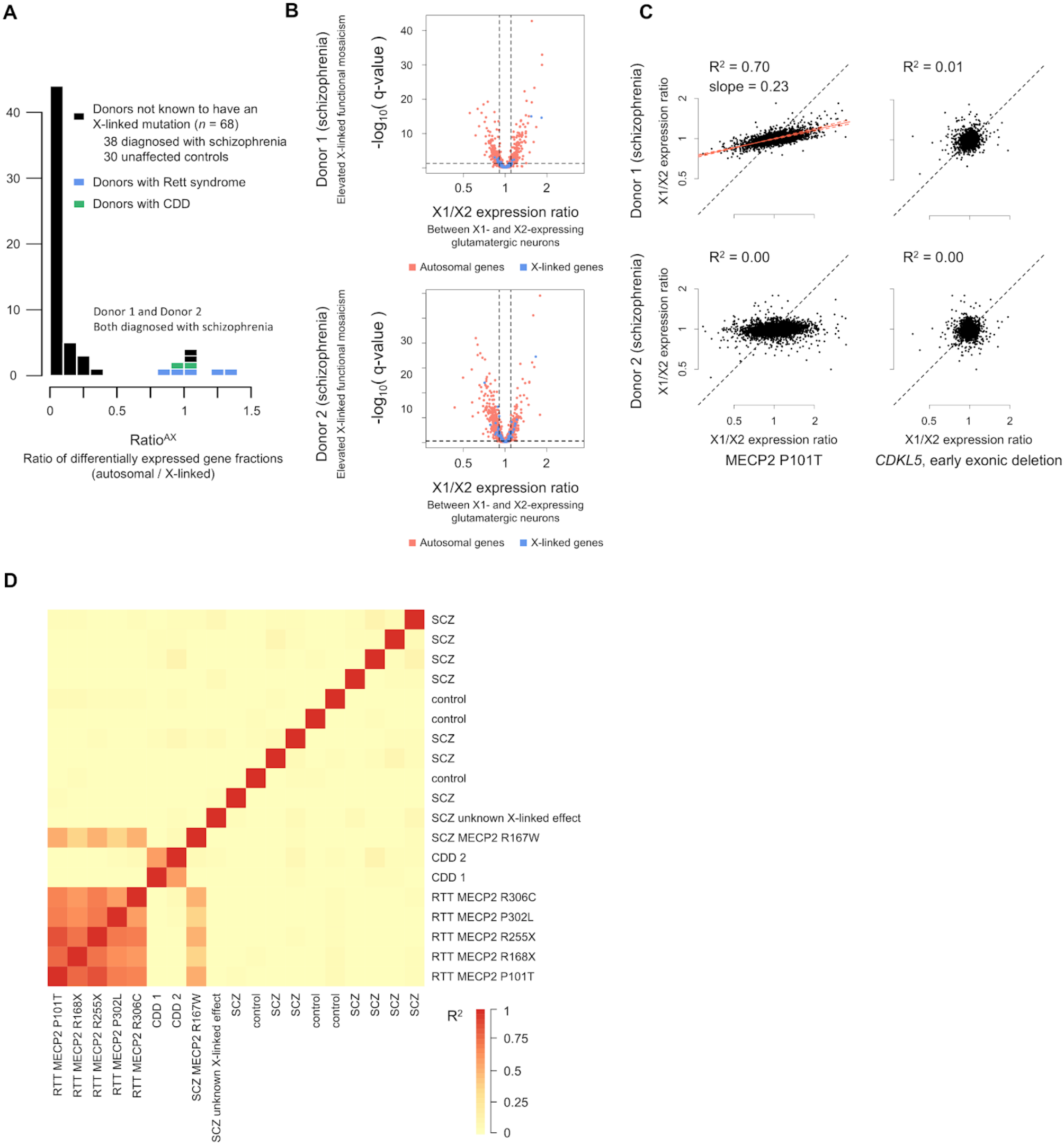
Screening for functional X-linked mosaicism; discovery of a previously unidentified *MECP2* mutation in a patient diagnosed with learning disabilities and schizophrenia. **(A)** Distribution across 68 brain donors (black) of a metric (ratio^AX^, x-axis) of the relative extent to which autosomal versus X-linked genes are differentially expressed between X1-expressing vs. X2-expressing cells of the same type – an estimate of the tendency to which X-linked genetic variation has broadly affected a cell’s biology (beyond the expected effect on expression of X-linked genes). The 68 donors were not previously known to have genetic disorders caused by X-linked mutations. Seven donors with either Rett syndrome (blue) or CDD (green) are included as positive controls. Two donors (D1 and D2) who exhibited ratio^AX^ values near one (and in the range observed for donors with known large-effect X-linked mutations) are further analyzed in **B to D**. **(B)** Differential expression analysis comparing X1-expressing to X2-expressing glutamatergic neurons in D1 and D2. This indicates the presence of some form of impactful X-linked functional mosaicism acting in these donors. Both donors had been previously diagnosed with schizophrenia and were not previously known to have large-effect X-linked mutations. **(C)** Comparisons of X-inactivation-linked gene-expression difference profiles (X1 vs. X2 fold-ratios) of D1 and D2 to donors with either *MECP2* (left) or *CDKL5* (right) mutations. Note the small slope (much less than 1.0) of the comparison in the upper left, potentially suggesting that D1 may have an *MECP2* mutation of more-modest molecular effect. Subsequent whole-exome sequencing of D1 revealed the presence of an *MECP2* mutation (MECP2 R167W), which has previously been associated with X-linked intellectual disability with a clinical phenotype much milder than typical Rett syndrome. The transcriptional signature observed in D2 did not correlate with either *MECP2* or *CDKL5* mutation signatures, indicating some other, currently unknown, source of functional X-linked mosaicism. **(D)** Pairwise correlations in the X1/X2 expression ratios (i.e., functional-mosaicism signatures) from five donors with Rett syndrome, two donors with CDD, two donors diagnosed with schizophrenia but showing evidence of large-effect X-linked mutations, and 10 representative schizophrenia and control donors not showing signs of large-effect X-linked mutations. The same genes used to calculate the donor-donor correlations in this analysis are represented in **Figure S20**.

For one of these two brain donors (Donor 1), the genome-wide pattern of X1/X2 differential expression correlated strongly with the signature we had previously observed in the five donors affected by Rett syndrome – though with gene-expression changes more modest in magnitude (**Figure 5C**, upper left). None of the other 67 donors in the screen (including Donor 2) exhibited X1/X2 differences that correlated with those observed in Rett syndrome (**Figure 5C**, bottom left), and no donor (including Donor 1 or Donor 2) exhibited a gene-expression-mosaicism signature that correlated with the X1/X2 expression changes observed in the two CDD donors (**Figure 5C**, right column).

Together these observations suggested that Donor 1 might have a heterozygous genomic alteration affecting *MECP2*. To test this hypothesis, we performed whole-exome sequencing. Analysis identified a heterozygous missense mutation (encoding R167W) in *MECP2*. This mutation, which does not directly impact either the MBD or TRD domains of *MECP2*, has previously been associated with X-linked intellectual disability ^25,64,65^. The clinical impact of the mutation is complex and differs from that of classical Rett-associated MECP2 mutations. While severe *MECP2* mutations in hemizygous males can cause neonatal encephalopathy and early mortality, R167W has been observed in both sexes ^25,64^, consistent with a potentially more modest molecular effect than many mutations implicated in classical Rett syndrome. Supporting the hypothesis that the *MECP2* R167W mutation has a milder cell-autonomous effect than typical Rett syndrome mutations do, the X1/X2 gene-expression differences in this donor were strongly correlated with those in Rett donors, yet were systematically smaller in magnitude (**Figure 5C**, upper left).

Though Donor 1’s medical records did not mention Rett syndrome, her clinical history included early intellectual disability, vision impairment, motor impairment, and onset of psychosis symptoms at a young age (13 years). These clinical features are unusual in schizophrenia and yet are far milder than the typical presentation of Rett syndrome. Analysis of her X-inactivation patterns found an additional moderating factor (beyond the more-modest cell-autonomous effect in **Figure 5C**): only 25% of the glutamatergic neurons in her tissue appeared to express the X chromosome with the mutant *MECP2* allele (**Figure S4)**.

## Discussion

To better recognize the role of X inactivation and X-linked genetic variation in human health and disease, we developed a method (XIPHER) to identify the active X chromosome in individual cells, by combining sc/snRNA-seq analysis with a novel computational approach.

Identifying the cell-type-specific basis of disease pathogenesis is a core goal in biomedical research today. For many mutations, it is unknown whether the cell-autonomous effect of the mutation manifests in one, two or many cell types. Many of these genes are broadly expressed, but the impact of a mutation may have greater cell-type specificity than is suggested by that gene’s expression pattern. For example, although *MECP2* RNA transcripts were detected at similar levels in all dlPFC cell types (**Figure 3C** and **Figure S11**), the cell-autonomous impact of *MECP2* mutations varied greatly by cell type (**Figure 3D** and **Figure S12**). This result highlights the value in directly measuring perturbations in a cell-type-specific and cell-autonomous manner, and the potential error in equating a gene’s expression level with its biological significance to a cell type.

A key challenge in human genetics involves interpreting allelic series: determining whether different mutations in the same gene have similar, greater, lesser, or qualitatively distinct cell-autonomous effects. Across all six donors with distinct *MECP2* mutations (including a donor diagnosed with schizophrenia), and between two donors with distinct *CDKL5* mutations, analysis was able to recognize that cell-autonomous transcriptional changes were highly correlated across allelic series of mutations in the same gene (**Figure 3I** and **Figure 4G** and **Figure 5C**, upper left). This was clear despite profound variation in donor ages, genetic backgrounds, health histories, causes of death, peri-mortem circumstances, and X-inactivation skew (**Figure 3H** and **Figure 4B**), indicating that, for both disorders, cell-autonomous transcriptional changes are shared across affected individuals with distinct mutations in the same gene.

In contrast, despite similarities between Rett and CDD at the level of brain and behavioral phenotypes, our analyses found the cell-autonomous transcriptional effects of *MECP2* and *CDKL5* mutations to be quite different (**Figure 4H** and **Figure S20**). Their shared clinical features may therefore reflect convergence downstream of these distinct transcriptional effects, potentially at the level of neural circuits and systems. These findings suggest that shared brain and behavioral phenotypes can arise despite striking differences in the cell-autonomous transcriptional effects of the underlying mutations. We believe this will be an important consideration when comparing human brain disorders, interpreting genetic associations, and evaluating animal models.

Another key challenge in human disease biology – especially for polygenic disorders for which many genes have been identified – involves the question of convergence: recognizing where and how these genetic effects converge. Awareness of the extent to which functional convergence can occur by cell-nonautonomous mechanisms (as appears to be the case for Rett and CDD) could also inform the analysis of brain disorders such as schizophrenia and autism, in which mutations in tens to hundreds of different genes profoundly increase risk ^66^; ^67–69^. In fact, two donors identified in our screen for unusual X-inactivation-associated gene-expression mosaicism (**Figure 5**) – one we subsequently found to have an *MECP2* R167W mutation, the other with an unidentified underlying cause – had both been diagnosed with schizophrenia, though the cell-autonomous transcriptional effects of their X-chromosome variants were quite distinct (R^2^ = 0.01) (**Figure 5, C and D** and **Figure S20**), and though 36 other females with schizophrenia had no evidence of strong X-linked genetic perturbations. If these effects did indeed contribute to the clinical history of these two individuals, which seems plausible given the hundreds of genes whose expression levels were perturbed in a cell-autonomous manner (**Figure 5B**), they manifested largely distinct cell-autonomous effects, which may have converged biologically at a higher level of organization. This suggests that complex brain disorders may arise from distinct cellular perturbations that ultimately converge through network or developmental circuit mechanisms.

We expect that brain and other tissue from very many females with known or unknown X-linked mutations will be profiled by snRNA-seq in the future. Our analytical approach could be used to create a catalog of transcriptional signatures of the cell-autonomous transcriptional effects associated with each mutation and condition, in each cell type. Analysis indicated that such “cell-autonomous effect” signatures are highly diagnostic, as they were similar across people with mutations in the same gene (**Figure 5D** and **Figure S20**) – despite humans’ abundant diversity of genetic backgrounds, ages, health histories, and environmental exposures – and strongly distinguished the effects of different mutations (**Figure 4H**) or of mutations in the same gene with different magnitudes of cell-autonomous impact (**Figure 5C**, top left). Such an analysis could be used to identify and quantify the effects of X-linked genetic perturbations in patients not already known to have impactful X-linked mutations (as in the two persons with schizophrenia in **Figure 5**), or in patients with X-linked variants of unknown significance, or to aid in interpretation of other biological signatures (e.g., transcriptional changes in case-control studies or cell-culture systems). Though we focused here on human neocortical cell types and on two genes associated with neurodevelopmental disorders, XIPHER could be similarly applied to single-cell data from any tissue.

The clear, reproducible signatures of cell-autonomous genetic effects of specific mutations could also be used to screen for pharmacological interventions that might resist or reverse such effects. Such interventions, by acting directly on cell-autonomous effects (rather than on downstream sequelae), could in principle be the kinds of interventions most likely to address the root biological causes of disease pathogenesis.

### Limitations of the study

Though *MECP2* and *CDKL5* mutations had uncorrelated effects upon gene expression in the neocortical cell types studied, our results cannot formally exclude the possibility that one or more of the genes in their intersection is biologically consequential, e.g., in leading to convergent non-cell-autonomous effects upon other cell types. Our analyses were also limited to postmortem neocortical tissue from adolescent and adult donors, leaving open the possibility of greater convergence of their cell-autonomous effects in other brain regions or at earlier developmental stages.

## Resource availability

### Lead Contact

Steven A. McCarroll

### Materials Availability

This study did not generate new unique reagents.

### Data and Code Availability

Data generated in this study will be deposited in the Neuroscience Multi-Omic (NeMO) Archive (https://assets.nemoarchive.org/dat-67jhyt0) before acceptance and made publicly available by the date of publication. XIPHER, the software used to infer X-inactivation outcomes from single-cell or single-nucleus RNA-seq data, is publicly available at GitHub: https://github.com/freeseek/xipher. Additional original analysis code, together with the data required to test that code, is being prepared and will be deposited in a public repositories (GitHub and Zenodo, respectively) before acceptance. Any additional information required to reanalyze the data reported in this paper is available from the lead contact upon request.

## Acknowledgements

This work was supported by the CDKL5 Program of Excellence Pilot Grant Program (provided by the Loulou Foundation through the Orphan Disease Center of the University of Pennsylvania) and the Stanley Center for Psychiatric Research. We thank the Harvard Brain Tissue Resource Center, the International Rett Syndrome Foundation, and the International Foundation for CDKL5 Research for providing tissue for this project. We also thank the brain donors and their families, whose generosity made this work possible. Marina Hogan, Kiely French, and Kiku Ichihara aided in tissue requisition. Alyssa Lutservitz, Christopher Mullally, Curtis Mello, Heather De Rivera, and Nora Reed contributed to snRNA-seq experiments. Alec Wysoker developed and maintained an analysis pipeline for snRNA-seq data alignment. James Nemesh developed computational tools supporting snRNA-seq analyses. Mario Suva and Itay Tirosh provided raw single-cell binary alignment files for the human glioblastoma analyses. We thank Christopher Walsh, Mark Daly, and Elise Robinson for their guidance throughout this project.

## Author contributions

S.C.B. and S.A.M. conceived the study. S.C.B. and M.G. planned the experiments. M.G. performed the experiments and initial data processing, with assistance from S.C.B., and curated and managed study datasets. S.B. led the biobank that managed and provided the tissue resources used in the study. S.C.B. conceived and performed the analyses. G.G. implemented XIPHER as publicly available software. J.N. created computational infrastructure that supported a variety of analyses. S.C.B. interpreted the data, with analytical and interpretive input from N.K. and S.B. and supervision from S.A.M. S.A.M. and S.C.B. acquired funding for the study. S.C.B. and S.A.M. wrote the manuscript, with feedback from S.B. All authors reviewed the manuscript.

## Declaration of generative AI and AI-assisted technologies

The authors used ChatGPT for proofreading of manuscript text and drafting portions of the Methods. After using these tools, the authors reviewed and edited the content as needed and take full responsibility for the content of the publication.

## Legends for supplemental figures

**Figure S1. Evaluation of heterozygous X-linked SNP discovery and phasing using two alternative phasing approaches.**

**(A)** Evaluation of heterozygous X-linked SNP discovery and phasing (snRNA-seq + XIPHER) using a mouse F1 hybrid system. All heterozygous SNPs and their phase orientations (haplotypes) are inherently known for mice resulting from the cross of two divergent inbred parental strains (i.e., F1 hybrid mice) (when whole-genome sequencing (WGS) data is available for both parental strains). To critically evaluate the performance of our phasing strategy we sacrificed a female C57BL/6J × WSB/EiJ F1 hybrid mouse, dissected and flash-froze frontal cortex tissue, extracted nuclei, and generated snRNA-seq data (29,110 nuclei) for snRNA-seq-based SNP discovery and phasing. WGS data for the C57BL/6J and WSB/EiJ parental strains was publicly available through the Mouse Genomes Project ^70^ and provided a complete set of heterozygous X-linked SNPs with perfect phase information for the female F1 hybrid mouse. The first two pairs of bars (above the dashed line) represent analyses utilizing this information. The last two pairs of bars (below the dashed line) use only heterozygous X-linked SNPs discovered and phased using snRNA-seq + XIPHER. The first pair of bars (pink) represent the number of known heterozygous X-linked SNPs with at least one observation in the snRNA-seq data (light pink bar) and the number of transcripts (UMIs) overlapping those SNPs in the snRNA-seq data (dark pink bar). The second pair of bars (blue) represent the number of known heterozygous X-linked SNPs with at least one observation in the snRNA-seq data and with known phase (light blue bar) and the number of transcripts (UMIs) overlapping those SNPs in the snRNA-seq data (dark blue bar). Because the F1 hybrid system inherently provides complete phase information the values do not change relative to the previous (pink) bars but are included to match the format in panel **B**. Below the dashed line, the third pair of bars (green) represent the number of heterozygous X-linked SNPs (with at least one observation in the snRNA-seq data) that were identified and phased using only the snRNA-seq data and XIPHER (light green bar) and the number of transcripts (UMIs) overlapping those SNPs in the snRNA-seq data (dark green bar). Of the 108,316 transcripts overlapping known heterozygous X-linked SNPs (dark pink bar) 100,718 transcripts (93%) (dark green bar) were assigned to a haplotype by XIPHER. The light orange bar represents the number of SNPs (excluding those within the *XIST* locus – which is expressed predominantly from the inactive X chromosome) with phase discordance between (i) the inherent phasing from the F1 hybrid system and (ii) the phase determined by XIPHER (17 of 6,548; 0.3%). The dark orange bar represents the number of transcripts in the snRNA-seq data overlapping discordant SNPs (24 of 100,718; 0.02%); most discordant phasing arises in SNPs poorly represented in the snRNA-seq data.

**(B)** Evaluation of heterozygous X-linked SNP discovery and phasing (snRNA-seq + XIPHER) in a female brain donor using Linked-Reads phasing. Linked-Reads (10x Genomics) ^71^ is a molecular, DNA-based strategy for the simultaneous discovery and phasing of heterozygous SNPs. High molecular weight genomic DNA fragments are encapsulated in nanoliter droplets along with droplet-specific tagged primers, allowing for preparation of libraries for standard short-read WGS while enabling computational inference of long-range phase information. This technology has the advantage of providing phase information for any human individual (i.e., not requiring parental DNA), however, unlike in the mouse F1 hybrid system, not all identified heterozygous SNPs are phased. Both Linked-Reads data (providing heterozygous SNPs of known phase) and snRNA-seq data (19,967 nuclei) were generated from dorsolateral prefrontal cortex (dlPFC; BA46) of a female brain donor. The structure of **B** mirrors that of **A**. The first two pairs of bars (above the dashed line) represent analyses utilizing the Linked-Reads data. The last two pairs of bars (below the dashed line) use only heterozygous X-linked SNPs discovered and phased using snRNA-seq + XIPHER. Note that, unlike in **A**, the pink bars (heterozygous SNPs) and blue bars (phased heterozygous SNPs) differ (due to the incomplete phasing information provided by the linked-read approach). Of the 246,408 transcripts overlapping heterozygous X-linked SNPs identified by WGS (dark pink bar) 192,560 transcripts (78%) (dark green bar) were assigned to a haplotype by XIPHER. Of those transcripts, only 0.01% (19 of 192,560) (dark orange bar) overlapped SNPs with discordant phase between XIPHER and linked-read phasing.

*Abbreviations*: single-nucleus RNA-seq (snRNA-seq); single nucleotide polymorphism (SNP); unique molecular identifier (UMI); whole genome sequencing (WGS)

**Figure S2. Estimate of active-X inference efficiency in snRNA-seq data generated from frozen postmortem dlPFC of female brain donors.**

**(A)** Scatter plot comparing the number of input nuclei (x-axis) and number of heterozygous X-linked SNPs phased by XIPHER (y-axis) in snRNA-seq data generated from frozen postmortem dlPFC (BA46) of 55 female brain donors (each point represents a donor). Of the 68 female brain donors described here (see **Figure 2** and Methods), 13 control donors were sampled independently in other snRNA-seq experiments; these donors are excluded from this figure to better represent XIPHER performance using input data from a single snRNA-seq experiment. The dashed blue line – corresponding to 1,500 phased SNPs (the approximate number of phased SNPs resulting in robust active-X inference; see **B** and **C**) – is shown for reference across plots.

**(B and C)** Scatter plot comparing the number of heterozygous X-linked SNPs phased by XIPHER (x-axis) and the proportion of cells with high-confidence active-X inference by XIPHER (y-axis) for the same donors shown in **A**. In **B**, the proportion calculation includes all dlPFC cell types. In **C**, the proportion calculation is limited to glutamatergic neurons, which tend to have larger single-cell libraries (and thus more opportunities to observe transcripts overlapping phased SNPs). Note that there is no expected X1/X2 calling bias even for cell types with smaller libraries.

*Abbreviations*: single nucleotide polymorphism (SNP)

**Figure S3. Clustering, annotation, and XIPHER analysis of scRNA-seq data from two glioblastoma patients.**

Each of the six panels (**A** to **F**) contain a two-dimensional UMAP representation of data from two scRNA-seq experiments from glioblastoma of two female patients. Each point represents a cell. The two-dimensional proximity of points reflects the transcriptional similarity of cells.

**(A to C)** Identification of the three expected glioblastoma cell types using known markers for the two immune cell types: macrophages (**A**) and T-cells (**B**). The remaining clusters are the cancer cells, which, unlike the immune cell types, do not co-cluster across donors/tumors (**C** and **D**).

**(D to F)** Plotting cells with high-confidence X1/X2 (purple/yellow) active-X calls. The two donors analyzed (colored in **D**), are plotted separately in (**E**) and (**F**) given that the X1/X2 identities are not meaningful across individuals. For consistency in these two plots, X1 is defined as the X chromosome expressed in cancer cells in both patients.

*Abbreviations*: uniform manifold approximation and projection (UMAP)

**Figure S4. Active-X proportions for seven major dlPFC cell types in 68 donors.**

Plots of the same style described in **Figure 1, G to I** – summary of the active-X proportions for each of seven major dlPFC (BA46) cell types – for the 68 female donors summarized in **Figure 2**. White error bars represent the 95% confidence interval (binomial) of the proportion estimate in each donor-cell-type set, based on the expected noise corresponding to sampling depth. The x-axis is the same for all plots. Donor numbers (shown above each plot) match those in **Figure 2A**, and elsewhere.

*Abbreviations*: caudal ganglionic eminence (CGE); medial ganglionic eminence (MGE); oligodendrocyte progenitor cell (OPC)

**Figure S5. X-inactivation skew distributions for seven major dlPFC cell types.**

The X-inactivation skew distributions (frequency histograms) are shown for each of seven major dlPFC (BA46) cell types collected from 68 female donors. Skew (x-axis) is defined as the percentage of cells expressing the more frequently expressed X chromosome. Donor/cell-type combinations containing fewer than 20 cells were excluded from these analyses (the number of included donors for each cell type are indicated above each summary table on the right side of the figure). The observed counts of donors with observed skews falling within each of three bins (< 60:40, ≥ 70:30, ≥ 80:20; borders shown as dashed lines in the histograms) are summarized in the center column of each table, by cell type. To account for the uncertainty in observed X-inactivation skew estimates, resulting from (i) incomplete sampling of cells in each donor and (ii) incomplete sampling of donors from the female population, a bootstrapping approach (10,000 iterations; see Methods) was used to calculate the 95% confidence interval for the corresponding population estimates. These percent values, given as a range, are shown in the right most column in each summary table.

**Figure S6. Correcting active-X proportion correlation estimates for cell-sampling noise.**

(**A and B**) Evaluation of the sampling-depth correction using repeated downsampling of astrocyte X1/X2 observations from snRNA-seq data from the dlPFC (BA46) of 68 female donors. For each donor, astrocyte observations were randomly downsampled to retain 10 - 90% of the original cells, in increments of 10%. At each sampling depth, downsampling was repeated 10,000 times, and the squared Pearson correlation (R^2^) between astrocyte and glutamatergic-neuron active-X proportions across donors was calculated. Each curve represents the distribution of R^2^ estimates across 10,000 iterations, with colors indicating the fraction of astrocytes retained (legend). (**A**) Uncorrected correlation estimates. As fewer astrocytes are sampled, the distributions shift toward lower R^2^ values, reflecting increasing attenuation from cell-sampling noise. (**B**) Correlation estimates after applying the sampling-depth correction described in Methods to each iteration. The correction substantially reduces the dependence of R^2^ estimates on sampling depth.

**Figure S7. Pairwise cell type Xi skew comparison scatterplots.**

Plots of the same style described in **Figure 2B** for all possible pairwise comparisons of seven major dlPFC cell types.

**Figure S8. Estimate of mean X-inactivation skew for seven major dlPFC cell types.**

To account for the uncertainty in observed X-inactivation skew estimates, resulting from (i) incomplete sampling of cells in each donor and (ii) incomplete sampling of donors from the female population, a bootstrapping approach (10,000 iterations; see Methods) was used to calculate the 95% confidence interval for the population mean X-inactivation skew for each of seven major dlPFC (BA46) cell types (see **Figure 2A** and Methods). These bootstrapping simulations were used to test for cell types with statistically significant differences in mean X-inactivation skew relative to glutamatergic neurons. After multiple hypothesis correction, only microglia differed significantly.

**Figure S9. Summary of the canonical developmental lineage relationships of neocortical cell types.**

Visual representation of the expected human developmental lineage relationships of seven major neocortical cell types (listed on the far right). X inactivation commitment is thought to occur within the first 1 - 2 weeks of development ^6,7,72–74^. Commitment and differentiation of the three primary germ layers (ectoderm; mesoderm and endoderm) is thought to occur during developmental weeks 2 - 3 ^75^. The endoderm lineage does not contribute to any of the neocortical cell types analyzed. Microglia arise from mesoderm-derived yolk-sac myeloid progenitors (Ginhoux and Prinz, 2015), whereas the other neocortical cell types analyzed derive from ectoderm ^48–50,52^. The next major developmental split separates neocortical cell types derived from dorsal telencephalic ventricular neuroepithelium – i.e., glutamatergic neurons, astrocytes, and oligodendrocyte progenitor cells (OPCs) – and those derived from the ganglionic eminences (GE) – i.e., GABAergic neurons derived from the caudal ganglionic eminence (CGE) or medial ganglionic eminence (MGE). CGE- and MGE-derived GABAergic (inhibitory) neurons migrate from their respective GE regions to populate the rest of the brain, including dlPFC. In contrast, local self-renewing populations of radial glia within a particular patch of neocortex give rise to glutamatergic neurons, astrocytes, and OPCs. As their name implies, OPCs (in addition to other biological functions) give rise to oligodendrocytes. It is unclear when the oligodendrocyte lineage (oligodendrocytes and OPCs) diverges from the radial glia progenitors giving rise to glutamatergic neurons and astrocytes. There is evidence that the OPC population in the neocortex (particularly in the adult brain) is partially derived from other brain areas (for example, regions of the GE) ^76^. Microglia and OPCs are both mitotic cell populations in the adult brain, in contrast to the other (post-mitotic) neocortical cell types analyzed.

**Figure S10. Enrichment of differentially expressed X-linked genes when comparing X1- and X2-expressing cells in control donors.**

Using snRNA-seq data from dlPFC (BA46) collected from 30 female control brain donors (i.e, no known large-effect X-linked mutations or brain-related diagnoses) the transcriptome of X1- and X2-expressing dlPFC glutamatergic neurons were compared. Genes with absolute expression changes > 10% and a false discovery rate (FDR) q-value < 0.01 were called as differentially expressed. To avoid false-positive signals (for example from rare cell-cell-doublet events) only genes detected in > 25% of either X1- or X2-expressing glutamatergic neurons (in a given donor) were included. Each point in the figure represents a set of differential expression results for a single donor, with position indicating the proportion of X-linked genes differentially expressed (x-axis) and the proportion of autosomal genes differentially expressed (y-axis). There is significant enrichment of differentially expressed X-linked genes relative to autosomal genes (20-fold enrichment and p-value < 1e-5; accounting for the number of input autosomal and X-linked genes).

**Figure S11. Cell-type resolution expression of *MECP2* and *CDKL5* in snRNA-seq data from dlPFC of 180 donors.**

Using snRNA-seq data collected from dlPFC (BA46) of 180 (female and male) postmortem brain donors ^47^ (including the 68 female brain donors included in other analyses) the normalized expression levels (transcripts per 100K) of *MECP2* (top row) and *CDKL5* (bottom row) in each of seven major dlPFC cell types, and in 18 neuronal subtypes, are summarized as boxplots split by quartile (with outliers shown as points).

**Figure S12. Comparison of *MECP2* mutation effects in selected neuronal and non-neuronal dlPFC cell types.**

**(A to D)** Representation of gene X1/X2 expression ratios (i.e., fold change values) and FDR q-values from differential expression analyses of four selected dlPFC (BA9) cell types from a female brain donor with Rett syndrome (*MECP2* mutation). Autosomal genes are colored in red and X-linked genes are colored in blue. The vertical dashed line represents 10% expression changes, up or down. The horizontal dashed line represents an FDR q-value of 0.01. See also **Figure S11** for *MECP2* expression levels among dlPFC subtypes.

**(E to G)** Comparison of gene X1/X2 expression ratios (i.e., fold change values) for three selected dlPFC cell types relative to signal in glutamatergic neurons (from the same female brain donors with Rett syndrome). In **E**, comparison of gene X1/X2 expression ratios between glutamatergic neurons (x-axis) and GABAergic neurons (y-axis) revealed a correlation (R^2^ = 0.17; p-value < 1e-5) in the genes up or down in cells expressing mutant-*MECP2*, but with the magnitude of these changes tending to be larger (3 - 4 fold; see slope) in glutamatergic neurons. A slope (red solid line) was calculated for this comparison (Deming regression) along with a corresponding 95% confidence interval (red dashed lines). In comparisons between gene X1/X2 expression ratios in glutamatergic neurons and astrocytes (**F**) and oligodendrocytes (**G**) no correlation was observed and effect sizes tended to be smaller (more clearly shown in **A** to **D**).

**Figure S13. Pairwise comparisons between five donors with different Rett-syndrome-causing *MECP2* mutations.**

The same X1/X2 glutamatergic neuron differential expression comparisons (between female donors with Rett syndrome (*MECP2* mutations)) as described in **Figure 3I**, but for all possible pairwise comparisons. All five Rett-donor datasets compared here were generated from motor cortex (BA4).

**Figure S14. Comparison of antibody- and XIPHER-based analysis of *MECP2* mutation cell autonomous transcriptional changes.**

Comparison of gene expression ratios (i.e., fold change values) from two strategies leveraging natural X-inactivation mosaicism to contrast gene expression in mutant- and functional-*MECP2* expressing neocortical glutamatergic neurons from female brain donors with Rett syndrome. The first approach (x-axis), described here, utilized snRNA-seq (e.g., 10x Genomics Chromium; see Methods) + XIPHER to identify and compare mutant- or functional-*MECP2* expressing glutamatergic neurons from Brodmann area 9 (BA9) of the dorsolateral prefrontal cortex. The second approach (y-axis), by Renthal et al. ^54^, utilizes tissue from female Rett donors with MECP2-truncating mutations (MECP2 R255X), antibodies targeting a C-terminal MECP2 epitope, fluorescence-activated cell sorting (FACS), and inDrop-based snRNA-seq ^77^ to compare mutant- or functional-*MECP2* expressing glutamatergic neurons from Brodmann area 17 (BA17) of the visual cortex. Despite many potentially confounding variables – including different donors, *MECP2* mutations, neocortical regions, and snRNA-seq technologies – the resulting gene expression ratios were highly correlated across both approaches (R^2^ = 0.7; p-value < 1e-5). Combined fold-change data from three female Rett donors with MECP2 R255X mutations (described and made publicly available by Renthal et al.) was filtered to include only genes with an FDR q-value < 0.01, but otherwise used directly as provided (y-axis).

**Figure S15. Summary of GSEA analysis of genes downregulated in mutant-*MECP2* or mutant-*CDKL5* expressing glutamatergic neurons**

X1/X2 expression ratios (i.e., between cells expressing mutant- or functional-alleles of *MECP2*/*CDKL5*) – across the five analyzed donors with Rett syndrome (blue) or the two analyzed donors with CDD (green) – were used to rank genes for gene set enrichment analysis (GSEA; see Methods). Gene ontology terms with an enrichment below a significance threshold (FDR q-value < 0.05) among genes downregulated in either the *MECP2* (Rett syndrome) or *CDKL5* (CDD) analysis are shown here. Terms were sorted first by their significance in the *MECP2* analysis, and last by their significance in the *CDKL5* analysis. Terms missing an *MECP2* (blue) or *CDKL5* (green) bar had an FDR q-value = 1 in the corresponding analysis. The vertical solid line corresponds to an FDR q-value of 0.05. The vertical dashed line corresponds to an FDR q-value of 0.01.

**Figure S16. Summary of GSEA analysis of genes upregulated in mutant-*MECP2* or mutant-*CDKL5* expressing glutamatergic neurons**

The same analysis described in **Figure S15** but for genes upregulated in either the *MECP2* (red) or *CDKL5* (orange) analysis.

**Figure S17. Comparison of *CDKL5* mutation effects in selected neuronal and non-neuronal dlPFC cell types.**

**(A to D)** Representation of gene X1/X2 expression ratios (i.e., fold change values) and FDR q-values from differential expression analyses of four selected dlPFC (BA9) cell types from a female brain donor with CDD (*CDKL5* mutation). Autosomal genes are colored in red and X-linked genes are colored in blue. The vertical dashed line represents 10% “fold change” values, up or down. The horizontal dashed line represents an FDR q-value of 0.01. See also **Figure S11** for *CDKL5* expression levels among dlPFC subtypes.

**(E to G)** Comparison of gene X1/X2 expression ratios (i.e., fold change values) for three selected dlPFC cell types relative to signal in glutamatergic neurons (from the same female brain donors with CDD). In **E**, comparison of gene X1/X2 expression ratios between glutamatergic neurons (x-axis) and GABAergic neurons (y-axis) revealed a weak correlation (R^2^ = 0.08; p-value < 0.002) in the genes up or down in cells expressing mutant-*CDKL5* (a slope was only calculated for comparisons with R^2^ ≥ 0.1; see **Figure S12**). In comparisons between gene X1/X2 expression ratios in glutamatergic neurons and astrocytes (**F**) and oligodendrocytes (**G**) no correlation was observed and effect sizes tended to be smaller (more clearly shown in **A** to **D**).

**Figure S18. Comparison of *CDKL5* mutation effects in two dlPFC glutamatergic subtypes.**

Deeper ascertainment of glutamatergic neurons in one female CDD donor allowed for limited glutamatergic neuron subtype comparisons. A UMAP representation of the dlPFC (BA9) glutamatergic neuron subclustering and annotation from this donor is shown in **A**. X1/X2 expression ratios (i.e., between cells expressing mutant- or functional-*CDKL5*) in dlPFC layer 6 intratelencephalic (IT) glutamatergic neurons (**B**) and layer 2/3 IT glutamatergic neurons (**C**) were significantly correlated (R^2^ = 0.33; p-value < 1e-5) but tended to be greater (slope = 3.7) in layer 6 IT glutamatergic neurons (**D**). See also **Figure S11** for *CDKL5* expression levels among dlPFC glutamatergic neuron subtypes.

**Figure S19. Cell-autonomous gene expression effects of *MECP2* and *CDKL5* mutations on a synaptic gene set.**

Estimated fold-change values (X1/X2 log_2_ expression ratios) between glutamatergic neurons expressing either functional or mutant *MECP2* (x-axis) or functional or mutant *CDKL5* (y-axis) are plotted (as in **Figure 4H**). All genes are plotted in grey. Above these points the 273 genes in the GO:0007268 gene set Chemical Synaptic Transmission are plotted in black.

**Figure S20. Heatmap of X-inactivation-linked gene-expression signatures across human brain donors.**

Genes (columns) with significant X1/X2 expression ratios (among neocortical glutamatergic neurons) (FDR q-value < 0.01; >10% change in expression, up or down) in at least two donors diagnosed with either Rett syndrome or CDD (first seven rows) (**Figure 3** and **Figure 4**) or in at least one donor not previously known to have an X-linked mutation (remaining rows; see **Figure 5**) were included in the heatmap. Hierarchical clustering, based on expression patterns among the seven donors diagnosed with either Rett syndrome or CDD, was used to order genes (columns). Rows 8 and 9 correspond to Donor 1 and Donor 2, respectively; two individuals diagnosed with schizophrenia but showing evidence of large-effect X-linked mutations (Donor 1 was confirmed to have a previously unrecognized MECP2 R167W mutation) (**Figure 5**).

## Methods

### XIPHER input data

XIPHER is software we make publicly available (see Data and Code Availability) for inferring X-chromosome haplotypes and the X-inactivation state of individual cells from sc/snRNA-seq data. XIPHER exists in the same space as a variety of methods that have used allele-specific expression in single-cell RNA-seq data to infer X-chromosome phase or X-inactivation state ^42,43,78–80^. XIPHER operates directly on sparse allele-count matrices generated from aligned sc/snRNA-seq BAM files, does not require donor genotypes in advance, and jointly infers variant phase and cellular X-inactivation state using sparse-matrix co-clustering rather than pairwise SNP comparisons. Sparse allele-count matrices can be generated using VarTrix (10x Genomics; https://github.com/10xgenomics/vartrix) or cellSNP-lite ^81^.

Because each cell in an individual with two X chromosomes has activated only one of its two X chromosomes and generally (with the exception of a few “escape” genes) produces RNA transcripts from its active X only, alleles on the same X chromosome tend to be present in RNA transcripts detected in the same cells, whereas alleles on opposite X chromosomes tend to be on RNA transcripts in distinct cells. XIPHER uses this structure to phase heterozygous SNPs into two X-chromosome haplotypes. Because the individual heterozygous SNPs are sparsely ascertained in sc/snRNA-seq data, XIPHER uses these haplotypes to integrate information across hundreds to thousands of heterozygous X-linked SNPs to infer the active X chromosome in individual cells.

We obtained X-chromosome SNPs from gnomAD v4.1.1 ^82^ and restricted analysis to SNPs with minor allele frequency greater than 0.1% across gnomAD samples. Restricting analysis to known population variants helps exclude non-genetic sources of apparent sequence variation (such as RNA-editing events) and greatly reduces the number of sites that must be interrogated. This yielded 1.1 M X-chromosome SNPs, among which a subset will be heterozygous in any one individual.

For each sc/snRNA-seq library, cellSNP-lite was used to count unique molecular identifiers (UMIs) containing the reference or alternate allele at each candidate heterozygous SNP. When available, allelic-count data from multiple sc/snRNA-seq libraries from the same donor were combined, allowing information collected across different experiments and tissues to contribute jointly to variant identification and phasing. XIPHER uses aggregate reference and alternate allele counts in a beta-binomial likelihood comparison, retaining variants with log_10_ odds >2 in favor of heterozygosity. When available, whole-genome sequencing (WGS)-derived genotypes can instead be used upstream to identify informative heterozygous X-linked SNPs, but is not required.

XIPHER represents the resulting data as two sparse variant-by-cell matrices, *R* and *A*, containing reference- and alternate-allele UMI counts, and defines: *D = R - A*. The sign of each entry in *D* indicates which allele predominates, and its magnitude is the difference in their observed counts.

### Joint inference of X-chromosome haplotypes and cellular X-inactivation states

The central challenge is that variant phase and the individual cells’ X-inactivation states are both initially unknown. Nevertheless, each provides information about the other: alleles repeatedly observed on RNA transcripts in the same cells are likely to reside on the same X chromosome; conversely, inferred haplotypes shape the inference of which X is active in each cell. XIPHER estimates the two jointly.

For each heterozygous X-chromosome variant, XIPHER assigns a value of -1 or 1, corresponding to its orientation between the two inferred X-chromosome haplotypes; the vector *p* captures these values for all X-chromosome SNPs. Each cell is also assigned a value of -1 or 1, corresponding to which haplotype is active in that cell; the vector *h* captures these determinations for all cells. The objective is to find the combination of allele-to-haplotype and cell-to-haplotype assignments that is as concordant as possible with the observed allele counts. We formalize this as:

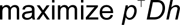

Intuitively, each allele observation contributes positively to this score when the proposed phase of the variant and the proposed X-inactivation state of the cell agree with one another, and negatively when they disagree. Maximizing this score therefore finds the variant and cell assignments most concordant with the observed allele counts.

A brute-force search over every possible assignment of variants and cells would be computationally infeasible. XIPHER instead approaches this problem in two stages. It first obtains a rapid spectral initialization that captures the dominant global structure in the data using singular value decomposition (SVD), and then refines that solution by repeatedly allowing the variant and cell assignments to update one another.

#### Spectral initialization

Because allelic coverage (by snRNA-seq UMIs) varies among variants and cells, XIPHER first normalizes *D* by total reference-plus-alternate coverage, using inverse-square-root weighting ^40,41^. It then applies truncated SVD to identify a dominant coordinated pattern separating alleles and cells into opposing groups. The first two SVD components are converted into candidate allele-to-haplotype (phase) and cell-to-haplotype (active X) determinations, and the one yielding greater concordance with the observed allele counts is used to initialize iterative refinement.

#### Iterative refinement by deterministic annealing

Starting from the SVD initialization, XIPHER alternates between updating *p* (the variant phases) from the current cell assignments and updating *h* (the cells’ X-inactivation determinations) from the current variant phases until the solution stabilizes.

Rather than forcing every variant or cell immediately into one of two discrete states, XIPHER initially allows intermediate values between -1 and 1. Uncertain variant-to-haplotype or cell-to-haplotype inferences can therefore remain closer to zero while high-confidence inferences move toward either extreme. XIPHER progressively sharpens these assignments using deterministic annealing, with increasing inverse-temperature values (β = 2, 4, 8, 16, 32, 64). At each step, the evidence for each variant or cell is normalized by its allelic coverage, and a hyperbolic-tangent transformation converts that evidence to a value between -1 and 1. The solution at each value of β initializes the next.

After the final annealing step, the signs of the resulting values are taken to produce discrete variant-phase assignments.

### Filtering variants for robust X1/X2 inference

Not every heterozygous X-linked SNP is equally informative for identifying the active X chromosome. Discordant allele observations can arise from incomplete X-chromosome silencing, including escape from X-inactivation ^10^, or from technical sources such as ambient RNA ^44^ and mapping error. After the initial haplotype and cell-state solution, XIPHER therefore excludes variants for which >20% of informative allele counts are discordant with the inferred haplotype structure. This filtering is used solely to identify reliable markers of X-chromosome haplotype expression; we make no particular claim about whether their ambiguity is biological (e.g. due to a gene’s escaping from X-inactivation) or technical.

### Assigning individual cells to X1 or X2

Using the retained variants, XIPHER sums the allele counts in each cell supporting the two inferred haplotypes, designated X1 and X2. These labels are arbitrary across donors (they have no particular biological meaning) but consistent across all of the cells from the same donor.

XIPHER uses a beta-binomial model to determine whether the allelic counts in an individual cell provide sufficient evidence that one of the two haplotypes is active. An absolute log_10_ likelihood-ratio threshold of 2 (corresponding to approximately 100:1 relative likelihood) is used as a threshold for confident determination that a cell is X1-active or X2-active.

Cells for which the available allele counts provide insufficient evidence for either haplotype are treated as undetermined. We likewise treat cells with substantial support for both haplotypes as undetermined for the analyses in this study (this can arise, for example, from the co-encapsulation of two cells expressing opposite X-chromosome haplotypes). These cells/doublets are excluded from downstream comparisons that require an X1 or X2 assignment.

### XIPHER outputs

For each cell, XIPHER reports informative UMI counts assigned to X1 and X2 and the resulting X1/X2 classification. These assignments are combined with standard sc/snRNA-seq cell-type annotations to estimate cell-type-specific X1:X2 proportions and to compare gene expression between sets of cells (of the same type) with distinct active X chromosomes.

### Evaluation of heterozygous X-linked SNP discovery and phasing

To critically evaluate the completeness and accuracy of the heterozygous X-linked SNP discovery and phasing aspects of XIPHER analyses, we compared our results against two datasets with known (or partially known) X chromosome phasing (**Figure S1)**.

#### F1 hybrid mouse model

All heterozygous SNPs and their phase orientations (haplotypes) are inherently known for mice resulting from the cross of two divergent inbred parental strains (when whole-genome sequencing (WGS) data is available for both parental strains). To critically evaluate the performance of our sc/snRNA-seq-based phasing strategy (i.e., the first two steps in XIPHER analyses) a female C57BL/6J × WSB/EiJ F1 hybrid mouse was sacrificed at P26, and frontal cortex tissue was extracted via microdissection. The extracted postmortem tissue was flash frozen to better match conditions preceding human snRNA-seq generation. Nuclei were extracted as described for frozen postmortem tissue from human brain donors (described in later sections) and two 10x Genomics Chromium Single Nuclei 3’ v3.1 experiments were processed and sequenced (29,110 nuclei; snRNA-seq reads aligned to GRCm38).

The first two steps of XIPHER analyses were then completed using only the snRNA-seq data. WGS data for the C57BL/6J and WSB/EiJ parental strains was publicly available through the Mouse Genomes Project ^70^ and provided a complete set of heterozygous X-linked SNPs with perfect phase information for the female F1 hybrid mouse, allowing for evaluation of XIPHER heterozygous X-linked SNP discovery and phasing against ground-truth data. SNPs within the Xist locus were excluded due to the expected discordance between DNA-based and expression-based phasing (resulting from the predominant expression of Xist transcripts from the inactive X chromosome).

#### Linked-Reads analysis of a female donor

Linked-Reads (10x Genomics) ^71^ is a molecular, DNA-based strategy for the simultaneous discovery and phasing of heterozygous SNPs. High molecular weight genomic DNA fragments are encapsulated in nanoliter droplets along with droplet-specific tagged primers, allowing for the preparation of libraries for standard short-read WGS while enabling computational inference of long-range phase information. This technology has the advantage of providing phase information for any human individual (i.e., not requiring parental DNA), however, unlike in the mouse F1 hybrid system, not all identified heterozygous SNPs are phased.

Using the standard protocol for 10x Genomics Linked-Reads WGS library preparation from high-molecular-weight DNA, we generated DNA-based X chromosome phase information for a female brain donor. This same donor was processed as part of a batched donor snRNA-seq experiment profiling dlPFC (BA46) from many brain donors (**Figure 2**). To evaluate and represent XIPHER performance in the context of batched donor snRNA-seq experiments (from human postmortem tissue) this same data (consisting of data from 19,967 nuclei) was used when evaluating XIPHER performance. Because the linked-read WGS protocol does not generate complete chromosome-length haplotypes (as in the F1 hybrid mouse model), evaluation of our snRNA-seq-based phasing was made within, but not between, identified haplotype blocks. SNPs within the XIST locus were excluded due to the expected discordance between DNA-based and expression-based phasing (resulting from the predominant expression of XIST transcripts from the inactive X chromosome).

### Nuclei extraction and snRNA-seq data from frozen postmortem tissue from human brain donors

All postmortem tissue from human donors was obtained in collaboration with the Harvard Brain Tissue Resource Center (HBTRC). The HBTRC procedures for informed consent by the donor’s legal next-of-kin and distribution of de-identified post-mortem tissue samples and demographic and clinical data for research purposes are approved by the Mass General Brigham Institutional Review Board. Post-mortem tissue collection followed all applicable state and federal laws and regulations. Federal regulation indicates that the generation of data from de-identified post-mortem specimens does not constitute human participant research that requires institutional review board review.

Frozen sections of the human neocortex, for the requested neocortical region(s) from the requested donors, were dissected by HBTRC staff using the same protocol (regardless of the specific neocortical region sampled): 50 mg of tissue was dissected from the relevant neocortical region of each donor – representing all neocortical layers from the pial surface through layer VI. Tissue sections were sent on dry ice and stored at -80°C until undergoing nuclei extraction and snRNA-seq analysis.

The obtained section of frozen human postmortem tissue (50 mg) was minced, taking care to keep the tissue as cold as possible to minimize RNA degradation (i.e., in a cryostat or using a chilled razor blade and glass slide over dry ice). A combination of chemical and physical dissociation (using chilled buffers, on ice, with the addition of RNase inhibitors) was used to dissociate tissue and lyse cells while preserving nuclei membrane integrity. Physical filtration (20 µm filter) and centrifugation (500g for 10 minutes) were used to remove the majority of cellular debris and enrich nuclei. The most common cellular debris contaminant at this stage is myelin. Myelin fragments encapsulated in snRNA-seq experiments are identifiable by their distinct transcriptional profile; however, additional experimental filtration is also applied (Myelin Removal Beads; Miltenyi Biotec; #130096731). The remaining nuclei suspension was centrifuged and resuspended in 10x cell loading buffer (10x Genomics; Chromium Next GEM Single Cell 3’ Reagent Kit v3.1; #1000268). Nuclei concentration was estimated using a Countess (Thermo Fisher Scientific; Countess Automated Cell Counter) and diluted, as needed, for the 10x Genomics Chromium Single Nuclei 3’ v3.1 protocol, resulting in snRNA-seq sequencing libraries. cDNA amplification was performed using 13 PCR cycles. Raw sequencing reads were aligned to the hg19 reference genome. A full nuclei extraction protocol can be found at https://www.protocols.io/view/village-nuclei-isolation-with-myelin-removal-n2bvj3dxblk5/v2.

### Standard analyses

#### Alignment, cell selection, and generation of digital expression data

An example sc/snRNA-seq alignment protocol, and corresponding scripts, are available at https://github.com/broadinstitute/Drop-seq/blob/master/doc/Drop-seq_Alignment_Cookbook.pdf and https://github.com/broadinstitute/Drop-seq/blob/master/src/scripts/Drop-seq_alignment.sh. The resulting aligned BAM files, containing 10x Genomics fields for cellular (XC) and molecular (XM; UMI) barcodes, were used for the standard sc/snRNA-seq workflow described below and to generate the allele-count matrices used as input to XIPHER (as described above).

Because the majority of single-cell libraries in a sc/snRNA-seq experiment consist of beads encapsulated without a cell or encapsulated with cellular debris it is necessary, before downstream analyses, to identify cell barcodes corresponding to beads successfully encapsulated with a cell (or nucleus). Aligned BAMs from sc/snRNA-seq experiments were used to generate three metrics for each cell barcode in the experiment: the number of detected transcripts (UMI), the percent of transcripts from ribosomal or mitochondrial (ribo-mito) RNA, and the percent of transcripts aligning to introns. For all sc/snRNA-seq experiments, except in instances of exceptionally poor tissue RNA quality (which were flagged for exclusion), true single-cell libraries typically have > 500 transcripts (UMI). Libraries with > 5% of their transcripts (UMIs) from ribo-mito RNA were excluded. In snRNA-seq experiments, libraries were filtered to only include those with > 50% of their transcripts aligning to introns. This is a useful metric in single-nucleus experiments because true single-nucleus libraries were consistently above this threshold, while empty droplets, whose signal arises predominantly from ambient (i.e., “cell-free”) transcripts, were excluded. Note that when processing scRNA-seq data (i.e., the two scRNA-seq datasets from female glioblastoma patients) percent intronic filtering was excluded in the cell-selection process. The identified cell barcodes meeting these three criteria typically 5,000 - 15,000 cells per 10x Genomics Chromium reaction) were used, in conjunction with the aligned sn/scRNA-seq BAM, to generate digital gene expression (DGE) files for each experiment: a matrix with genes as rows, cell barcodes as columns, and values indicating integer transcript (UMI) counts.

In data from batched donor snRNA-seq experiments, the computational assignment of donors (i.e., the set of single-cell libraries with an unambiguous assignment to a single donor) was used to further refine the set of selected single-cell libraries (by taking the intersect with the selected cell barcodes identified as described above).

#### Doublet Finder

Detection of cell-cell doublets was performed using a two-step process based on a modification of the R package DoubletFinder ^83^. DoubletFinder implements a nearest-neighbors approach to doublet detection. First, artificial doublets are simulated from input single-cell data and are co-clustered with true libraries. True doublet libraries are identified by their relative fraction of artificial doublet nearest-neighbors in gene expression space. In our workflow, this process is run twice, once with high stringency to identify and remove clear doublets, and again with a lower threshold to identify remaining, subtler doublet libraries. Because doublet libraries are initially categorized as true libraries in the nearest-neighbor search, we found this two-step process improves the sensitivity of doublet detection. We also utilized the transcriptional similarity (as measured by the Euclidean distance in gene-expression PCA space) to identify artificial doublets generated by sampling two cells of the same type. Such artificial “homotypic doublets” are readily identified in most DoubletFinder runs as the subset of artificial doublets in the lower peak of the resulting bimodal distribution (of component-cell distances). The exclusion of artificial doublets with high similarity (low Euclidean distances) between their component cells made it possible to exclude these homotypic doublets – further improving the sensitivity and accuracy of DoubletFinder.

In data from batched donor snRNA-seq experiments, an alternative doublet detection strategy – identification of single-cell libraries expressing SNPs associated with two donors – was used in conjunction with the above gene-expression-based strategy. Because these two strategies have complementary strengths (gene-expression-based doublet detection identifies heterotypic doublets, but misses homotypic doublets; SNP-expression-based doublet detection identifies homotypic doublets from different donors but misses heterotypic doublets from the same donor) they are expected to identify (and remove) nearly all cell-cell doublets present in a single-cell dataset.

#### Clustering and cell-type assignments

After cell selection, DGE generation, and doublet filtering, initial annotation of human neocortical snRNA-seq datasets made use of a supervised cell-type classification approach. The tool, scPred (R package version 1.9.2) ^84^, first uses annotated sc/snRNA-seq data (a DGE matrix along with user-provided annotations for each cell in the DGE) to generate models – by using a support vector machine to identify a low-dimension expression space separating the cells of each annotated type – distinguishing each annotation based on their gene expression profiles. Subsequently, provided corresponding cell types are present, new single-cell data can be provided and, using the developed scPred models, can be probabilistically assigned to a given annotation. This approach has the advantage of improving the speed and consistency of cell-type assignments across experiments. The models used for neocortical datasets were trained on the DGE from a donor-batch experiment in dlPFC (BA46), which was annotated as follows. Nuclei with fewer than 400 detected genes and 100 detected transcripts were removed from the batch DGE. After expression normalization and variable gene selection, the DGE was processed through an initial clustering analysis using independent component analysis (ICA), as previously described, using the fastICA package in R ^85^. This analysis produced clustering solutions representing seven major cell types – astrocytes, endothelial cells, GABAergic neurons, glutamatergic neurons, microglia, oligodendrocytes, OPCs – that could be identified based on the expression of canonical marker genes. The neuronal subtypes in this dataset included glutamatergic neuron subtypes of distinct cortical layers (and with distinct intratelencephalic (IT), extratelencephalic (ET), corticothalamic (CT), and near-projecting (NP) projection patterns), as well as the four cardinal GABAergic neuron subtypes arising from the caudal (CGE: LAMP5+, VIP+) and medial (MGE: PVALB+, SST+) ganglionic eminences.

In all human neocortex snRNA-seq experiments these supervised cell type classifications were used in conjunction with unsupervised clustering to ensure the cell type heterogeneity in each dataset was adequately captured (e.g., confirming that no unexpected cell types or clusters were identified) and confirming that the models used worked robustly in each new donor and brain region analyzed (e.g., ensuring a high proportion of each cluster was annotated by scPred using the models described above). This process was completed using the Seurat R package following recommended variable gene selection (the top 10,000 most highly variable genes were included) and gene expression normalization (sctransform), principal component analysis (PCA) (60 principal components were used in global clustering; 20 - 30 were used in clustering glutamatergic and GABAergic neuronal subtypes), and clustering (Leiden algorithm for nearest neighbor clustering in reduced dimension PCA space).

### snRNA-seq and XIPHER analysis of the dlPFC of a female human brain donor

The snRNA-seq human dataset used to demonstrate XIPHER analysis was collected from postmortem dlPFC (BA46) tissue from a 76-year-old female human brain donor. This individual was not annotated as having any X-linked or brain-related diagnosis (i.e., considered a “control” donor). Nuclei extraction, snRNA-seq library generation and alignment, unsupervised cell clustering, and supervised cell-type annotation were completed as described above. Clusters corresponding to GABAergic neurons (CGE- and MGE-derived), glutamatergic neurons, astrocytes, oligodendrocytes, and oligodendrocyte progenitor cells (OPCs; also known as polydendrocytes), and microglia were identified. Cells annotated as endothelia were also identified, but were poorly represented in this donor (and in other human single-nuclei experiments) and were excluded in this and other analyses.

XIPHER analyses were conducted using the snRNA-seq data from this donor as described in earlier sections. Briefly, the aligned BAM containing data from the snRNA-seq experiment in this donor (13,168 nuclei) was used to identify heterozygous X-linked SNPs. A subset of these SNPs was successfully phased to construct X1/X2 haplotypes (11,033 phased X-linked heterozygous SNPs) corresponding to this donor’s X1 and X2 X chromosomes. Transcripts (UMIs) overlapping phased SNPs corresponding to these two haplotypes were used to identify (in 92% of cells) the active-X chromosome, with a high degree of confidence (absolute log_10_ likelihood ratio ≥2). The cell type annotations derived from standard sc/snRNA-seq analyses in this donor, in conjunction with the X1/X2 inference from XIPHER analyses, were used to estimate the active-X proportions for each of the seven major neocortical cell types observed in this donor. The number of sampled X1/X2 cells of each type was used to generate 95% confidence intervals (binomial model) for these estimates. As described in more detail in a later section, differential expression analyses were also conducted between X1/X2 expressing glutamatergic neurons in this donor.

### Evaluation of single-cell active-X inference in scRNA-seq data from two female glioblastoma patients

To critically evaluate our active-X inference strategy, we applied XIPHER to available scRNA-seq data from two female glioblastoma patients ^45^. Single-cell cancer datasets enable a strong test of the approach: because cancer arises clonally from a single cell, the numerous cancerous cells should be found to have inactivated the same X-chromosome haplotype, while non-cancerous cells should include both X-inactivation outcomes. Unaligned BAMs from scRNA-seq experiments in two female glioblastoma patients (MGH115 and MGH124) were provided by the Suva Lab and processed through our standard single-cell analysis workflow as described in earlier sections. The snRNA-seq datasets from both donors were clustered together in Seurat and marker genes described in the original glioblastoma publication were used to identify cancerous and immune cell types (**Figure 1H** and **Figure S3**). Using the same parameters described for human snRNA-seq datasets, we ran scRNA-seq-based SNP discovery and XIPHER analyses, independently for each donor, to arrive at high-confidence (absolute log_10_ likelihood ratio ≥2) active-X inferences. For consistency in visualization and discussion of relevant active-X proportions across donors, X1 was defined as the X chromosome expressed among cancer cells in both patients. The proportion of cells assigned X2 among cancer cells in each donor was used to estimate the XIPHER error rate in these two analyses (0.5% in Patient 1, and 1% in Patient 2). This error rate also includes any misassigned non-cancer cells. Note that XIPHER performed well even in Patient 2 where the total number of input cells was limited (2,234 cells passing scRNA-seq quality metrics) and global X-inactivation skew was pronounced.

### snRNA-seq analysis of dlPFC of 68 female brain donors

The experimental and computational methods described in this section were adapted from those described by Ling et al. (2024) ^47^.

### XIPHER analyses in snRNA-seq analysis of dlPFC of 68 female brain donors

XIPHER analyses were applied to the subset of female individuals included in the snRNA-seq datasets described above. Because the experiment utilized a batched-donor setup, all aligned snRNA-seq BAM files were split by donor using the cell barcodes (annotated in the “XC” field in 10x Genomics sc/snRNA-seq BAM files) confidently assigned to a single donor. All available sc/snRNA-seq data was combined for donors represented in multiple experiments. These donor-specific BAM files were processed to generate allele-count matrices, which were then used as input to XIPHER. The snRNA-seq BAM files were used to discover heterozygous X-linked SNPs in each female individual, and single-cell resolution co-expression patterns were used to phase SNPs.

As in all XIPHER analyses, individuals lacking expected X-linked heterozygosity were flagged. Flagged individuals with low levels of XIST expression (i.e., below 25 transcripts per 100K) were considered likely female/male donor swaps. Flagged individuals with high levels of XIST expression might represent examples of extreme (>95:5) X-inactivation skew. Among the 68 female individuals analyzed one such donor fit this pattern. Whole-genome sequencing data was collected to identify a large set of heterozygous X-linked SNPs and XIPHER analysis was rerun. This analysis indicated that all analyzed dlPFC (BA46) cell types in this donor, apart from microglia, exhibited extreme (>95:5) X-inactivation skew (**Figure 2** and **Figure S4**). All other donors could be analyzed using solely the heterozygous X-linked SNPs identified using the snRNA-seq data.

#### Evaluating XIPHER performance as a function of sampling depth (by donor)

To assess the relationship between the number of nuclei sampled in an snRNA-seq experiment and XIPHER performance we compared the number of single-cell libraries (generated from nuclei extracted from frozen postmortem tissue in these experiments) passing standard sc/snRNA-seq quality and clustering metrics and the number of heterozygous X-linked SNPs successfully phased (**Figure S2A**) and also the number of heterozygous X-linked SNPs successfully phased and the proportion of single-cell libraries with confident X1/X2 assignments (**Figure S2B-C**). We found that 5,000 - 10,000 nuclei (the range expected from a single 10x Genomics experiment) typically allowed for the phasing of 1,500 SNPs or more and concurrently robust X1/X2 inference among single cells. We expect these performance metrics to improve in the context of single-donor experiments, where all RNA transcripts (not just those in single-cell libraries confidently assigned to a particular donor) can be used in the initial SNP discovery step of XIPHER. XIPHER performance was higher among neurons which tended to have large sc/snRNA-seq libraries.

### Characterizing X-inactivation mosaicism in dlPFC cell types

Cell-type annotations and XIPHER X1/X2 inferences for individual cells in each donor were combined, as described above for the dlPFC (BA46) dataset from a single control female donor, to identify the active-X proportions for each donor-cell-type combination. The sections below describe analyses using this dataset.

#### X-inactivation skew distributions of dlPFC cell types (across female donors)

The measurement of cell-type-specific active-X proportions in 68 individuals results in a distribution of active-X proportions for each cell type in dlPFC (BA46). The designation of the two X chromosomes as X1 or X2 is not, in this case, meaningful across donors as we did not have access to parental genotype information, nor were there any meaningful distinguishing characteristics (such as large-effect X-linked mutations; see **Figure 3,4**) (note, however, that X1/X2 is meaningful across cell types within a particular donor). Thus, depending on the particular analyses (i) X1/X2 designation was arbitrary within each donor (the default method when not specified otherwise), (ii) X1 was defined as the more frequently expressed X chromosome (see **Figure 2A**), or (iii) the divergence in the X1/X2 proportions from 50:50 was used (i.e., X-inactivation skew), obviating the need for X1/X2 specification. Generally, X-inactivation skew metrics were used when restricting analyses to a single cell type (as in the following analysis).

X-inactivation skew values – which range from 0 (X1/X2 present in equal, 50:50, proportions) to 0.5 (all cells expressing the same X chromosome, or 100:0) – were calculated for each donor-cell-type and the distribution of skew values plotted and analyzed. The number of cells sampled for a donor-cell-type combination allowed for the calculation of 95% confidence intervals (binomial model) to account for the noise introduced by limited cell sampling. However, we also wanted to account for the sampling noise introduced by the limited sampling of female individuals (i.e., measurement in 68 female individuals). To do this we implement a bootstrapping approach. This analysis was conducted for each individual cell type using data from all donors with at least 20 X1/X2 cells sampled. In each iteration (for a particular dlPFC cell type), 68 donors were randomly selected, with replacement. For each donor, an X-inactivation skew value was drawn from the binomial probability distribution of the estimated X-inactivation skew (based on sampling depth). This permutation of donors with probabilistically drawn X-inactivation skew estimates – generated in 10,000 iterations – was used to determine, for each dlPFC cell type, the 95% confidence interval for the percentage of donors in the female human population falling into distinct binnings of X-inactivation skew: < 60:40, ≥ 70:30, and ≥ 80:20 (**Figure S5**).

#### Active-X proportion correlation analyses between dlPFC cell types (across female donors)

In addition to analyzing the X-inactivation skew distribution (across 68 female individuals) for each dlPFC cell type independently, we also utilized the measurement of active-X proportions of multiple cell types in each donor to explore the correlation structure between distinct cell types and developmental cell lineages. In the simplest version of these analyses, we compared – in scatterplots and by calculating correlation values (Pearson R^2^) – all possible pairwise combinations of dlPFC cell types. In these plots, error bars (horizontal and vertical lines associated with each point estimate) represent the 95% confidence interval again based on the sampling depth for each donor-cell-type combination (axis indicates cell type; each point presents data from a single donor). In these analyses, we utilized random designation of X1/X2 for each donor (as opposed to calculating an X-inactivation skew measurement) to best visualize and quantify the correlation between cell types. To account for cell-sampling noise, we also applied a correction for attenuation to the estimated correlations, as described below.

To quantify the uncertainty in estimating population-level correlations between cell types from a sample of 68 female individuals, we used bootstrap resampling. For each cell-type comparison, 68 female donors were sampled, with replacement, and a corrected Pearson R^2^ value was calculated. This was repeated 10,000 times, for each cell-type combination, to arrive at a distribution of correlation values. These distributions were used to obtain 95% confidence intervals for the corresponding population-level R^2^ estimates.

#### Correction of active-X proportion correlations for cell-sampling noise

Estimates of active-X proportions are subject to sampling noise because only a subset of each donor’s cells is analyzed. This noise can reduce measured correlations between cell types: independent sampling errors increase the observed variance of active-X proportions across donors without increasing the covariance between cell types. To account for this effect, we applied a correction for attenuation ^86,87^.

For each donor and cell type, we modeled the number of X1-active cells sampled as a binomial random variable. If the underlying proportion of X1-active cells is *p* and the number of cells sampled is *n*, the expected sampling variance of the observed proportion is *p*(1 − *p*) / *n*. We estimated this variance using the observed active-X proportion and averaged these estimates across donors to obtain *E_A_* and *E_B_*, the contributions of cell-sampling noise to the observed variances for two cell types (denoted *A* and *B*). We denote these observed variances across donors as *V_A_* and *V_B_*, respectively.

Because sampling errors are assumed to be independent between cell types, they increase the observed variances but not the covariance. We therefore corrected the observed squared Pearson correlation (R²) as follows:

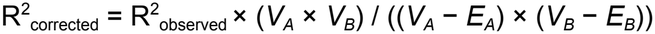

This correction aims to estimate the R^2^ between the underlying active-X proportions of two cell types, accounting for the attenuation introduced by sampling finite numbers of cells per donor.

To evaluate the effectiveness of this correction, we empirically tested whether it reduced the dependence of correlation estimates on cell-sampling depth. We randomly downsampled astrocyte X1/X2 observations in each of 68 donors, retaining 10 - 90% of observations in increments of 10%. At each sampling depth, we repeated the downsampling 10,000 times, calculating the squared Pearson correlation (R²) between astrocyte and glutamatergic-neuron active-X proportions across donors, both before and after applying the correction (**Figure S6**).

Uncertainty arising from sampling individuals from the broader population was evaluated separately using bootstrap resampling, as described above.

#### Differential expression analyses between X1/X2 in 30 female control donors

Using the same dataset described in the previous section – i.e., cell type annotations and X1/X2 calls for each cell in snRNA-seq data from female individuals – we compared, using differential expression analyses, the gene expression within X1 and X2 cells for each donor-cell-type combination. We initially limited this analysis to 30 control donors (i.e., individuals in the 68 female donor set without any X-linked or brain-related diagnoses).

Differential expression was conducted using a non-parametric Wilcoxon rank sum test (implemented in the Seurat R package). For each donor, for each of seven major dlPFC cell types – GABAergic neurons (CGE- and MGE-derived), glutamatergic neurons, astrocytes, oligodendrocytes, OPCs, and microglia – cells expressing X1 or X2 were compared. Only donor-cell-type combinations with at least 100 X1 and 100 X2 cells were included. To mitigate the influence of any remaining doublets or cell debris, and to prioritize well-powered analyses, genes that were not detected in at least 25% of X1 or X2 cells were excluded. It is also possible, in cell types with significant transcriptional heterogeneity (for example, glutamatergic neurons), that transcriptional differences between X1/X2 proportions could serve as proxies for subtype differences if the X1/X2 proportions differ among these subtypes. To address this potential source of noise, neuronal subtypes were annotated using scPred models for glutamatergic or GABAergic neuron subtypes and the X1/X2 composition of each subtype was downsampled so that the active-X proportions were the same across all subtypes while retaining as many total cells as possible. Because active-X proportions are typically very similar among neuronal subtypes this downsampling reduced the available number of cells (in any given analysis) by < 5% while addressing potential spurious differential expression signal arising due to neuronal subtype-specific gene expression.

The result for each differential expression analysis is a “fold-change value” (which we refer to as the X1/X2 expression ratio) and p-value for each gene. From these values, we calculated a log_2_ X1/X2 expression ratio and false discovery rate (FDR) q-values (using the qvalue R package). We also annotated each gene as X-linked or autosomal.

### Generation of snRNA-seq data from donors Rett syndrome

#### Resequencing of the MECP2 gene and selection of donors with Rett syndrome

Cerebellum was obtained from the McLean brain bank and genomic DNA was extracted from each (DNeasy Blood & Tissue Kit; Qiagen). Primers were designed for PCR amplification and Sanger sequencing of exons 3 - 4 of the MECP2 gene; these two exons encode the two functional domains of MECP2 (methyl-binding domain and transcriptional repressive domain), account for the majority of RTT-causing MECP2 mutations, and were thus the focus of our analyses.

Specifically, the forward and reverse primers AGTCCCTTGAAGTGCGACTC and CTGTAGACGGGGCACTGATG, respectively, were designed to PCR amplify exons 3 - 4 of the MECP2 gene. Primers designed for partially redundant Sanger sequencing of exon 3 (CTTGTTCTGCAGACTGGCATGTTC, CACCCTGGGCACATACATTTTCCT) and exon 4 (CAGGCAGTGTGACTCTCGTTCA, TCAGAGGGTGTGCAGGTGAAAAG, TGGTGAAGCCCCTGCTGGT) were used to identify point mutations in 8 of the 10 RTT donors analyzed. These included two missense mutations impacting the methyl-binding domain (MBD), three missense mutations impacting the transcriptional repressive domain (TRD), and three nonsense mutations resulting in complete or partial truncation of the TRD. Of these ten mutations, four are so-called “hotspot” mutations (eight mutations account for > 60% of all MECP2 mutations identified in individuals with RTT). We selected five individuals with RTT to represent mutations in both functional domains and of both missense and nonsense types (**Figure 3H**).

#### snRNA-seq experiments in the motor cortex from five female donors with Rett syndrome (Drop-seq)

We obtained 50 mg of frozen postmortem motor cortex tissue (BA4) for each of the five selected RTT donors. As described in previous sections, tissue sections were sampled to represent all neocortical layers from the pial surface through layer VI. Nuclei suspensions were created using the protocols optimized for frozen postmortem tissue (as described in earlier sections). These nuclei suspensions were processed using the Drop-seq protocol, as previously described ^88^, to generate snRNA-seq libraries. The standard single-cell analysis pipeline described in earlier sections was used, with the cell-selection threshold for the number of transcripts (UMIs) per cell lowered from 500 to 200 to account for the smaller libraries generated by Drop-seq compared to the 10x Genomics Chromium Single Nuclei 3’ v3.1 protocol. XIPHER was applied as described earlier with all of the same parameters. In snRNA-seq data from three of the five individuals with RTT, we observed transcripts overlapping the annotated MECP2 mutation and were thus able to directly determine the phase of the mutant allele. For the remaining two RTT donors, we did not observe sufficient transcripts overlapping the *MECP2* mutations to determine their phase directly. However, the high degree of correlation in gene-expression mosaicism signatures across RTT donors (**Figure S13**) made it possible to infer the mutation phase in these two donors. Among the three donors with direct phase evidence, the correlation-based method of phasing was in agreement. In each RTT donor, the X chromosome harboring the mutant *MECP2* allele was designated X1.

#### Sampling of dlPFC in a donor with Rett syndrome

To generate a matched dataset for comparison with the two CDD donor datasets (described in the next section), we also obtained dlPFC (BA9) tissue from one RTT donor (MECP2 P101T mutation) and generated snRNA-seq data using the 10x Genomics Chromium Single Nuclei 3’ v3.1 protocol. Standard single-cell analyses and XIPHER analyses were completed as described in earlier sections.

### Generation of snRNA-seq data from two female individuals with CDD

Harvard Brain Tissue Resource Center (HBTRC), in collaboration with the International Foundation for CDKL5 Research, has frozen postmortem tissue from four female individuals diagnosed with CDD. We conducted pilot snRNA-seq in dlPFC (BA9) from each of these donors using the 10x Genomics Chromium Single Nuclei 3’ v3.1 protocol and standard single-cell and XIPHER analyses (as described in earlier sections). We found that one of these donors had a significant underrepresentation of neuronal populations and generally low-quality snRNA-seq libraries, while another donor exhibited extreme (> 95:5) X-inactivation skew not amenable to X-inactivation mosaicism analyses. These patterns were also observed in the motor cortex (BA4), hippocampus, and caudate tissue from these two donors; so, they were excluded from future analyses. The remaining two donors both exhibited (in dlPFC) pronounced (75:25 and 80:20) X-inactivation skew, but XIPHER analyses performed well in both cases. Tissue quality and cell-type composition were also within the typical range. Two additional snRNA-seq experiments were conducted using the 10x Genomics Chromium Single Nuclei 3’ v3.1 protocol, for each of these two donors. Clinical genetic testing identified a deletion overlapping *CDKL5* exons 2 and 3 in one CDD donor and a frameshift mutation in exon 12 in the other. In snRNA-seq data from the donor with the exon 2 - 3 deletion, we observed a dearth of transcripts aligning to the deleted region in cells expressing one of the X chromosomes, but not in cells expressing the other, allowing us to directly infer the phase of the deletion. Although we could not directly determine the phase of the exon 12 frameshift from snRNA-seq data, the strong correlation in gene-expression mosaicism signatures between the two CDD donors (**Figure 4G**) allowed us to infer its phase relative to the first donor. In each CDD donor, the X chromosome carrying the mutant *CDKL5* allele was designated X1.

### Differential expression analyses between X1/X2-expressing cells in donors with RTT or CDD

Differential expression analyses in donors with large-effect X-linked mutations (*MECP2*; *CDKL5*) were conducted in the same way as in control donors (see earlier section). Briefly, an individual’s X1- or X2-expressing cells, of a particular cell type, were compared to generate differential expression log_2_ X1/X2 expression ratios and FDR q-values for each gene. In Drop-seq data only genes detected in at least 10% of X1- or X2-expressing cells were included (compared to the 25% thresholds used in data from the 10x Genomics Chromium Single Nuclei 3’ v3.1 protocol; to account for the lower detection rate of genes in Drop-seq data). Because, for each RTT and CDD donor, the cells annotated as X1 harbor the MECP2 or CDKL5 mutant allele (respectively), X1/X2 expression ratios > 1 (or, log_2_ X1/X2 expression ratios > 0) indicate greater detection in cells expressing the mutant allele (i.e., “upregulation” in cells expressing the mutant allele).

Results from these differential expression analyses of RTT and CDD donors – specifically, estimated log_2_ fold-change (i.e., log_2_ X1/X2 expression ratio) and log_2_ fold-change standard error – were also used as input for transcriptome-wide analysis of differential expression (TRADE) ^60^ to estimate a transcriptome-wide impact (TWI) score for mutations in each of six major neocortical cell types. This approach has the advantage of drastically reducing the impact of statistical power (e.g., from different depths of sampling between cell types), and better representing the underlying effect of biological perturbations – in this case the cell-autonomous effects of *MECP2* and *CDKL5* mutations.

### Gene set enrichment analysis

To aid in the interpretation of differential expression results in donors with *MECP2* or *CDKL5* mutations, by identifying potentially impacted biological themes and pathways, we conducted gene set enrichment analysis (GSEA) ^55^. To avoid setting arbitrary cutoffs of up- or downregulated genes we implemented the GSEAPreranked variant which accepts an input list of genes sorted (ranked) by their differential expression values. We utilized the 2023 gene ontology (GO) gene sets for biological processes ^89^. The input gene ranks were determined by averaging the differential expression results (log_2_ X1/X2 expression ratios) across the five RTT donors or across the two CDD donors. In figures and analyses, only GO terms with an FDR q-value < 0.05 in either the MECP2 or CDKL5 analyses (or both) were included (**Figure S15 and S16**).

### Screening for functional gene-expression mosaicism in dlPFC from 38 female donors with Schizophrenia

Based on insights from X1/X2 comparisons in 30 control donors and in seven donors with large-effect X-linked mutations resulting in functional mosaicism (five donors with RTT-causing *MECP2* mutations, two with CDD-causing *CDKL5* mutations) we sought to screen, using dlPFC (BA46) snRNA-seq from 38 female individuals diagnosed with schizophrenia, for gene-expression mosaicism signatures consistent with previously unrecognized (in these donors) X-linked mutations. Because each of these donors was sampled to different degrees, we sought a metric that would be minimally influenced by the total number of differentially expressed genes (which we would expect to correlate positively with deeper snRNA-seq sampling). In donors lacking large-effect X-linked mutations, differential expression between X1- and X2-expressing cells was enriched among X-linked genes (likely due to cis-acting regulatory differences between X1 and X2). In contrast, in donors with large-effect X-linked mutations, similar fractions of autosomal and X-linked genes were differentially expressed (consistent with trans-acting effects of mutant protein products). We therefore use the ratio of the fraction of tested autosomal genes that are differentially expressed to the fraction of tested X-linked genes that are differentially expressed (which we call ratio^AX^) when interpreting X1/X2 differential expression results. The ratio^AX^ was close to zero in analyses of brain tissue from control donors and close to one in donors affected by Rett syndrome or CDD. Thus, when screening female individuals diagnosed with schizophrenia we looked for donors with ratio^AX^ values consistent with the presence of an X-linked mutation (0.9 - 1.3) rather than the distribution observed in controls (0.00 - 0.02). Using this approach we identified two such individuals and confirmed that both exhibited hundreds to thousands of differentially expressed autosomal genes (**Figure 5**).

