## Supplemental Figures for "Human X-inactivation mosaicism reveals the cell-autonomous effects of X-linked mutations"

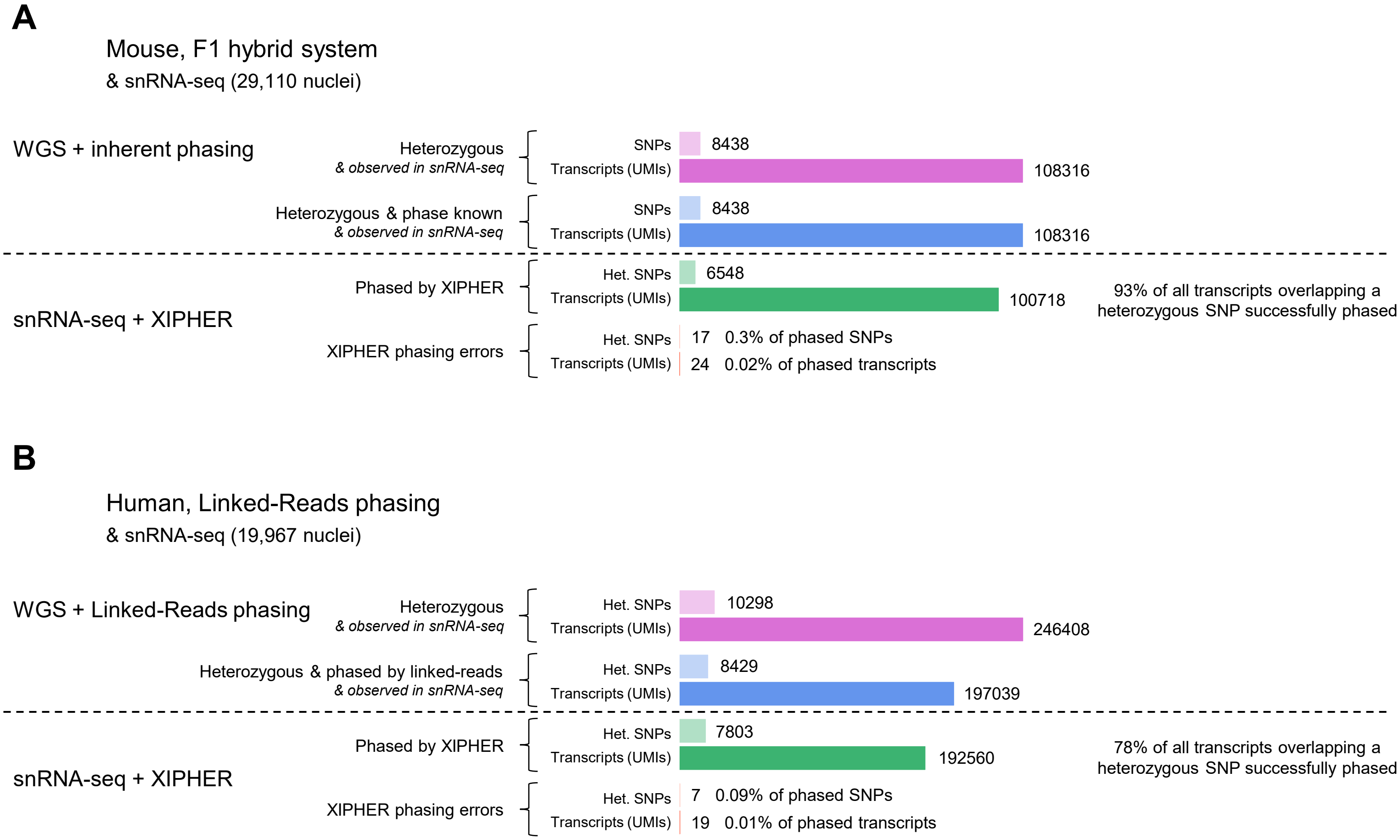

A
Mouse, F1 hybrid system
& snRNA-seq (29,110 nuclei)
WGS + inherent phasing
Heterozygous
& observed in snRNA-seq
SNPs 8438
Transcripts (UMIs) 108316
Heterozygous & phase known
& observed in snRNA-seq
SNPs 8438
Transcripts (UMIs) 108316
snRNA-seq + XIPHER
Phased by XIPHER
Het. SNPs 6548
Transcripts (UMIs) 100718
93% of all transcripts overlapping a heterozygous SNP successfully phased
XIPHER phasing errors
Het. SNPs 17 0.3% of phased SNPs
Transcripts (UMIs) 24 0.02% of phased transcripts
B
Human, Linked-Reads phasing
& snRNA-seq (19,967 nuclei)
WGS + Linked-Reads phasing
Heterozygous
& observed in snRNA-seq
Het. SNPs 10298
Transcripts (UMIs) 246408
Heterozygous & phased by linked-reads
& observed in snRNA-seq
Het. SNPs 8429
Transcripts (UMIs) 197039
snRNA-seq + XIPHER
Phased by XIPHER
Het. SNPs 7803
Transcripts (UMIs) 192560
78% of all transcripts overlapping a heterozygous SNP successfully phased
XIPHER phasing errors
Het. SNPs 7 0.09% of phased SNPs
Transcripts (UMIs) 19 0.01% of phased transcripts


Figure S1

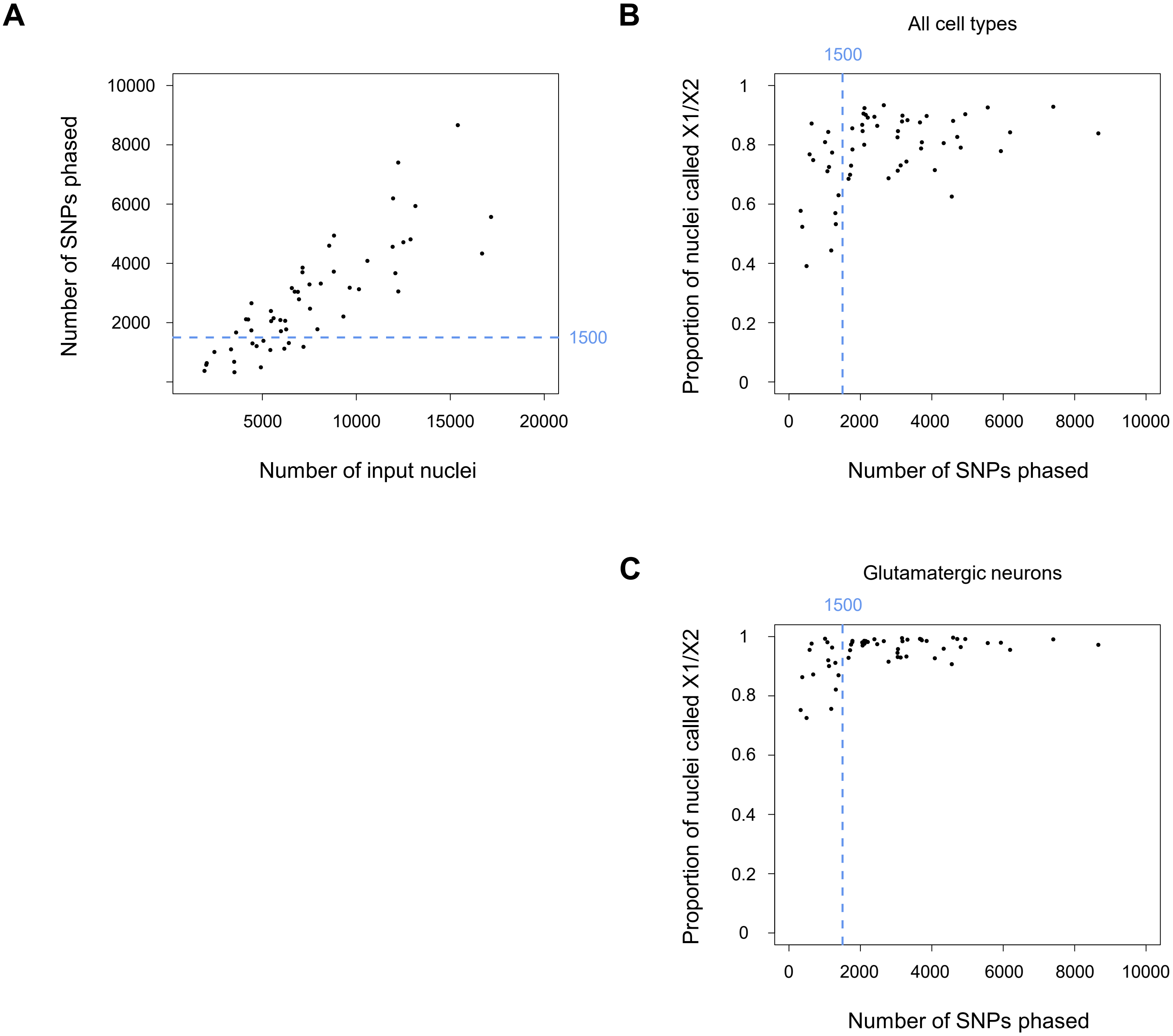

A
Number of SNPs phased
10000
8000
6000
4000
2000
1500
5000
10000
15000
20000
Number of input nuclei
B
All cell types
1500
Proportion of nuclei called X1/X2
1
0.8
0.6
0.4
0.2
0
0
2000
4000
6000
8000
10000
Number of SNPs phased
C
Glutamatergic neurons
1500
Proportion of nuclei called X1/X2
1
0.8
0.6
0.4
0.2
0
0
2000
4000
6000
8000
10000
Number of SNPs phased


Figure S2

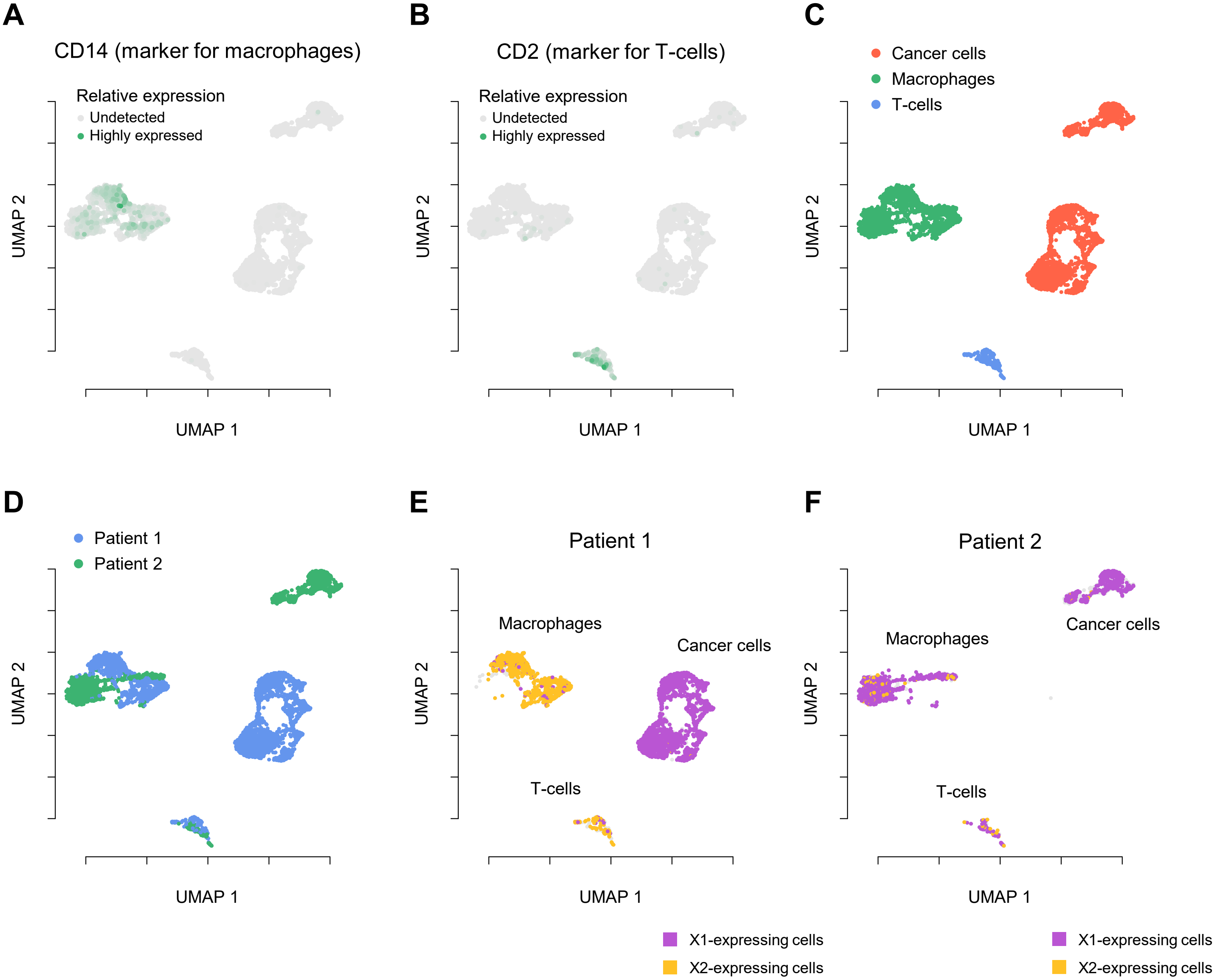

A
CD14 (marker for macrophages)
Relative expression
Undetected
Highly expressed
UMAP 2
UMAP 1
B
CD2 (marker for T-cells)
Relative expression
Undetected
Highly expressed
UMAP 2
UMAP 1
C
Cancer cells
Macrophages
T-cells
UMAP 2
UMAP 1
D
Patient 1
Patient 2
UMAP 2
UMAP 1
E
Patient 1
Macrophages
Cancer cells
T-cells
UMAP 2
UMAP 1
X1-expressing cells
X2-expressing cells
F
Patient 2
Macrophages
Cancer cells
T-cells
UMAP 2
UMAP 1
X1-expressing cells
X2-expressing cells


Figure S3

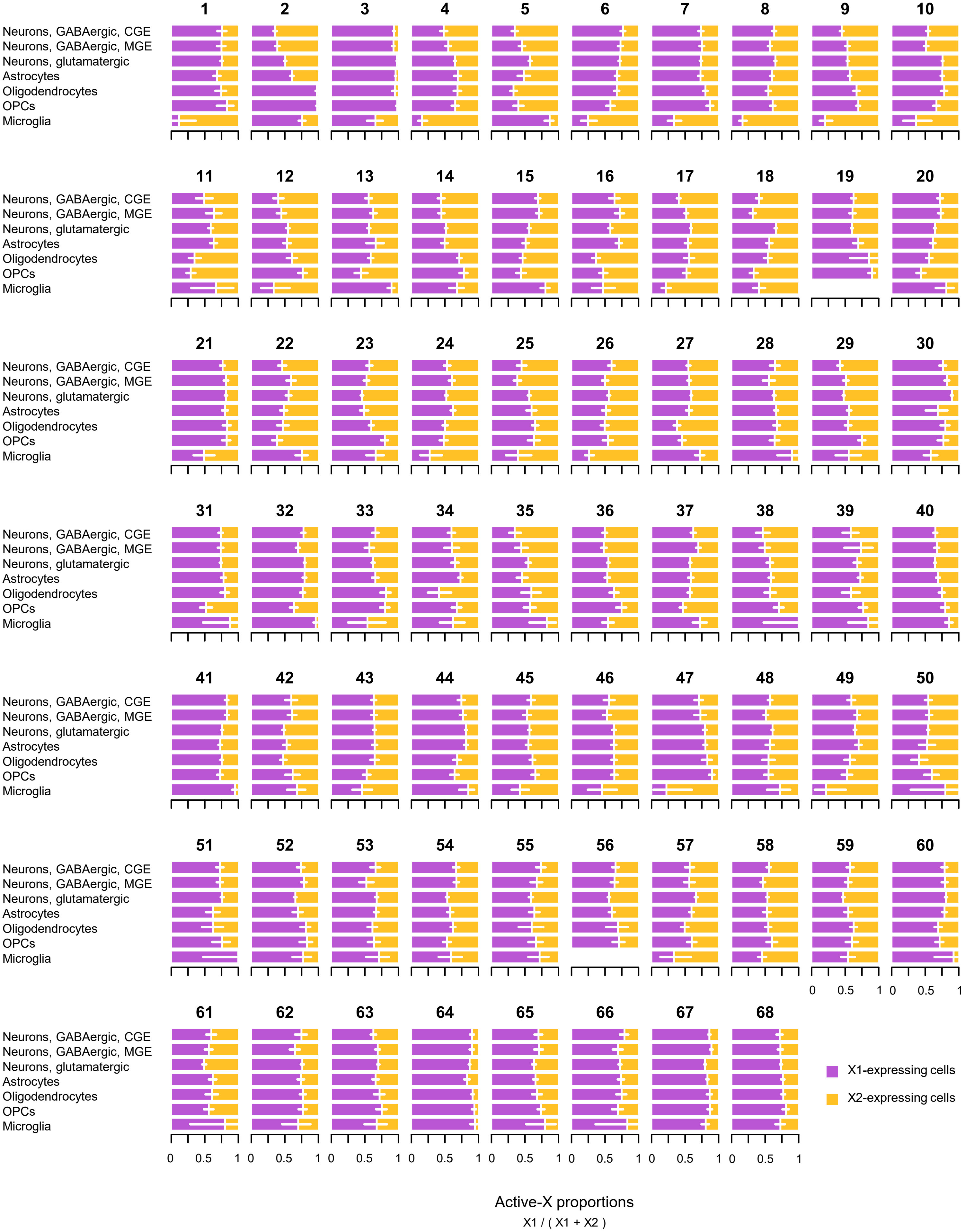

1 2 3 4 5 6 7 8 9 10
Neurons, GABAergic, CGE
Neurons, GABAergic, MGE
Neurons, glutamatergic
Astrocytes
Oligodendrocytes
OPCs
Microglia
11 12 13 14 15 16 17 18 19 20
Neurons, GABAergic, CGE
Neurons, GABAergic, MGE
Neurons, glutamatergic
Astrocytes
Oligodendrocytes
OPCs
Microglia
21 22 23 24 25 26 27 28 29 30
Neurons, GABAergic, CGE
Neurons, GABAergic, MGE
Neurons, glutamatergic
Astrocytes
Oligodendrocytes
OPCs
Microglia
31 32 33 34 35 36 37 38 39 40
Neurons, GABAergic, CGE
Neurons, GABAergic, MGE
Neurons, glutamatergic
Astrocytes
Oligodendrocytes
OPCs
Microglia
41 42 43 44 45 46 47 48 49 50
Neurons, GABAergic, CGE
Neurons, GABAergic, MGE
Neurons, glutamatergic
Astrocytes
Oligodendrocytes
OPCs
Microglia
51 52 53 54 55 56 57 58 59 60
Neurons, GABAergic, CGE
Neurons, GABAergic, MGE
Neurons, glutamatergic
Astrocytes
Oligodendrocytes
OPCs
Microglia
0 0.5 1 0 0.5 1
61 62 63 64 65 66 67 68
Neurons, GABAergic, CGE
Neurons, GABAergic, MGE
Neurons, glutamatergic
Astrocytes
Oligodendrocytes
OPCs
Microglia
0 0.5 1 0 0.5 1 0 0.5 1 0 0.5 1 0 0.5 1 0 0.5 1 0 0.5 1 0 0.5 1
X1-expressing cells
X2-expressing cells
Active-X proportions
X1 / ( X1 + X2 )


Figure S4

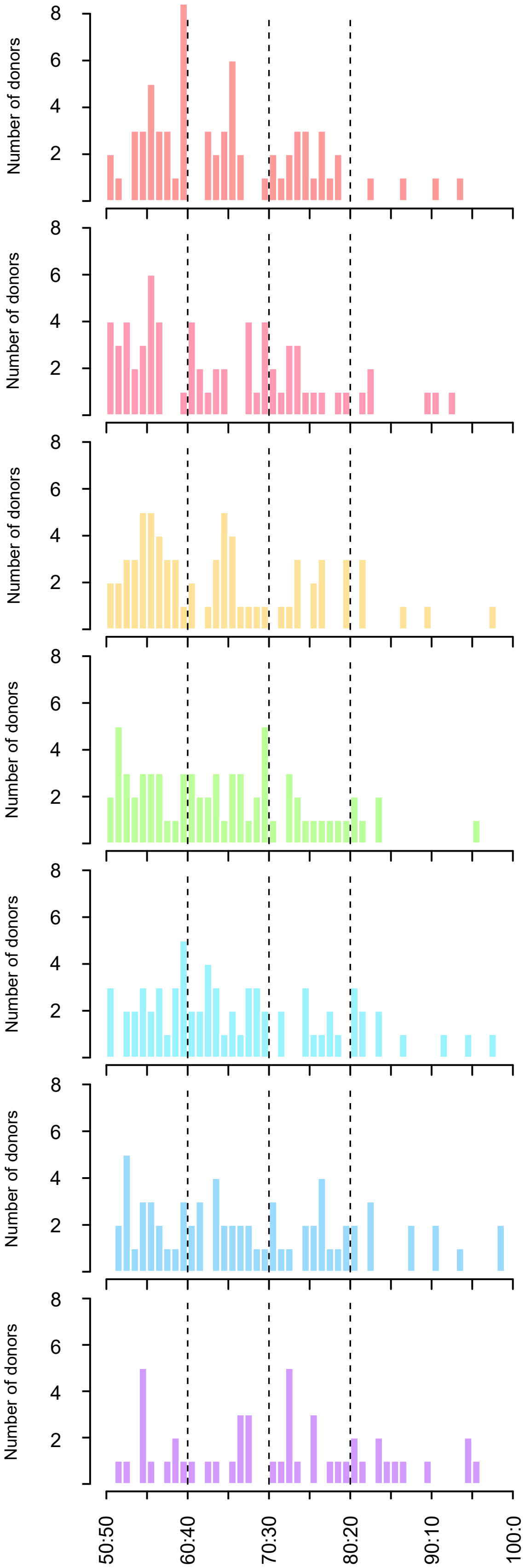


Neurons, GABAergic, CGE

n = 68

| Skew | Number of donors | Population estimate |
|---|---|---|
| < 60:40 | 30 | 34% - 54% |
| ≥ 70:30 | 22 | 24% - 41% |
| ≥ 80:20 | 4 | 1% - 10% |

Neurons, GABAergic, MGE

n = 67

| Skew | Number of donors | Population estimate |
|---|---|---|
| < 60:40 | 27 | 31% - 51% |
| ≥ 70:30 | 20 | 21% - 39% |
| ≥ 80:20 | 6 | 3% - 15% |

Neurons, glutamatergic

n = 68

| Skew | Number of donors | Population estimate |
|---|---|---|
| < 60:40 | 30 | 34% - 54% |
| ≥ 70:30 | 20 | 21% - 38% |
| ≥ 80:20 | 6 | 3% - 15% |

Astrocytes

n = 68

| Skew | Number of donors | Population estimate |
|---|---|---|
| < 60:40 | 25 | 28% - 47% |
| ≥ 70:30 | 19 | 19% - 37% |
| ≥ 80:20 | 6 | 3% - 15% |

Oligodendrocytes

n = 67

| Skew | Number of donors | Population estimate |
|---|---|---|
| < 60:40 | 22 | 24% - 43% |
| ≥ 70:30 | 21 | 21% - 40% |
| ≥ 80:20 | 11 | 9% - 24% |

OPCs

n = 68

| Skew | Number of donors | Population estimate |
|---|---|---|
| < 60:40 | 19 | 19% - 37% |
| ≥ 70:30 | 29 | 32% - 53% |
| ≥ 80:20 | 12 | 10% - 25% |

Microglia

n = 48

| Skew | Number of donors | Population estimate |
|---|---|---|
| < 60:40 | 12 | 15% - 35% |
| ≥ 70:30 | 26 | 42% - 67% |
| ≥ 80:20 | 12 | 15% - 35% |

Figure S5

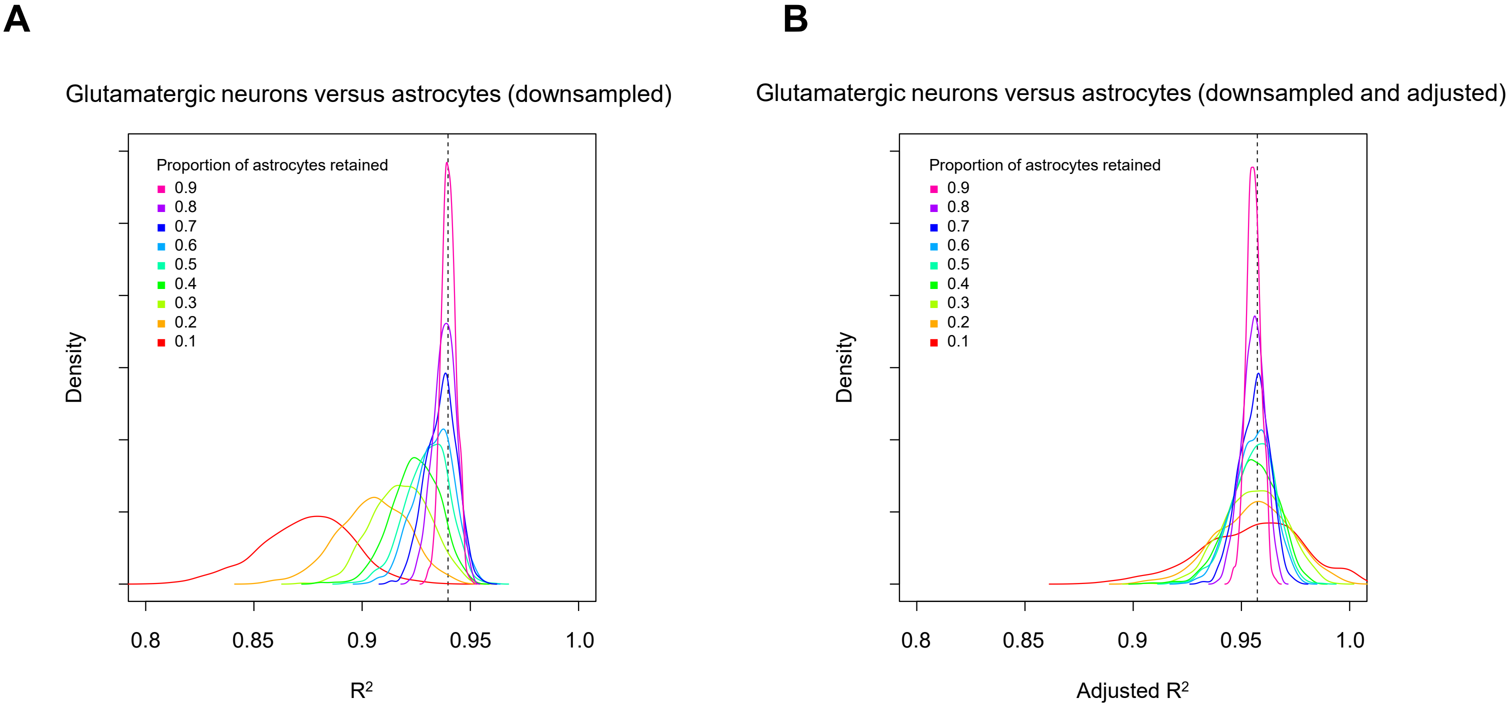

A
Glutamatergic neurons versus astrocytes (downsampled)
Density
Proportion of astrocytes retained
0.9
0.8
0.7
0.6
0.5
0.4
0.3
0.2
0.1
0.8 0.85 0.9 0.95 1.0
$R^2$
B
Glutamatergic neurons versus astrocytes (downsampled and adjusted)
Density
Proportion of astrocytes retained
0.9
0.8
0.7
0.6
0.5
0.4
0.3
0.2
0.1
0.8 0.85 0.9 0.95 1.0
Adjusted $R^2$


Figure S6

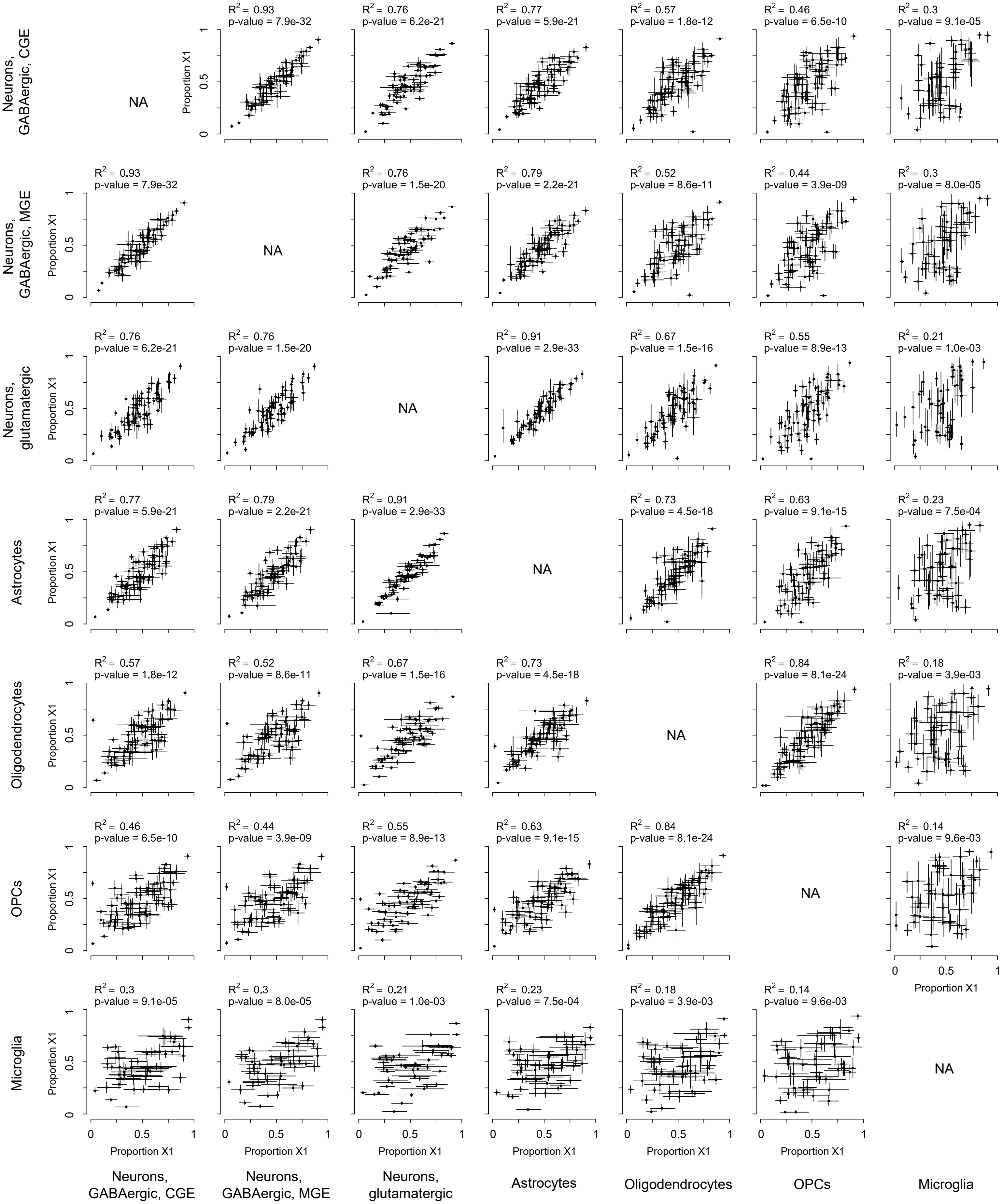

Neurons, GABAergic, CGE
NA
$R^2 = 0.93$ p-value = 7.9e-32
$R^2 = 0.76$ p-value = 6.2e-21
$R^2 = 0.77$ p-value = 5.9e-21
$R^2 = 0.57$ p-value = 1.8e-12
$R^2 = 0.46$ p-value = 6.5e-10
$R^2 = 0.3$ p-value = 9.1e-05
Proportion X1
0 0.5 1
Neurons, GABAergic, MGE
$R^2 = 0.93$ p-value = 7.9e-32
NA
$R^2 = 0.76$ p-value = 1.5e-20
$R^2 = 0.79$ p-value = 2.2e-21
$R^2 = 0.52$ p-value = 8.6e-11
$R^2 = 0.44$ p-value = 3.9e-09
$R^2 = 0.3$ p-value = 8.0e-05
Proportion X1
0 0.5 1
Neurons, glutamatergic
$R^2 = 0.76$ p-value = 6.2e-21
$R^2 = 0.76$ p-value = 1.5e-20
NA
$R^2 = 0.91$ p-value = 2.9e-33
$R^2 = 0.67$ p-value = 1.5e-16
$R^2 = 0.55$ p-value = 8.9e-13
$R^2 = 0.21$ p-value = 1.0e-03
Proportion X1
0 0.5 1
Astrocytes
$R^2 = 0.77$ p-value = 5.9e-21
$R^2 = 0.79$ p-value = 2.2e-21
$R^2 = 0.91$ p-value = 2.9e-33
NA
$R^2 = 0.73$ p-value = 4.5e-18
$R^2 = 0.63$ p-value = 9.1e-15
$R^2 = 0.23$ p-value = 7.5e-04
Proportion X1
0 0.5 1
Oligodendrocytes
$R^2 = 0.57$ p-value = 1.8e-12
$R^2 = 0.52$ p-value = 8.6e-11
$R^2 = 0.67$ p-value = 1.5e-16
$R^2 = 0.73$ p-value = 4.5e-18
NA
$R^2 = 0.84$ p-value = 8.1e-24
$R^2 = 0.18$ p-value = 3.9e-03
Proportion X1
0 0.5 1
OPCs
$R^2 = 0.46$ p-value = 6.5e-10
$R^2 = 0.44$ p-value = 3.9e-09
$R^2 = 0.55$ p-value = 8.9e-13
$R^2 = 0.63$ p-value = 9.1e-15
$R^2 = 0.84$ p-value = 8.1e-24
NA
$R^2 = 0.14$ p-value = 9.6e-03
Proportion X1
0 0.5 1
0 0.5 1
Proportion X1
Microglia
$R^2 = 0.3$ p-value = 9.1e-05
$R^2 = 0.3$ p-value = 8.0e-05
$R^2 = 0.21$ p-value = 1.0e-03
$R^2 = 0.23$ p-value = 7.5e-04
$R^2 = 0.18$ p-value = 3.9e-03
$R^2 = 0.14$ p-value = 9.6e-03
NA
Proportion X1
0 0.5 1
0 0.5 1
0 0.5 1
0 0.5 1
0 0.5 1
0 0.5 1
0 0.5 1
Proportion X1
Proportion X1
Proportion X1
Proportion X1
Proportion X1
Proportion X1
Neurons, GABAergic, CGE
Neurons, GABAergic, MGE
Neurons, glutamatergic
Astrocytes
Oligodendrocytes
OPCs
Microglia


Figure S7

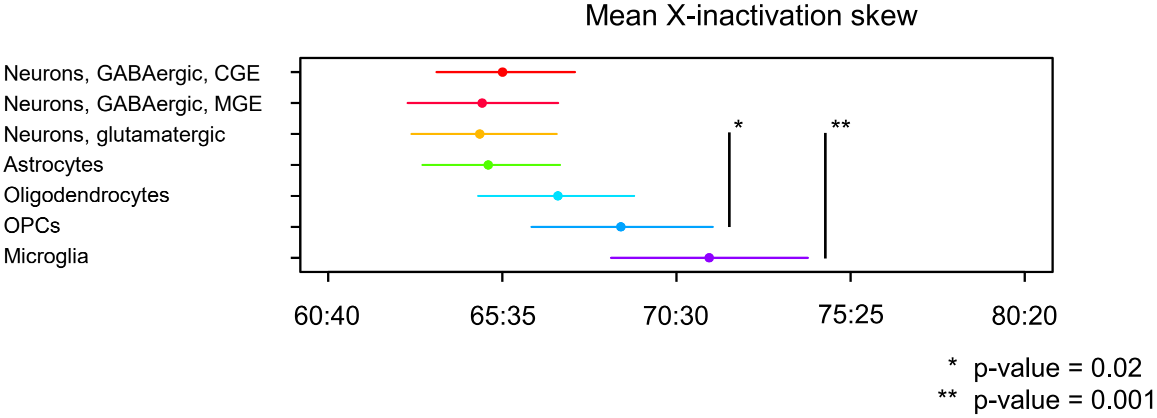

Mean X-inactivation skew
Neurons, GABAergic, CGE
Neurons, GABAergic, MGE
Neurons, glutamatergic
Astrocytes
Oligodendrocytes
OPCs
Microglia
*
**
60:40
65:35
70:30
75:25
80:20
* p-value = 0.02
** p-value = 0.001


Figure S8

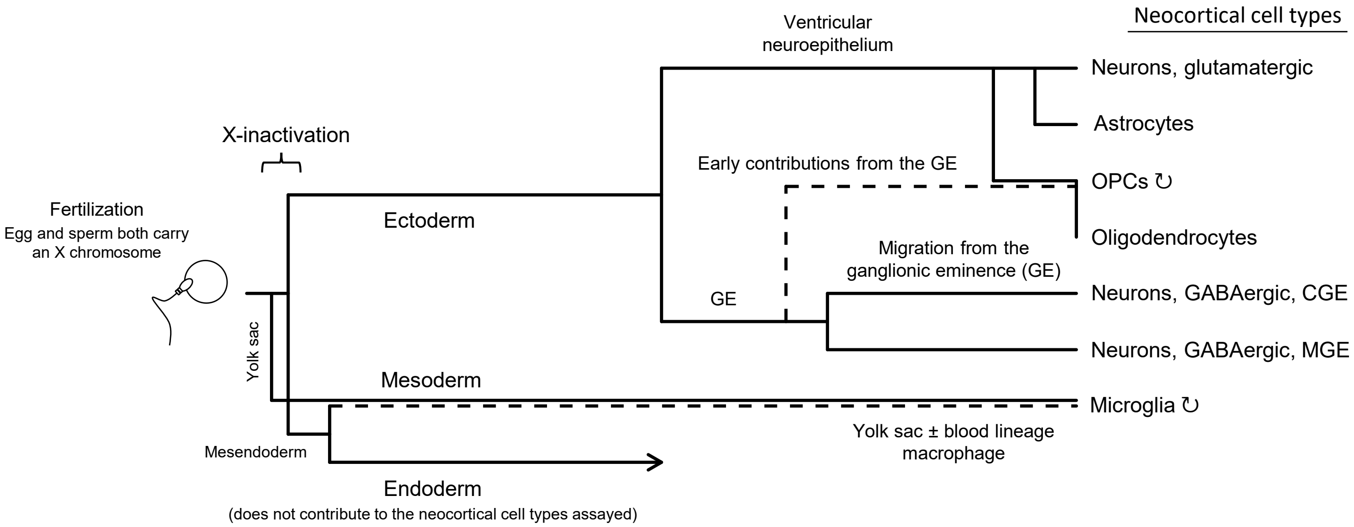

Neocortical cell types
X-inactivation
Fertilization
Egg and sperm both carry an X chromosome
Yolk sac
Ectoderm
Mesoderm
Mesendoderm
Endoderm
(does not contribute to the neocortical cell types assayed)
Ventricular neuroepithelium
Early contributions from the GE
GE
Migration from the ganglionic eminence (GE)
Yolk sac ± blood lineage macrophage
Neurons, glutamatergic
Astrocytes
OPCs ↻
Oligodendrocytes
Neurons, GABAergic, CGE
Neurons, GABAergic, MGE
Microglia ↻


Figure S9

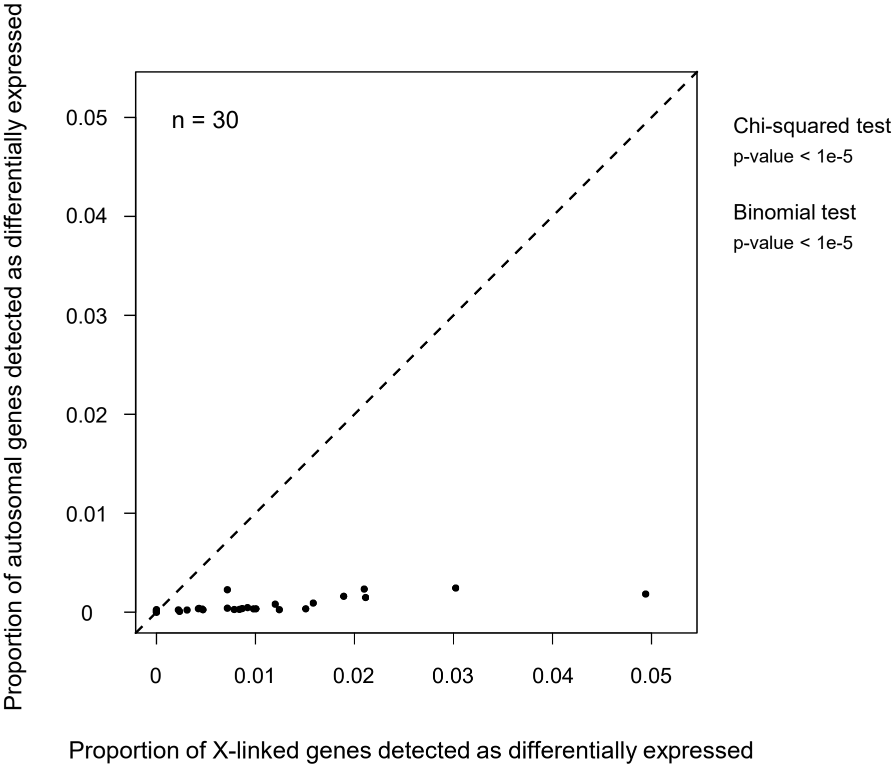

Proportion of autosomal genes detected as differentially expressed
0.05
0.04
0.03
0.02
0.01
0
n = 30
Chi-squared test
p-value < 1e-5
Binomial test
p-value < 1e-5
0
0.01
0.02
0.03
0.04
0.05
Proportion of X-linked genes detected as differentially expressed


Figure S10

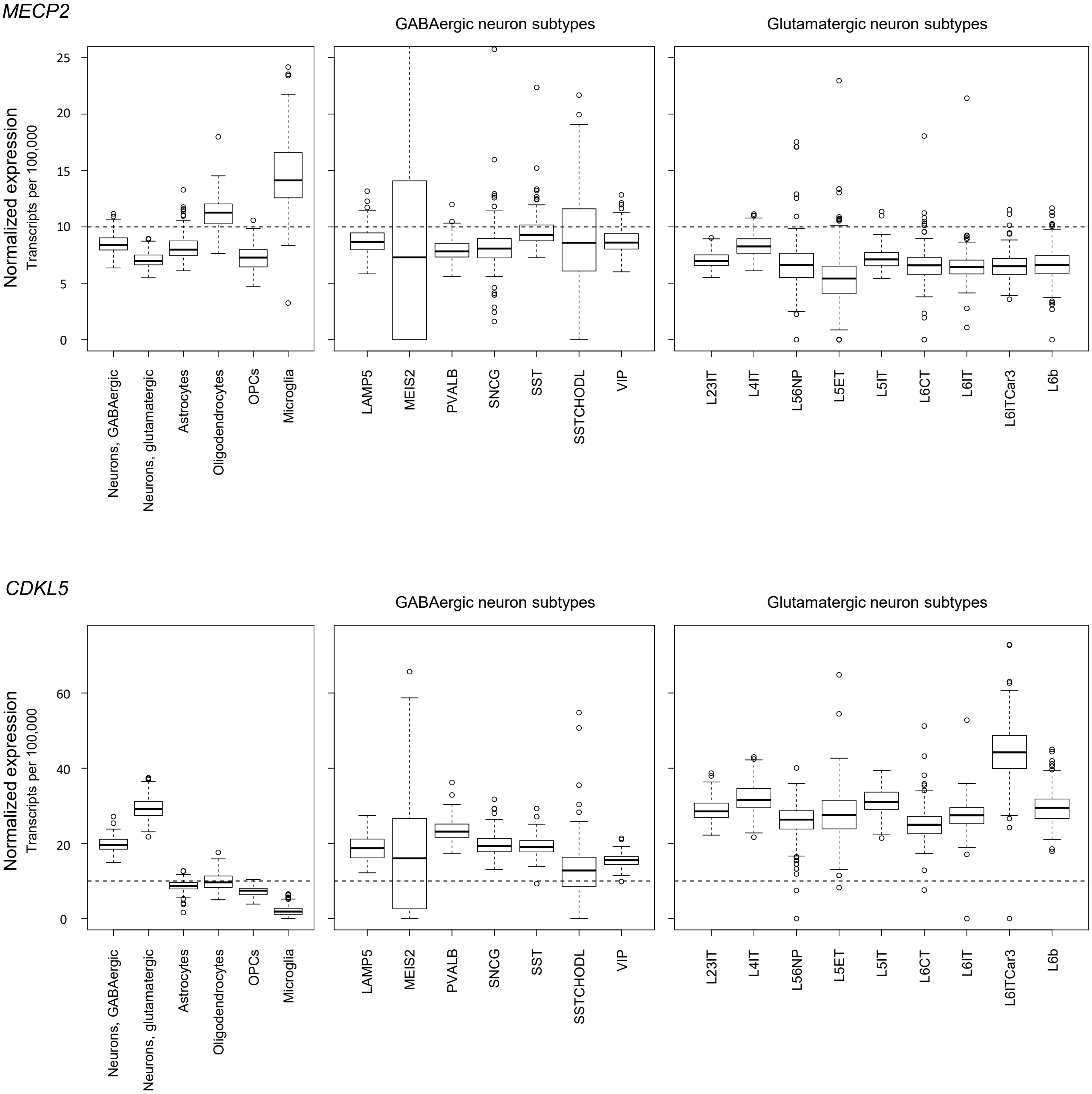

MECP2
GABAergic neuron subtypes
Glutamatergic neuron subtypes
Normalized expression
Transcripts per 100,000
25
20
15
10
5
0
Neurons, GABAergic
Neurons, glutamatergic
Astrocytes
Oligodendrocytes
OPCs
Microglia
LAMP5
MEIS2
PVALB
SNCG
SST
SSTCHODL
VIP
L23IT
L4IT
L56NP
L5ET
L5IT
L6CT
L6IT
L6ITCar3
L6b
CDKL5
GABAergic neuron subtypes
Glutamatergic neuron subtypes
Normalized expression
Transcripts per 100,000
60
40
20
0
Neurons, GABAergic
Neurons, glutamatergic
Astrocytes
Oligodendrocytes
OPCs
Microglia
LAMP5
MEIS2
PVALB
SNCG
SST
SSTCHODL
VIP
L23IT
L4IT
L56NP
L5ET
L5IT
L6CT
L6IT
L6ITCar3
L6b


Figure S11

Donor with Rett syndrome (*MECP2*)

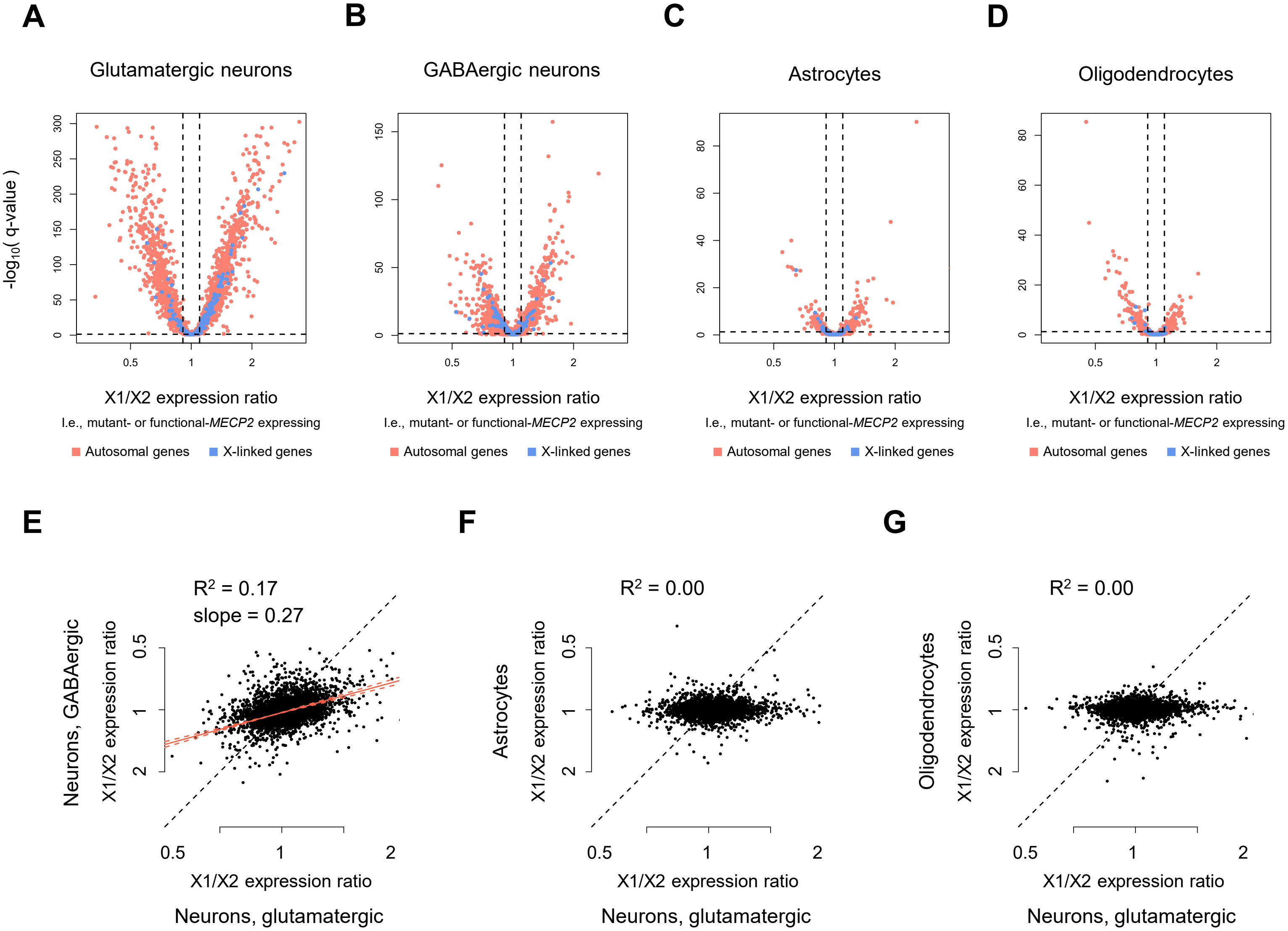


Figure S12

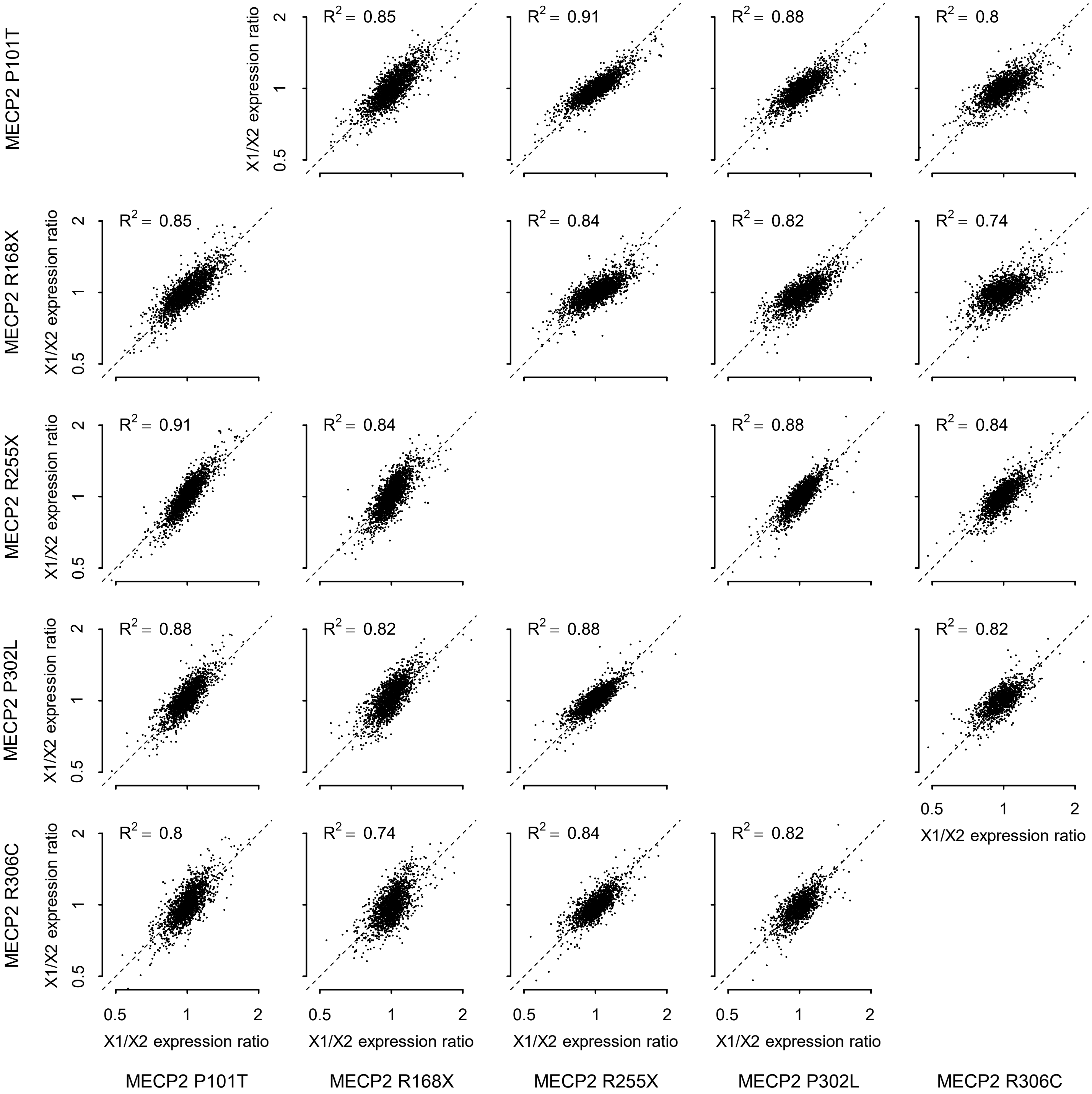

MECP2 P101T
X1/X2 expression ratio
2
1
0.5
$R^2 = 0.85$
$R^2 = 0.91$
$R^2 = 0.88$
$R^2 = 0.8$
MECP2 R168X
X1/X2 expression ratio
2
1
0.5
$R^2 = 0.85$
$R^2 = 0.84$
$R^2 = 0.82$
$R^2 = 0.74$
MECP2 R255X
X1/X2 expression ratio
2
1
0.5
$R^2 = 0.91$
$R^2 = 0.84$
$R^2 = 0.88$
$R^2 = 0.84$
MECP2 P302L
X1/X2 expression ratio
2
1
0.5
$R^2 = 0.88$
$R^2 = 0.82$
$R^2 = 0.88$
$R^2 = 0.82$
0.5 1 2
X1/X2 expression ratio
MECP2 R306C
X1/X2 expression ratio
2
1
0.5
$R^2 = 0.8$
$R^2 = 0.74$
$R^2 = 0.84$
$R^2 = 0.82$
0.5 1 2
X1/X2 expression ratio
0.5 1 2
X1/X2 expression ratio
0.5 1 2
X1/X2 expression ratio
0.5 1 2
X1/X2 expression ratio
MECP2 P101T
MECP2 R168X
MECP2 R255X
MECP2 P302L
MECP2 R306C


Figure S13

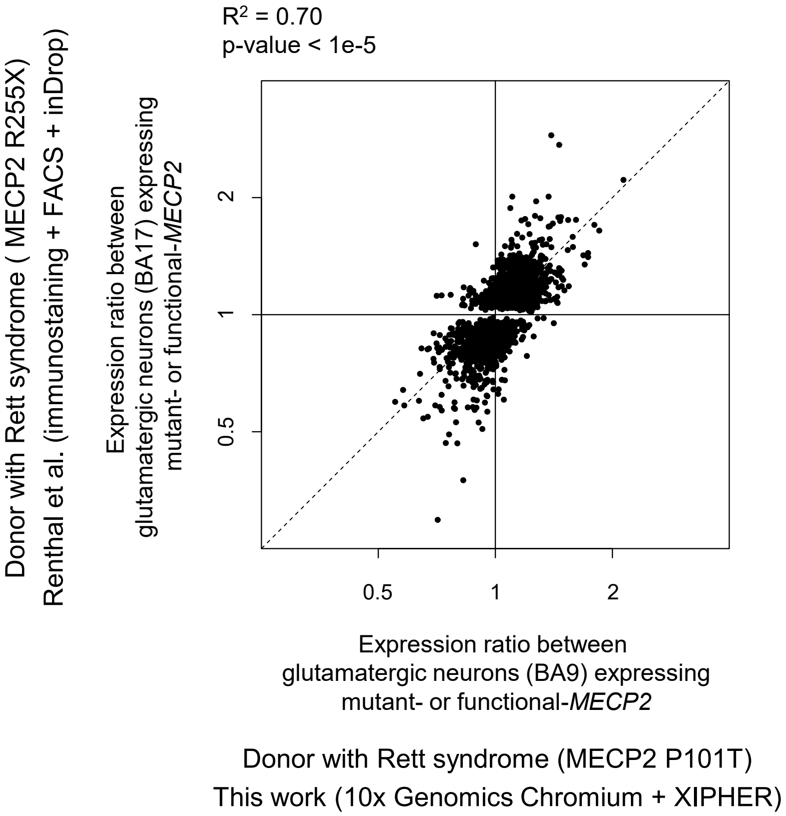

$R^2 = 0.70$
p-value < 1e-5
Donor with Rett syndrome ( MECP2 R255X)
Renthal et al. (immunostaining + FACS + inDrop)
Expression ratio between
glutamatergic neurons (BA17) expressing
mutant- or functional-*MECP2*
2
1
0.5
0.5
1
2
Expression ratio between
glutamatergic neurons (BA9) expressing
mutant- or functional-*MECP2*
Donor with Rett syndrome (MECP2 P101T)
This work (10x Genomics Chromium + XIPHER)


Figure S14

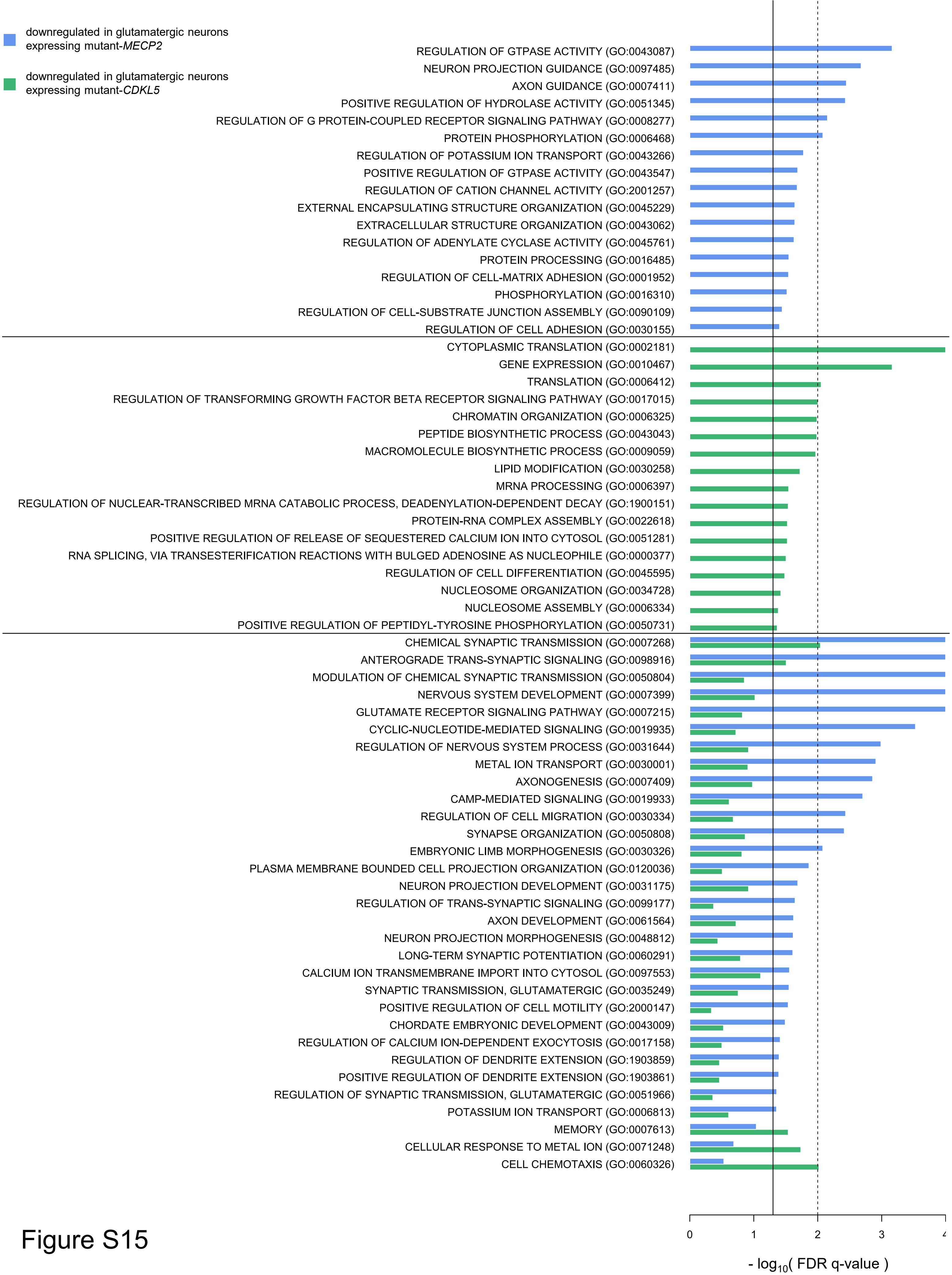

downregulated in glutamatergic neurons expressing mutant-*MECP2*
downregulated in glutamatergic neurons expressing mutant-*CDKL5*
REGULATION OF GTPASE ACTIVITY (GO:0043087)
NEURON PROJECTION GUIDANCE (GO:0097485)
AXON GUIDANCE (GO:0007411)
POSITIVE REGULATION OF HYDROLASE ACTIVITY (GO:0051345)
REGULATION OF G PROTEIN-COUPLED RECEPTOR SIGNALING PATHWAY (GO:0008277)
PROTEIN PHOSPHORYLATION (GO:0006468)
REGULATION OF POTASSIUM ION TRANSPORT (GO:0043266)
POSITIVE REGULATION OF GTPASE ACTIVITY (GO:0043547)
REGULATION OF CATION CHANNEL ACTIVITY (GO:2001257)
EXTERNAL ENCAPSULATING STRUCTURE ORGANIZATION (GO:0045229)
EXTRACELLULAR STRUCTURE ORGANIZATION (GO:0043062)
REGULATION OF ADENYLATE CYCLASE ACTIVITY (GO:0045761)
PROTEIN PROCESSING (GO:0016485)
REGULATION OF CELL-MATRIX ADHESION (GO:0001952)
PHOSPHORYLATION (GO:0016310)
REGULATION OF CELL-SUBSTRATE JUNCTION ASSEMBLY (GO:0090109)
REGULATION OF CELL ADHESION (GO:0030155)
CYTOPLASMIC TRANSLATION (GO:0002181)
GENE EXPRESSION (GO:0010467)
TRANSLATION (GO:0006412)
REGULATION OF TRANSFORMING GROWTH FACTOR BETA RECEPTOR SIGNALING PATHWAY (GO:0017015)
CHROMATIN ORGANIZATION (GO:0006325)
PEPTIDE BIOSYNTHETIC PROCESS (GO:0043043)
MACROMOLECULE BIOSYNTHETIC PROCESS (GO:0009059)
LIPID MODIFICATION (GO:0030258)
MRNA PROCESSING (GO:0006397)
REGULATION OF NUCLEAR-TRANSCRIBED MRNA CATABOLIC PROCESS, DEADENYLATION-DEPENDENT DECAY (GO:1900151)
PROTEIN-RNA COMPLEX ASSEMBLY (GO:0022618)
POSITIVE REGULATION OF RELEASE OF SEQUESTERED CALCIUM ION INTO CYTOSOL (GO:0051281)
RNA SPLICING, VIA TRANSESTERIFICATION REACTIONS WITH BULGED ADENOSINE AS NUCLEOPHILE (GO:0000377)
REGULATION OF CELL DIFFERENTIATION (GO:0045595)
NUCLEOSOME ORGANIZATION (GO:0034728)
NUCLEOSOME ASSEMBLY (GO:0006334)
POSITIVE REGULATION OF PEPTIDYL-TYROSINE PHOSPHORYLATION (GO:0050731)
CHEMICAL SYNAPTIC TRANSMISSION (GO:0007268)
ANTEROGRADE TRANS-SYNAPTIC SIGNALING (GO:0098916)
MODULATION OF CHEMICAL SYNAPTIC TRANSMISSION (GO:0050804)
NERVOUS SYSTEM DEVELOPMENT (GO:0007399)
GLUTAMATE RECEPTOR SIGNALING PATHWAY (GO:0007215)
CYCLIC-NUCLEOTIDE-MEDIATED SIGNALING (GO:0019935)
REGULATION OF NERVOUS SYSTEM PROCESS (GO:0031644)
METAL ION TRANSPORT (GO:0030001)
AXONOGENESIS (GO:0007409)
CAMP-MEDIATED SIGNALING (GO:0019933)
REGULATION OF CELL MIGRATION (GO:0030334)
SYNAPSE ORGANIZATION (GO:0050808)
EMBRYONIC LIMB MORPHOGENESIS (GO:0030326)
PLASMA MEMBRANE BOUNDED CELL PROJECTION ORGANIZATION (GO:0120036)
NEURON PROJECTION DEVELOPMENT (GO:0031175)
REGULATION OF TRANS-SYNAPTIC SIGNALING (GO:0099177)
AXON DEVELOPMENT (GO:0061564)
NEURON PROJECTION MORPHOGENESIS (GO:0048812)
LONG-TERM SYNAPTIC POTENTIATION (GO:0060291)
CALCIUM ION TRANSMEMBRANE IMPORT INTO CYTOSOL (GO:0097553)
SYNAPTIC TRANSMISSION, GLUTAMATERGIC (GO:0035249)
POSITIVE REGULATION OF CELL MOTILITY (GO:2000147)
CHORDATE EMBRYONIC DEVELOPMENT (GO:0043009)
REGULATION OF CALCIUM ION-DEPENDENT EXOCYTOSIS (GO:0017158)
REGULATION OF DENDRITE EXTENSION (GO:1903859)
POSITIVE REGULATION OF DENDRITE EXTENSION (GO:1903861)
REGULATION OF SYNAPTIC TRANSMISSION, GLUTAMATERGIC (GO:0051966)
POTASSIUM ION TRANSPORT (GO:0006813)
MEMORY (GO:0007613)
CELLULAR RESPONSE TO METAL ION (GO:0071248)
CELL CHEMOTAXIS (GO:0060326)
0
1
2
3
4
$-\log_{10}$( FDR q-value )


Figure S15

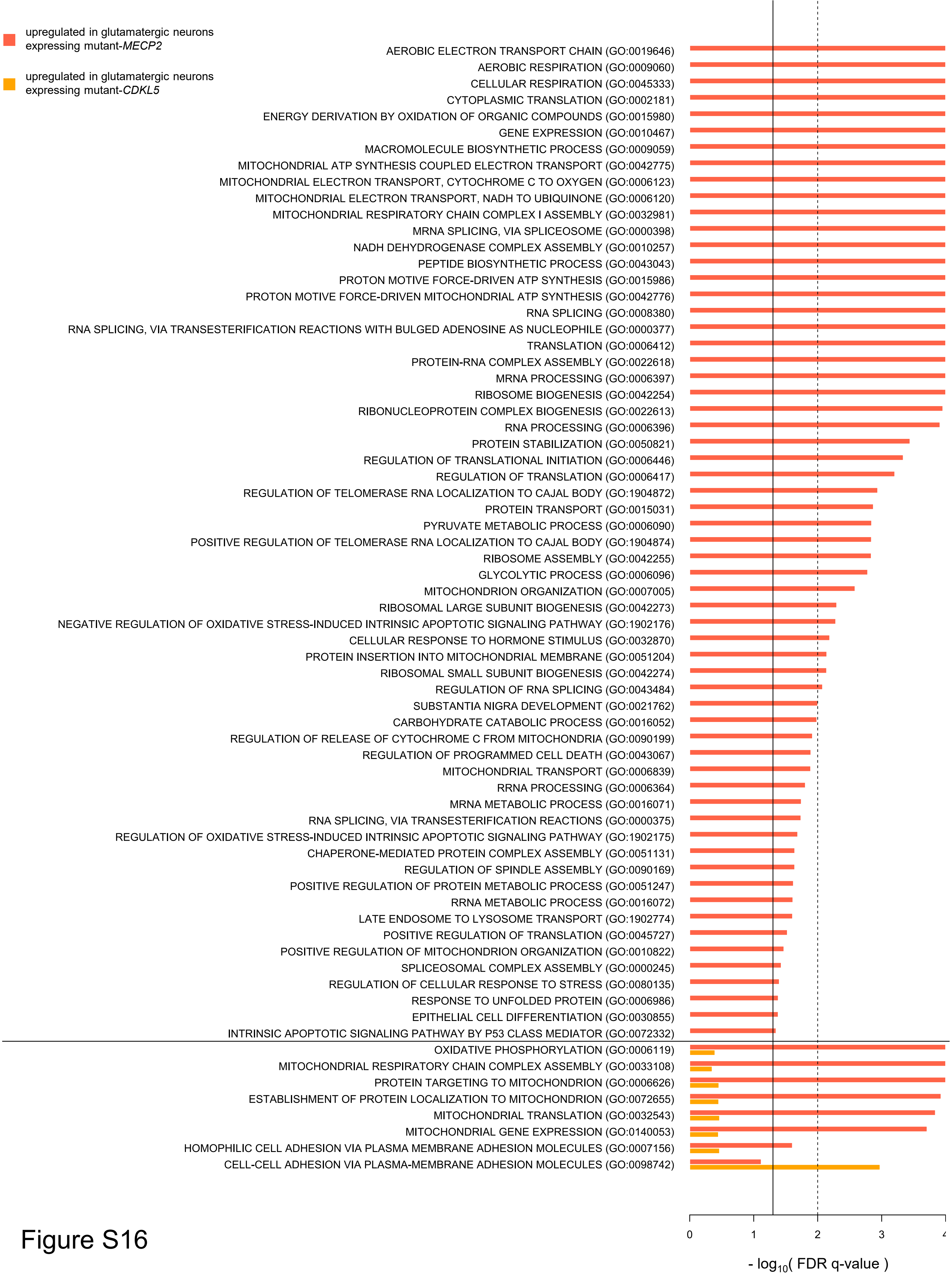

upregulated in glutamatergic neurons expressing mutant-*MECP2*
upregulated in glutamatergic neurons expressing mutant-*CDKL5*
AEROBIC ELECTRON TRANSPORT CHAIN (GO:0019646)
AEROBIC RESPIRATION (GO:0009060)
CELLULAR RESPIRATION (GO:0045333)
CYTOPLASMIC TRANSLATION (GO:0002181)
ENERGY DERIVATION BY OXIDATION OF ORGANIC COMPOUNDS (GO:0015980)
GENE EXPRESSION (GO:0010467)
MACROMOLECULE BIOSYNTHETIC PROCESS (GO:0009059)
MITOCHONDRIAL ATP SYNTHESIS COUPLED ELECTRON TRANSPORT (GO:0042775)
MITOCHONDRIAL ELECTRON TRANSPORT, CYTOCHROME C TO OXYGEN (GO:0006123)
MITOCHONDRIAL ELECTRON TRANSPORT, NADH TO UBIQUINONE (GO:0006120)
MITOCHONDRIAL RESPIRATORY CHAIN COMPLEX I ASSEMBLY (GO:0032981)
MRNA SPLICING, VIA SPLICEOSOME (GO:0000398)
NADH DEHYDROGENASE COMPLEX ASSEMBLY (GO:0010257)
PEPTIDE BIOSYNTHETIC PROCESS (GO:0043043)
PROTON MOTIVE FORCE-DRIVEN ATP SYNTHESIS (GO:0015986)
PROTON MOTIVE FORCE-DRIVEN MITOCHONDRIAL ATP SYNTHESIS (GO:0042776)
RNA SPLICING (GO:0008380)
RNA SPLICING, VIA TRANSESTERIFICATION REACTIONS WITH BULGED ADENOSINE AS NUCLEOPHILE (GO:0000377)
TRANSLATION (GO:0006412)
PROTEIN-RNA COMPLEX ASSEMBLY (GO:0022618)
MRNA PROCESSING (GO:0006397)
RIBOSOME BIOGENESIS (GO:0042254)
RIBONUCLEOPROTEIN COMPLEX BIOGENESIS (GO:0022613)
RNA PROCESSING (GO:0006396)
PROTEIN STABILIZATION (GO:0050821)
REGULATION OF TRANSLATIONAL INITIATION (GO:0006446)
REGULATION OF TRANSLATION (GO:0006417)
REGULATION OF TELOMERASE RNA LOCALIZATION TO CAJAL BODY (GO:1904872)
PROTEIN TRANSPORT (GO:0015031)
PYRUVATE METABOLIC PROCESS (GO:0006090)
POSITIVE REGULATION OF TELOMERASE RNA LOCALIZATION TO CAJAL BODY (GO:1904874)
RIBOSOME ASSEMBLY (GO:0042255)
GLYCOLYTIC PROCESS (GO:0006096)
MITOCHONDRION ORGANIZATION (GO:0007005)
RIBOSOMAL LARGE SUBUNIT BIOGENESIS (GO:0042273)
NEGATIVE REGULATION OF OXIDATIVE STRESS-INDUCED INTRINSIC APOPTOTIC SIGNALING PATHWAY (GO:1902176)
CELLULAR RESPONSE TO HORMONE STIMULUS (GO:0032870)
PROTEIN INSERTION INTO MITOCHONDRIAL MEMBRANE (GO:0051204)
RIBOSOMAL SMALL SUBUNIT BIOGENESIS (GO:0042274)
REGULATION OF RNA SPLICING (GO:0043484)
SUBSTANTIA NIGRA DEVELOPMENT (GO:0021762)
CARBOHYDRATE CATABOLIC PROCESS (GO:0016052)
REGULATION OF RELEASE OF CYTOCHROME C FROM MITOCHONDRIA (GO:0090199)
REGULATION OF PROGRAMMED CELL DEATH (GO:0043067)
MITOCHONDRIAL TRANSPORT (GO:0006839)
RRNA PROCESSING (GO:0006364)
MRNA METABOLIC PROCESS (GO:0016071)
RNA SPLICING, VIA TRANSESTERIFICATION REACTIONS (GO:0000375)
REGULATION OF OXIDATIVE STRESS-INDUCED INTRINSIC APOPTOTIC SIGNALING PATHWAY (GO:1902175)
CHAPERONE-MEDIATED PROTEIN COMPLEX ASSEMBLY (GO:0051131)
REGULATION OF SPINDLE ASSEMBLY (GO:0090169)
POSITIVE REGULATION OF PROTEIN METABOLIC PROCESS (GO:0051247)
RRNA METABOLIC PROCESS (GO:0016072)
LATE ENDOSOME TO LYSOSOME TRANSPORT (GO:1902774)
POSITIVE REGULATION OF TRANSLATION (GO:0045727)
POSITIVE REGULATION OF MITOCHONDRION ORGANIZATION (GO:0010822)
SPLICEOSOMAL COMPLEX ASSEMBLY (GO:0000245)
REGULATION OF CELLULAR RESPONSE TO STRESS (GO:0080135)
RESPONSE TO UNFOLDED PROTEIN (GO:0006986)
EPITHELIAL CELL DIFFERENTIATION (GO:0030855)
INTRINSIC APOPTOTIC SIGNALING PATHWAY BY P53 CLASS MEDIATOR (GO:0072332)
OXIDATIVE PHOSPHORYLATION (GO:0006119)
MITOCHONDRIAL RESPIRATORY CHAIN COMPLEX ASSEMBLY (GO:0033108)
PROTEIN TARGETING TO MITOCHONDRION (GO:0006626)
ESTABLISHMENT OF PROTEIN LOCALIZATION TO MITOCHONDRION (GO:0072655)
MITOCHONDRIAL TRANSLATION (GO:0032543)
MITOCHONDRIAL GENE EXPRESSION (GO:0140053)
HOMOPHILIC CELL ADHESION VIA PLASMA MEMBRANE ADHESION MOLECULES (GO:0007156)
CELL-CELL ADHESION VIA PLASMA-MEMBRANE ADHESION MOLECULES (GO:0098742)
0
1
2
3
4
$-\log_{10}$( FDR q-value )


Figure S16

Donor with CDD (*CDKL5*)

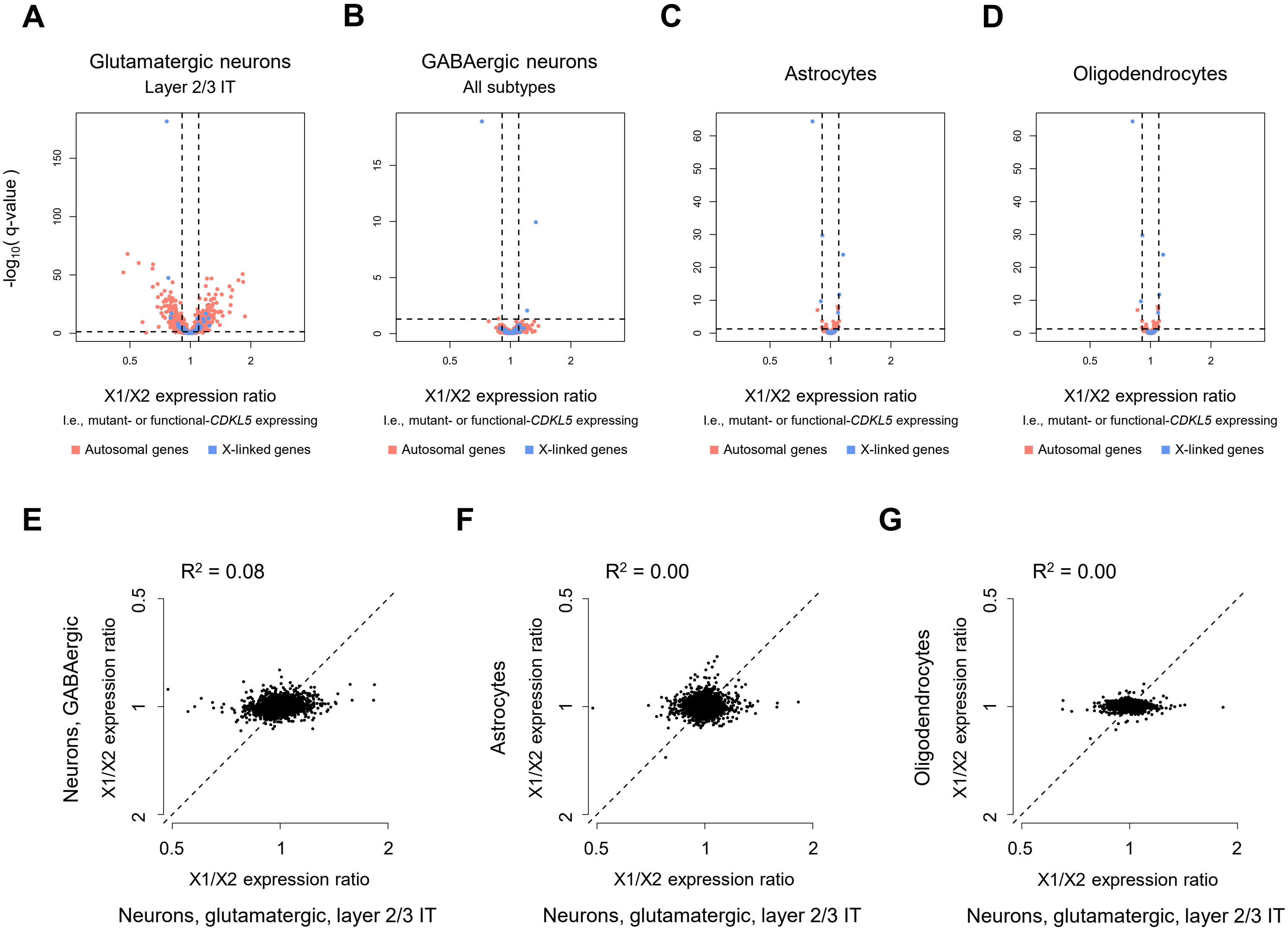



Figure S17

Donor with CDD (*CDKL5*)

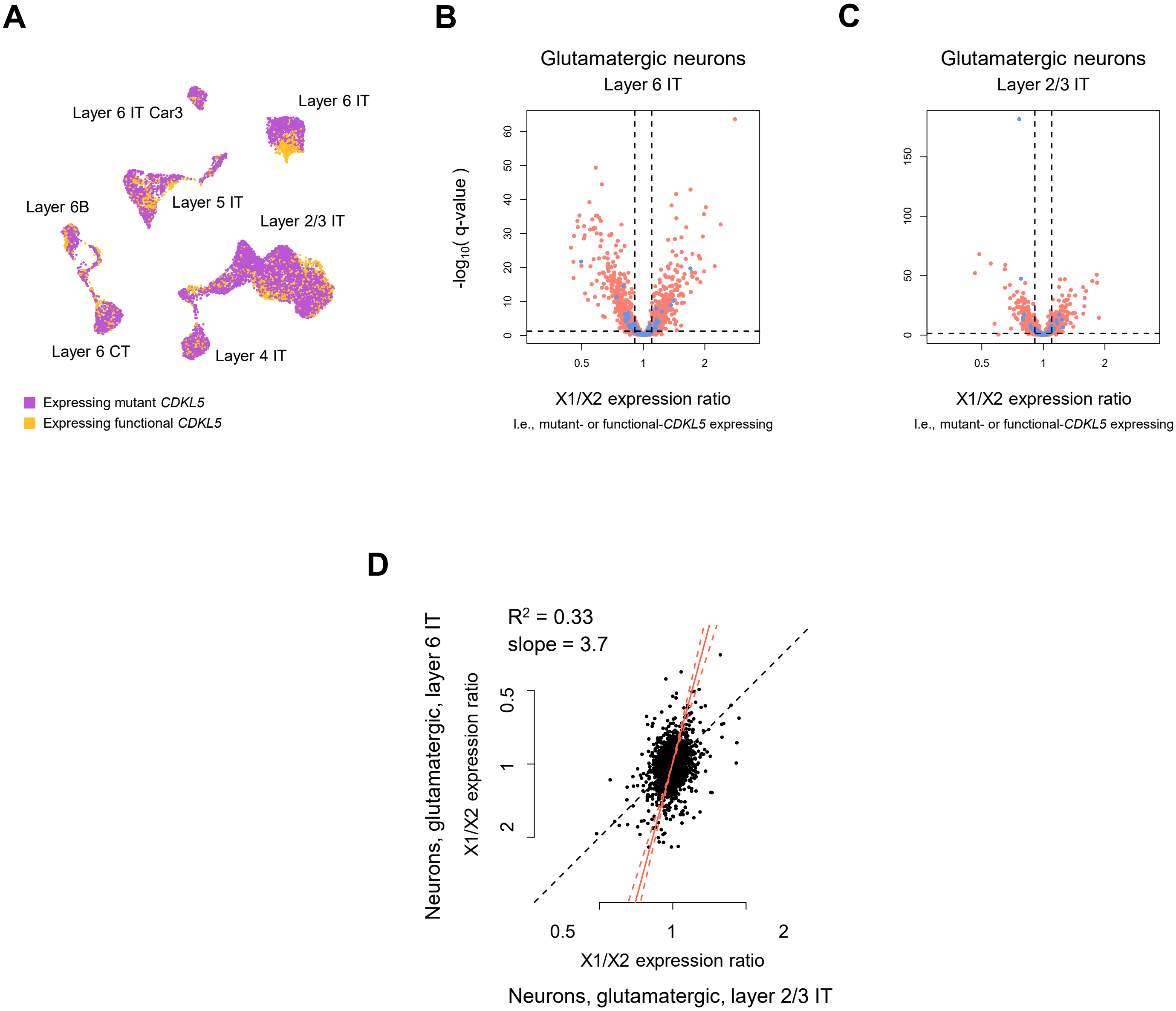


Figure S18

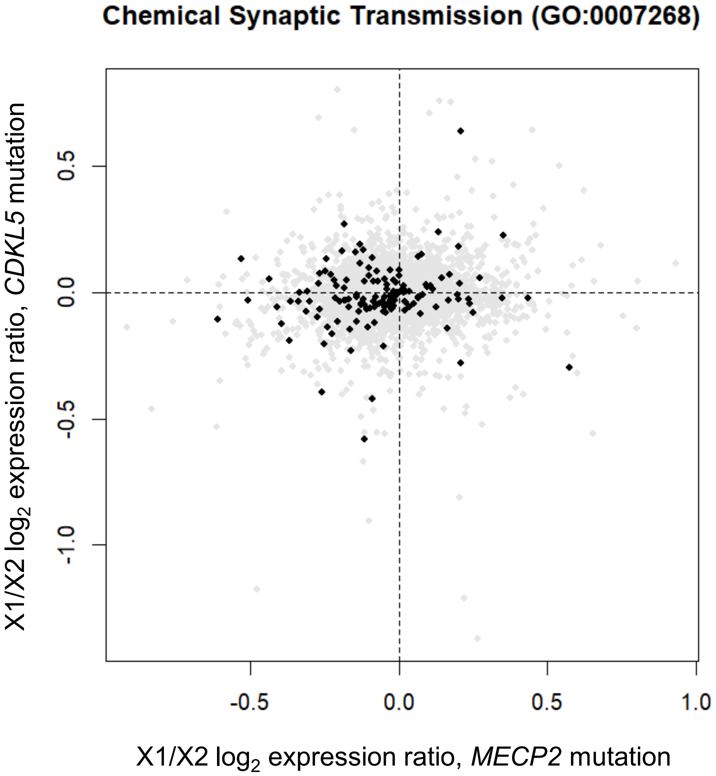

Chemical Synaptic Transmission (GO:0007268)
X1/X2 $log_2$ expression ratio, *CDKL5* mutation
0.5
0.0
-0.5
-1.0
-0.5
0.0
0.5
1.0
X1/X2 $log_2$ expression ratio, *MECP2* mutation


Figure S19

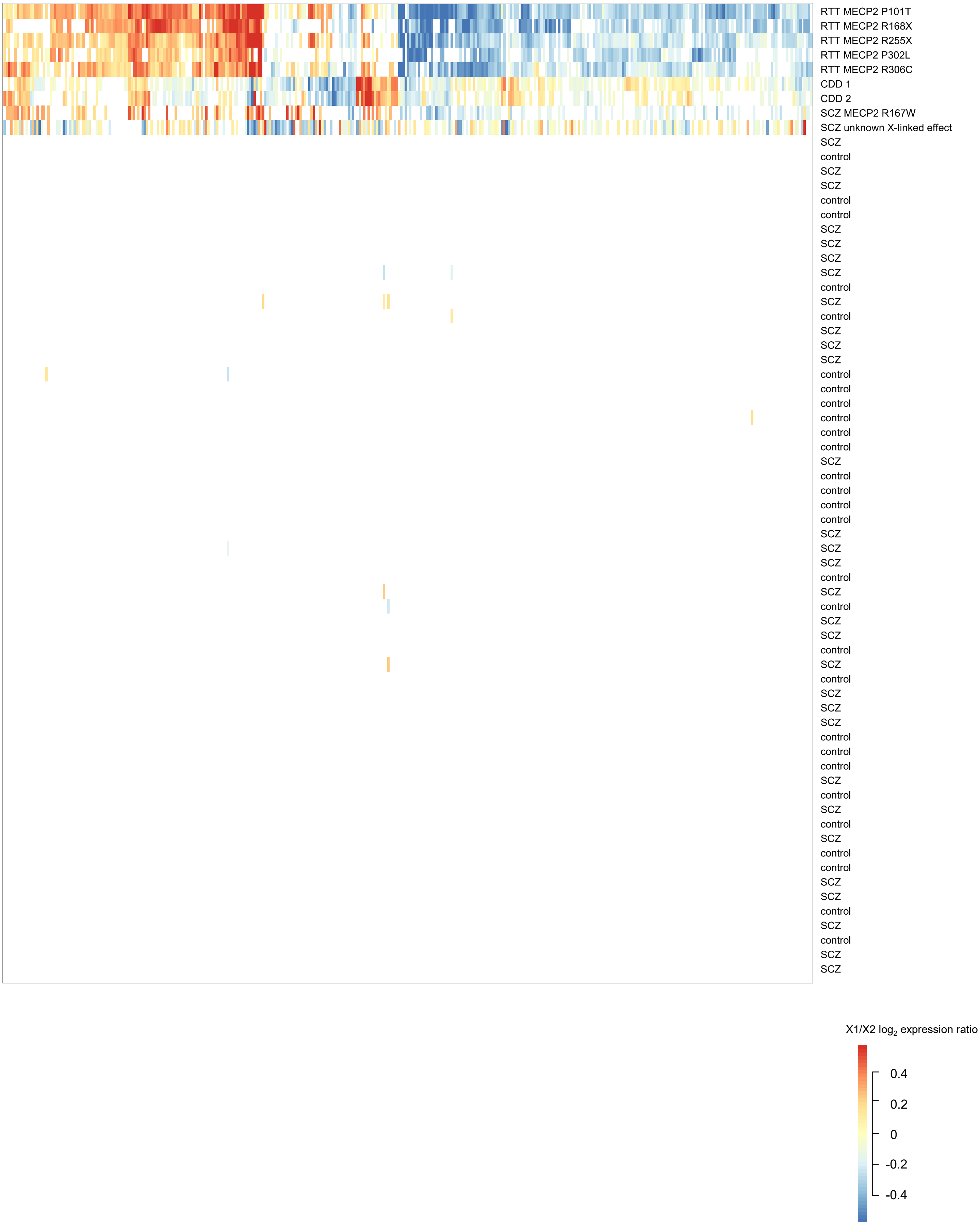

RTT MECP2 P101T
RTT MECP2 R168X
RTT MECP2 R255X
RTT MECP2 P302L
RTT MECP2 R306C
CDD 1
CDD 2
SCZ MECP2 R167W
SCZ unknown X-linked effect
SCZ
control
SCZ
SCZ
control
control
SCZ
SCZ
SCZ
SCZ
control
SCZ
control
SCZ
SCZ
SCZ
control
control
control
control
control
control
SCZ
control
control
control
control
SCZ
SCZ
SCZ
control
SCZ
control
SCZ
SCZ
control
SCZ
control
SCZ
SCZ
SCZ
control
control
control
SCZ
control
SCZ
control
SCZ
control
control
SCZ
SCZ
control
SCZ
control
SCZ
SCZ
X1/X2 $log_2$ expression ratio
0.4
0.2
0
-0.2
-0.4


Figure S20
